# Structure-informed profiling of strand breaks in rRNA reveals the ribosome’s vulnerabilities to iron-mediated oxidative damage

**DOI:** 10.64898/2026.12.12.773526

**Authors:** Kaitlyn V. Insana, Alexey Kovalenko, Surabhi Panda, Natalia Shcherbik, Dimitri G. Pestov

## Abstract

Folding large RNAs into functional three-dimensional structures requires Mg²⁺ and other cations, with some coordination sites capable of accommodating a range of metals. In ribosomal RNA (rRNA), binding of redox-active Fe²⁺ can cause oxidative, site-selective strand cleavage, but where this damage occurs across the ribosome and what governs its distribution have remained unclear. Here, we combine nucleotide-resolution 3’-end profiling with structure-aware computational analysis to map iron-mediated oxidative strand breaks across the rRNAs of *Saccharomyces cerevisiae* ribosomes. *In vitro*, ascorbate-driven redox cycling of iron bound to purified ribosomes produces nonrandom breaks, predominantly with phosphate-containing 3’ termini. Structure-aware neighborhood analysis and spatial clustering reveal that Fe-responsive positions converge in distinct regions of both subunits, with damage clusters spanning rRNA elements widely separated in the primary sequence. A separate analysis demonstrates high spatial connectivity among Fe-responsive positions, which tend to occupy unpaired but conformationally constrained environments in 25S rRNA and lie preferentially near modeled Mg²⁺ ions. Competition with Fenton-silent Mn²⁺ broadly attenuates Fe-dependent cleavage, consistent with divalent cations being interchangeable in most, but not all, structural environments. These findings provide a comprehensive map of iron-dependent ribosome damage and introduce a methodology extensible to mapping locally induced chemical modifications onto other complex RNA structures.

## INTRODUCTION

The ribosome is among the most metal-dependent machines in the cell. Folding and stabilization of ribosomal RNA require hundreds of divalent cations, predominantly Mg²⁺, which neutralize the densely charged phosphate backbone and stabilize tertiary contacts between distant rRNA elements (Klein et al. 2004; Holvec et al. 2024; Leonarski et al. 2025). Although Mg²⁺ mediates most metal–RNA interactions because it is abundant in the intracellular environment (Yamagami et al. 2018; Dudev and Lim 2014), transition-metal ions can replace it as both nonspecific charge shields and specific ligands at metal-selective coordination sites (Saunders and DeRose 2016). Of particular relevance is ferrous iron (Fe²⁺), which resembles Mg²⁺ in ionic size and coordination geometry (Okafor et al. 2017) but can promote redox reactions. In early-Earth anoxic environments, Fe²⁺ is hypothesized to have served as the primary RNA cofactor, later replaced by Mg²⁺ following the onset of atmospheric oxygenation (Athavale et al. 2012). Consistent with this ancestry, Fe²⁺ and Mn²⁺ can substitute for Mg²⁺ and support translation by extant ribosomes *in vitro* (Bray et al. 2018). Despite the ribosome’s capacity to accommodate alternative divalent metals, the consequences of such metal exchange for ribosome integrity and function in cells remain poorly understood.

Iron-initiated Fenton-type reactions generate highly reactive hydroxyl radicals capable of damaging biomolecules (Pogozelski and Tullius 1998; Küpfer and Leumann 2014). In experimental biology, this reactivity has motivated the use of solvent-diffusible Fe(II)-EDTA chelates as footprinting reagents, capable of cleaving nucleic acids with little sequence preference and producing broadly distributed cleavage patterns modulated by backbone solvent accessibility (Celander and Cech 1990; Latham and Cech 1989). The test-tube chemistry of footprinting experiments, however, does not mirror the processes that take place inside cells, where iron metabolism, trafficking, and storage are tightly regulated and only trace amounts of labile iron are normally available (Helmann 2025; Galy et al. 2024). When not freely diffusible but rather retained in specific binding pockets within macromolecules, iron induces damage concentrated within angstroms of the site of radical generation, owing to the hydroxyl radical’s high reactivity and short half-life (Chevion 1988). Such spatially localized damage patterns produced by RNA-associated iron ions have been demonstrated experimentally in studies of folded catalytic RNA (Berens et al. 1998) and in tethered-Fe(II) hydroxyl radical probing of ribosomal protein neighborhoods (Heilek et al. 1995).

Several observations support a role for this localized chemistry in Fe²⁺-mediated oxidative damage to ribosomes in cells. In *Saccharomyces cerevisiae*, cleavage of 25S rRNA expansion segment 7 (ES7L) occurs in translating ribosomes and increases in mutants with dysregulated iron homeostasis (Shedlovskiy et al. 2017; Zinskie et al. 2018). Our studies have shown that the same rRNA cleavage can be reproduced *in vitro* by allowing limited amounts of Fe²⁺ to bind to purified ribosomes, and that is is attenuated in the presence of competing Mn²⁺ ions, which, unlike Fe²⁺, do not readily support hydroxyl radical generation through Fenton-type chemistry (Smethurst et al. 2020). In addition to ES7L cleavage, northern analysis detected other rRNA fragments following Fe²⁺-mediated reactions. However, their cleavage positions remained unmapped and it was not entirely clear whether the site specificity observed for ES7L cleavage reflected an unusual structure or composition of this expansion segment or represented one instance of a broader pattern.

A systematic analysis of Fe²⁺-mediated oxidative damage in rRNA requires accurate quantification of cleavage frequencies across thousands of nucleotides. Moreover, generation of hydroxyl radical from each metal-binding pocket could result in damage affecting residues that are spatially close in the tertiary structure of the folded rRNA but far apart in its primary sequence. Interpreting these damage patterns therefore calls for an approach operating in an analytical direction different from other high-throughput chemical modification mapping techniques such as SHAPE, which expose RNA to a diffusible reagent and use nucleotide-level reactivity scores to infer local structural features. In a sense, the experimental problem here is essentially reversed: the ribosome’s three-dimensional structure is known at near-atomic resolution, while the unknowns are where Fe-mediated damage occurs within that structure and why.

Here, we developed an approach that combines nucleotide-resolution profiling of rRNA strand breaks with structure-aware computational analysis to investigate how ribosome architecture shapes its susceptibility to iron-mediated localized radical chemistry. Our findings reveal a structurally organized landscape of iron-mediated oxidative rRNA damage and establish an experimental and analytical framework for investigating structural vulnerabilities in other complex RNAs.

## MATERIALS AND METHODS

### Ribosome purification and *in vitro* oxidative cleavage

Ribosomes were purified from an *S. cerevisiae rny1Δ* strain to minimize artifactual rRNA degradation during cell lysis (Shcherbik 2013), using sucrose-cushion ultracentrifugation as previously described (Trainor et al. 2021). Frozen aliquots of ribosomes (5 µg RNA equivalent) were incubated with 1 µM Fe²⁺ and 500 µM ascorbate for 10 min on ice (Zinskie et al. 2018). Where indicated, ribosomes were preincubated with 1 mM deferoxamine (DFO) or 400 µM MnCl₂ for 5 min before Fe²⁺/ascorbate addition. RNA was recovered by ethanol precipitation (Supplementary Methods, Sections B1–B2).

### Library preparation and sequencing

RNA was processed with or without T4 polynucleotide kinase (PNK) in the absence of ATP and ligated to a preadenylated 3′ adapter carrying a nine-nucleotide unique molecular identifier (UMI). Adapter-primed reverse transcription using WarmStart RTx (NEB) was followed by random-primed second-strand synthesis using Klenow Fragment (3′→5′ exo−, NEB), library indexing and PCR amplification. Libraries were subjected to paired-end Illumina sequencing (2 × 150 bp). Two independent Fe²⁺/ascorbate experiments and corresponding library preparations (referred to as Replicate 1 and 2) used aliquots of the same ribosome preparation and a shared untreated reference. DFO and Mn²⁺ pretreatment conditions were each represented by one matched +PNK/−PNK library set (Supplementary Methods, Sections B3–B6).

### Sequencing data processing and single-position analysis

Sequencing reads were processed using a custom UMI-based deduplication pipeline and aligned to the *S. cerevisiae* RDN37-1 reference. Nucleotide-level 3′-end counts were converted to relative end frequencies per million mapped ends (RFE; Table S1) and subjected to centered log-ratio (CLR) transformation following analysis-specific zero replacement. Across 5,219 eligible positions, Fe-responsive positions were selected based on CLR abundance exceeding the respective first quartiles in both conditions and ΔCLR ≥ log₂(5). The 117 positions identified in the primary +PNK comparison constituted the fixed discovery population for subsequent structural analyses. Nucleotide-resolution lollipop plots were generated independently using within-rRNA normalization of retained 3′-end counts (Supplementary Methods, Section C; Tables SM1–SM3).

### Sequence- and structure-aware neighborhood analyses

Sequence-localized hotspots were identified by centered five-nucleotide window averaging of RFE profiles, followed by CLR transformation and merging of consecutive positions exhibiting ΔCLR ≥ log₂(5).

For structure-aware neighborhood (SAN) analysis, rRNA profiles were mapped onto the yeast 80S ribosome structure (PDB 4V88; (Ben-Shem et al. 2011)). Neighborhood-averaged RFE profiles were calculated using minimum interatomic distance cutoffs of 2.5–10 Å, with 5 Å selected for the principal analysis. SAN-selected positions (ΔCLR > log₂(5)) were spatially clustered using HDBSCAN (Campello et al. 2013; McInnes et al. 2017), with a minimum cluster size and effective minimum sample value of five. Structural visualization was performed using PyMOL (Supplementary Methods, Section D).

### Structural characterization of Fe-responsive positions

Cleavage-associated sequence composition, secondary-structure topology, base-pairing environments and hSHAPE reactivity were characterized using RiboVision/R2DT structural templates, FR3D annotations and published hSHAPE measurements (Petrov et al. 2014; Sweeney et al. 2021; Leshin et al. 2011; Sarver et al. 2008).

Direct spatial connectivity was evaluated independently of SAN-based clustering by constructing graphs connecting formally selected residues within 5 Å of one another. Mg²⁺ proximity was quantified as the minimum distance between nucleotide sugar-phosphate backbone atoms and modeled Mg²⁺ ions in PDB 4V88. Connectivity and Mg²⁺ proximity were evaluated against randomized reference populations matched for rRNA identity and local structural packing. Joint associations with Mg²⁺ proximity and hSHAPE reactivity were examined using logistic regression (Supplementary Methods, Sections E1–E8).

### Mn²⁺-dependent attenuation

Attenuation was calculated from Fe²⁺/ascorbate Replicate 2 and Mn²⁺-pretreated +PNK profiles as the difference in within-rRNA centered log₂ 3′-end counts at jointly positive positions, without pseudocount addition. Attenuation was evaluated across the fixed discovery population, nonselected positions and structurally connected groups. Regression analyses controlling for underlying 3′-end abundance and Spearman correlations with modeled Mg²⁺ distances were performed as described in Supplementary Methods, Sections E9–E10.

### Statistical analysis

Analyses were performed using custom R and Python scripts. Statistical inference employed analysis-specific randomization procedures, Fisher’s exact tests, Mann–Whitney tests, correlation and regression analyses, with Holm correction for multiple comparisons where indicated. Sequence-group-preserving and structural-packing-matched randomizations were used to address aspects of nucleotide-level dependence. Detailed normalization procedures, statistical models, sampling designs, sensitivity analyses and computational reproducibility resources are provided in the Supplementary Methods (Sections C–F).

## RESULTS

### (1) A 3′-end profiling strategy for quantitative mapping of rRNA strand breaks

Understanding the structural basis for iron-dependent damage to rRNA in the ribosome requires an accurate representation of strand-break frequencies across the full length of the rRNA molecules. Two aspects of the problem shaped the design of the workflow we developed (Fig. 1).

**Figure 1.**
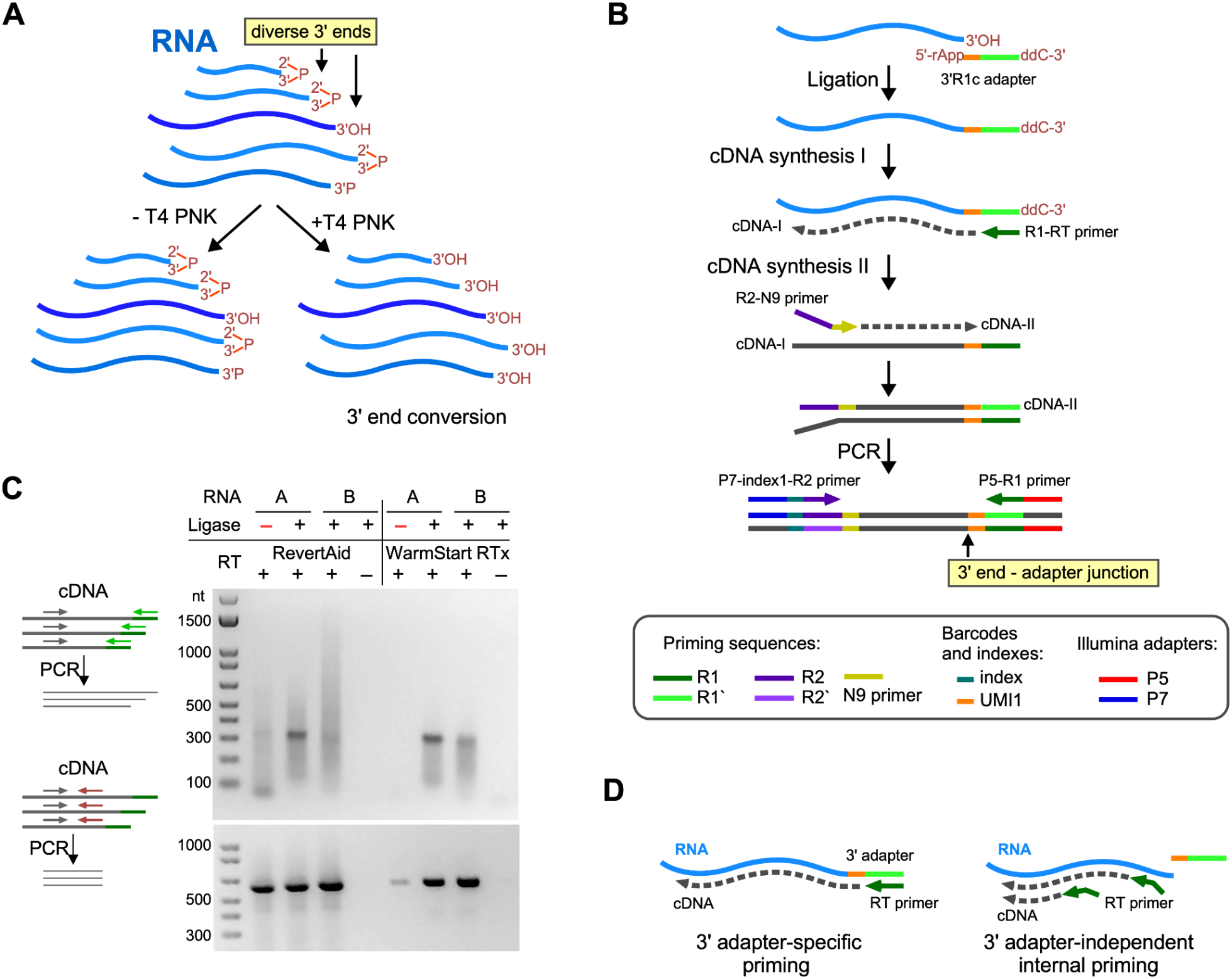
Development and optimization of the 3′-end profiling workflow. **(A)** Capture of RNA 3′ termini with different end chemistries. T4 PNK treatment converts 3′-phosphate and 2′,3′-cyclic phosphate ends to 3′-OH, expanding the population accessible to 3′-adapter ligation. **(B)** Workflow outline. Ligation-competent RNA 3′ ends are joined to the preadenylated 3′R1c adapter, which carries the Read 1 sequence and a randomized 9-nt UMI. First-strand cDNA synthesis is initiated from a primer annealed to the adapter. Random-primed second-strand synthesis with Klenow fragment introduces the Read 2 anchor (R2-N9), followed by indexing and PCR amplification. After the UMI, Read 1 crosses the adapter–RNA junction, allowing the RNA 3′ terminus to be assigned at nucleotide resolution after alignment to the reference rRNA sequence. **(C)** Optimization of first-strand cDNA synthesis to minimize internal priming. MMLV-based RevertAid and thermostable WarmStart RTx reverse transcriptases were tested on RNA with or without prior 3′-adapter ligation, followed by diagnostic PCR to distinguish adapter-dependent from internally primed cDNAs. WarmStart RTx strongly reduced ligation-independent products while retaining adapter-dependent cDNA synthesis. **(D)** Adapter-dependent and -independent reverse transcription. Authentic cDNA synthesis initiates from the primer annealed to the ligated adapter. Internal priming on the RNA template produces adapter-independent cDNAs that generate false 3′-end signals.

First, the end chemistry of the cleavage products was not known in advance. Depending on the mechanism, RNA phosphodiester-bond cleavage can generate 3′-OH, 3′-phosphate (3′-P), or 2′,3′-cyclic phosphate (2′,3′-cP) termini (Shigematsu et al. 2018). To capture different types of ends, we divided each RNA sample into matched aliquots processed with or without T4 PNK, whose phosphatase activity (Das and Shuman 2013) converts 3′-P and 2′,3′-cP termini to 3′-OH termini (Fig. 1A), which can then be ligated to a preadenylated 3′ adapter (3′R1c, Fig. 1B) using T4 RNA ligase 2. The −PNK libraries thus capture pre-existing 3′-OH termini only, whereas the +PNK libraries additionally recover phosphate-containing termini. This paired design allowed us to determine empirically which end chemistry predominates in the Fe²⁺/ascorbate reaction (see Fig. 2A, D, and E).

**Figure 2.**
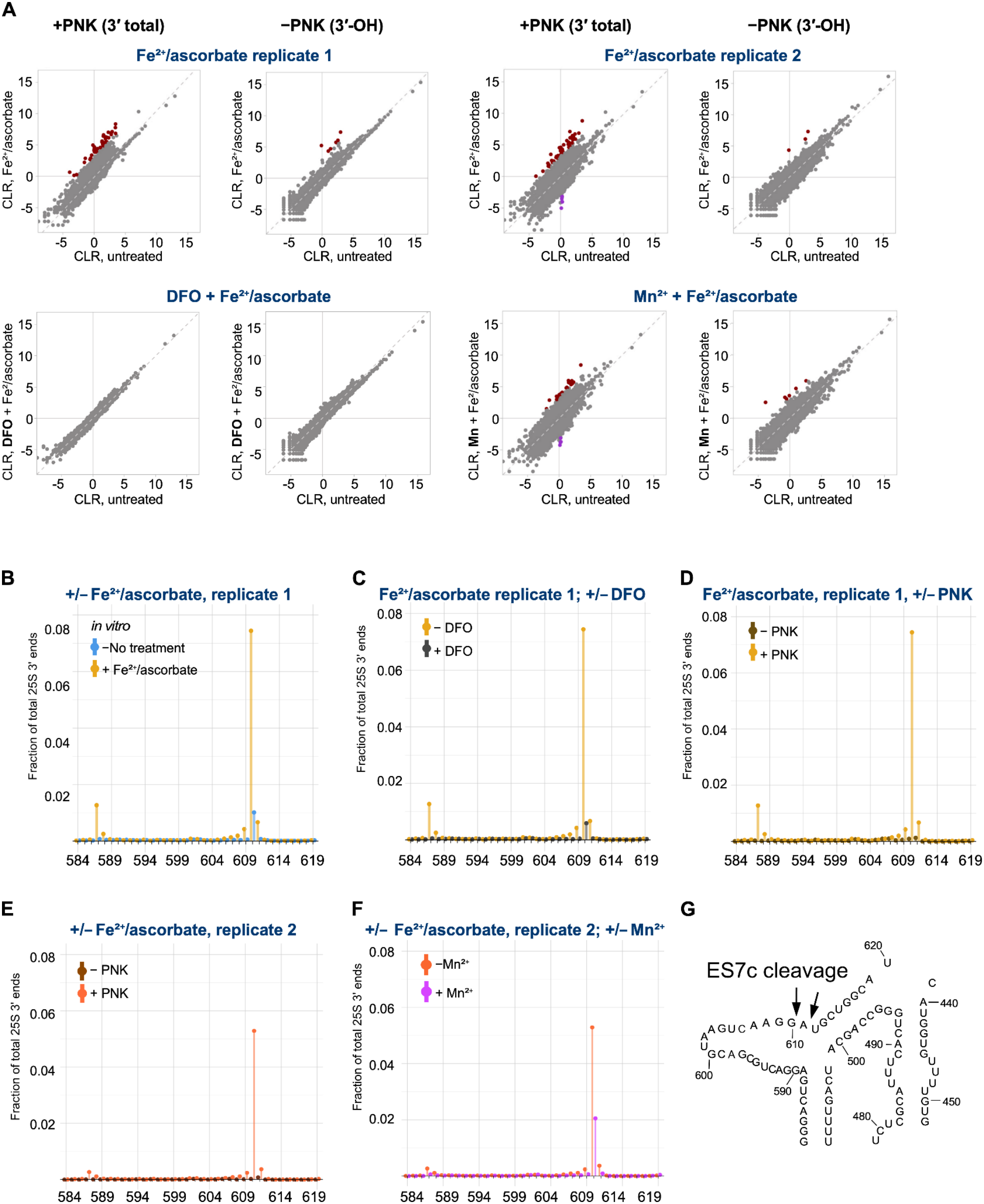
3′-end profiling reveals Fe-dependent changes in rRNA strand-break frequencies and reproduces the ES7L cleavage benchmark. **(A)** Pairwise comparison of CLR values for individual rRNA 3′-termini in treated (y-axis) versus untreated (x-axis) ribosomes. Experimental conditions used for each plot are as indicated. Burgundy and purple points indicate positions with ≥10-fold increases and decreases, respectively, relative to untreated ribosomes. The +PNK libraries shown for each experiment capture both directly ligatable and PNK-converted 3′ termini, whereas −PNK libraries capture only directly ligatable 3′-OH termini. The same untreated +PNK or −PNK library was used as the untreated reference in all experiments shown. **(B-F)** RNA 3′ termini captured within the ES7L region by 3′-end profiling. At each position, the 3′-end count is shown as a fraction of the total 3′-end counts mapped to 25S rRNA in each library (see Supplementary Methods for details). Comparisons are shown for untreated versus Fe²⁺/ascorbate-treated samples **(B)**, Fe²⁺/ascorbate-treated samples with and without DFO pretreatment **(C)**, PNK treatment **(D, E)**, or Mn²⁺ pretreatment (**F**). Panels B, C, and F show +PNK libraries. Panels B–D show data from Replicate 1; panels E and F show data from Replicate 2, corresponding to the experiments presented in panel A. Nucleotides are numbered according to mature 25S rRNA. **(G)** Secondary structure of the ES7L central junction of 25S rRNA, with arrows indicating the prominent Fe²⁺/ascorbate-induced cleavage sites previously mapped by primer extension. Nucleotides are numbered according to mature 25S rRNA.

Second, accurate quantification of strand-break frequencies required rigorous control of procedure-related artifacts, such as PCR-introduced duplicates. Because a few rRNA termini corresponding to native 3′ ends and several abundant internal rRNA breaks dominate the sequencing libraries, distinguishing their independently ligated copies from PCR duplicates required a sufficiently long (9-nt) unique molecular identifier (UMI) incorporated within the 3′R1c adapter. During optimization, we also found that conventional reverse transcriptases generate substantial adapter-independent cDNA through internal priming on the RNA template (Fig. 1C, D). Such products create a source of false 3′-end signals that are computationally indistinguishable from genuine termini. We found that using the thermostable WarmStart RTx reverse transcriptase with a high-temperature protocol markedly reduced this artifact (Fig. 1C). By contrast, we used low-temperature annealing in a random-primed Klenow synthesis to introduce the second sequencing anchor (R2-N9, Fig. 1B) to maximize priming diversity across the first-strand cDNA.

The resulting workflow (Fig. 1B) produces an Illumina library with an architecture that allows precise identification of the position of each captured 3′ terminus in rRNA. Full experimental details and step-by-step protocols for the procedures are provided in Supplementary Methods.

### (2) Fe²⁺/ascorbate produces a site-selective, iron-dependent landscape of rRNA strand breaks

Our previous studies have shown that ascorbate-driven redox cycling of ribosome-bound Fe²⁺ in purified yeast ribosomes produces reproducible patterns of rRNA strand breaks, including the landmark ES7L cleavage (Zinskie et al. 2018). This cell-free system enables systematic investigation of Fe-dependent rRNA cleavage in ribosomes under chemically defined conditions, without the added complexity of cellular RNA processing and turnover. To characterize iron-induced rRNA strand breaks comprehensively, we performed 3′-end profiling (Fig. 1B) on purified ribosomes that were either left untreated as baseline controls or subjected to calibrated Fe²⁺/ascorbate treatments. For each condition, +PNK and −PNK libraries were prepared, indexed, pooled, and sequenced.

First, we quantified the frequency at which each nucleotide position in rRNA appeared as a 3′ terminus in the resulting libraries following Fe²⁺/ascorbate treatment. For library comparison, raw 3′-end counts were then converted to relative end frequencies (RFE), representing the proportion of all mapped 3′ ends in the library occurring at each position and subjected to centered log-ratio (CLR) transformation, which expresses the abundance of each terminus as a log₂ ratio to the geometric mean across all 5,219 analyzed rRNA positions in the same library (see Supplementary Methods for full details). Plotting CLR values of treated against untreated libraries (Fig. 2A) revealed a number of rRNA-derived 3′ termini whose relative abundance increased after Fe²⁺/ascorbate treatment in +PNK libraries, and a smaller population of such termini in −PNK libraries. The larger population recovered after PNK treatment indicates that a major fraction of Fe-induced cleavage products initially carry phosphate-containing 3′ termini (3′-P and/or 2′,3′-cP), which become ligation-competent only after PNK converts them to 3′-OH. We consider the implications of this end chemistry for the mechanism of Fe-mediated strand scission in the Discussion.

To evaluate the iron dependence of the cleavage reaction, ribosomes were pretreated with deferoxamine (DFO) in one experiment and with Mn²⁺ in the other. DFO is an iron-specific chelator, while Mn²⁺ is an ion that can compete with Fe²⁺ for binding sites but cannot sustain Fenton-type chemistry (Smethurst et al. 2020). In the presence of DFO, the 3′-end CLR values across the rRNA closely followed the baseline observed in untreated ribosomes (Fig. 2A, DFO +Fe²⁺/ascorbate). Notably, the suppression of the −PNK signal by DFO indicates that the less abundant 3′-OH termini observed in Fe²⁺/ascorbate libraries were also products of the Fe-dependent reaction. In contrast to iron chelation, Mn²⁺ pretreatment reduced the number of strongly enriched termini rather than eliminating them (Fig. 2A, Mn²⁺+Fe²⁺/ascorbate), consistent with competition at metal-binding sites rather than complete suppression. The overall 3′-end abundance profiles obtained from the two Fe²⁺/ascorbate-treated samples were highly concordant in both +PNK and −PNK libraries (Fig. S1A, B; Extended Supplementary Results ESR1); collectively, these findings support the conclusion that 3′-end profiling reproducibly captures rRNA strand breaks that are dependent on available iron, localized to a subset of rRNA positions, and predominantly possess phosphate-containing 3′ termini.

### (3) The 3′-end profiling workflow recapitulates the previously characterized Fe-dependent cleavage in ES7L of 25S rRNA

Before using the profiling data to identify previously unknown Fe-dependent cleavage sites, we asked whether the workflow could recover the ES7L cleavage, whose position and biochemical behavior have been established previously (Shedlovskiy et al. 2017; Smethurst et al. 2020; Zinskie et al. 2018). To visualize individual 3′ termini across the ES7L region, we plotted the 3′-end abundance at each nucleotide position, normalized within each library to 3′-end counts across 25S rRNA (Fig. 2B–F). This format displays per-position abundance rather than treatment-dependent change, which allows local profiles to be compared directly between conditions.

Comparison of +PNK libraries from Fe²⁺/ascorbate-treated ribosomes with untreated and DFO-treated ribosomes revealed a prominent, sharply localized terminus within the ES7L central junction (Fig. 2B, C). A weaker ES7L signal was also detectable in untreated ribosomes, consistent with the vulnerability of this site to oxidative damage reported *in vivo* (Shedlovskiy et al. 2017) and, potentially, during ribosome purification. The ES7L cleavage products were strongly enriched in the +PNK libraries (Fig. 2D, E), indicating that they carry phosphate-containing 3′ termini that require PNK conversion for ligation, consistent with the global end-chemistry pattern (Fig. 2A). DFO pretreatment strongly suppressed the Fe²⁺/ascorbate-induced ES7L peak (Fig. 2C), confirming its dependence on available iron. Mn²⁺ pretreatment reduced the peak but did not abolish it (Fig. 2F), consistent with competition between Mn²⁺ and Fe²⁺ at the ES7L metal-binding environment. The metal dependence of the ES7L signal thus reproduced the behavior established in our previous biochemical studies (Smethurst et al. 2020).

The dominant ES7L terminus, at G610 (Fig. 2B–F), corresponds to the reverse transcriptase stop at A611 observed previously by primer extension (Fig. 2G; (Shedlovskiy et al. 2017)). The two methods report opposite sides of the same strand break: 3′-end profiling identifies the last nucleotide upstream of the break, whereas primer extension identifies the position at which reverse transcriptase aborts cDNA synthesis at the 5′ end of the downstream fragment. Thus, 3′-end profiling detects a previously characterized Fe-dependent rRNA cleavage event at nucleotide resolution, reproduces its metal dependence and shows that the cleavage products carry phosphate-containing 3′ ends.

### (4) Fe-responsive strand breaks concentrate in multi-position hotspots along the primary sequence

Having confirmed that 3′-end profiling recovers the ES7L benchmark, we next used it to identify previously unresolved Fe-responsive cleavage positions. When the Fe-dependent enrichment (2^ΔCLR^) of each 3′ terminus was plotted against its abundance (Fig. 3A, left), the constitutively abundant mature 18S, 5.8S, and 25S termini showed little treatment-dependent change, whereas a distinct group of internal rRNA positions was strongly enriched after Fe²⁺/ascorbate treatment. DFO pretreatment markedly suppressed this enrichment (Fig. 3A, right). To focus on the most prominent Fe-dependent strand breaks, we retained positions that met two criteria: CLR abundance above the first quartile in both untreated and treated libraries, and at least fivefold enrichment (ΔCLR ≥ log₂5) (Fig. 3B). These criteria identified 117 Fe-responsive positions among the 5,219 analyzed rRNA nucleotides: 80 in 25S and 37 in 18S rRNA, with none in 5.8S rRNA (Fig. 3C; Fig. S2A; Table S2). When positions were ranked by CLR abundance in the treated library, the ES7L terminus at G610 ranked first among the Fe-responsive positions (Fig. 3C). This ranking is consistent with the prominent appearance of the ES7L-derived fragment in northern hybridization and primer-extension analyses (Shedlovskiy et al. 2017; Smethurst et al. 2020; Zinskie et al. 2018). Applying the same criteria to a replicate Fe²⁺/ascorbate experiment using the shared untreated reference identified 100 Fe-responsive positions, of which 84 overlapped with the original set of 117 (Fig. S1C; Extended Supplementary Results ESR1).

**Figure 3.**
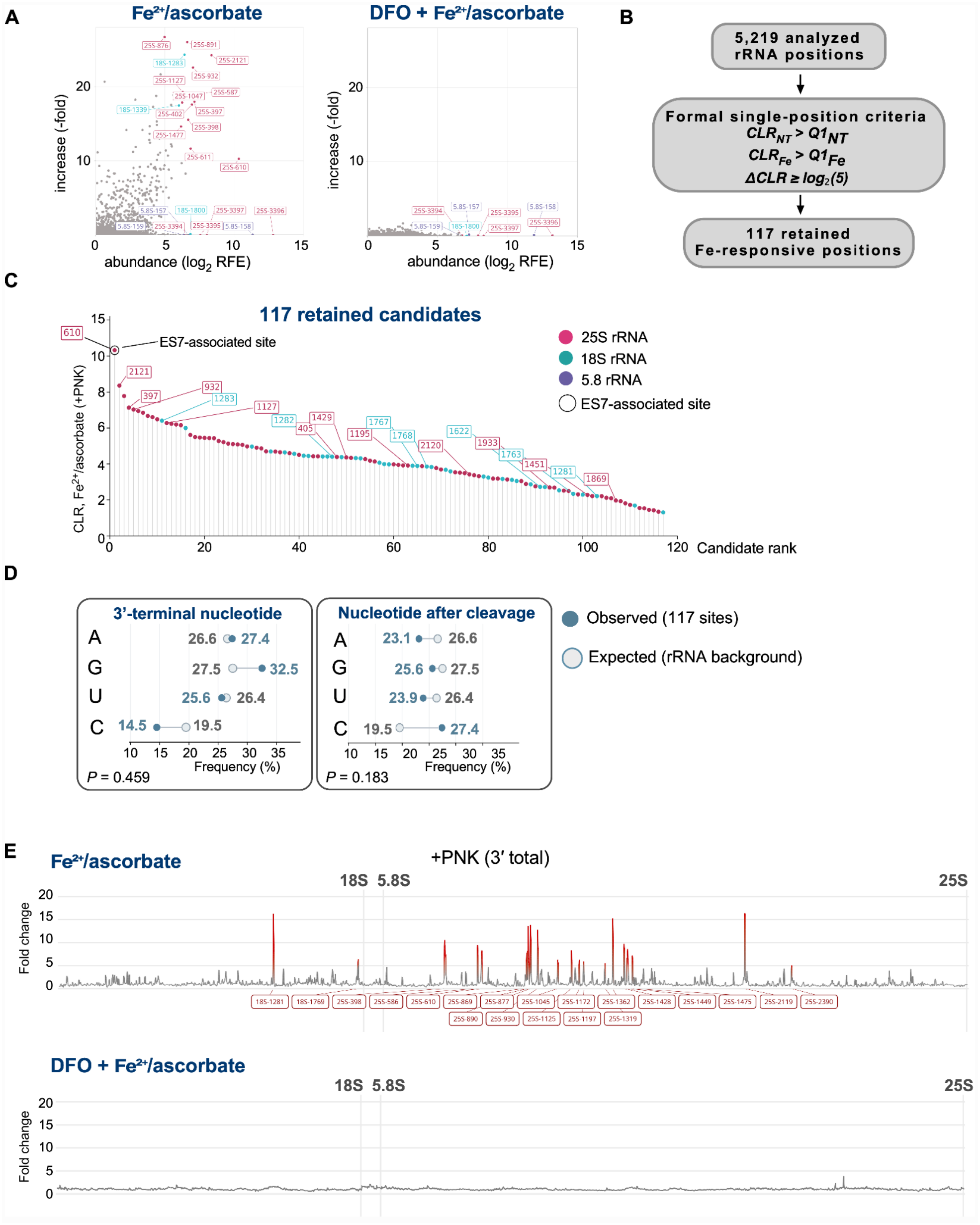
Identification of Fe-responsive rRNA cleavage positions and sequence hotspots. **(A)** Fe-dependent enrichment of rRNA 3′ termini plotted against their abundance in the +PNK libraries (Replicate 1) after Fe²⁺/ascorbate treatment (left) and the same with DFO pretreatment (right). The top 15 internal positions with high abundance and enrichment are labeled in the left panel. Mature rRNA termini, indicated at the bottom, show no significant changes with either treatment. **(B)** Selection of the 117 Fe-responsive positions. Of 5,219 analyzed rRNA positions, candidates were retained if their CLR abundance exceeded the first quartile (Q1) in both untreated and Fe²⁺/ascorbate-treated libraries and their enrichment satisfied ΔCLR ≥ log₂5. **(C)** The Fe-responsive positions ranked by CLR abundance in the Fe²⁺/ascorbate-treated library. The top-ranking ES7L cleavage position G610 is marked with an open circle. Selected nucleotides are labeled using mature rRNA numbering. The complete ranked list and enrichment values are provided in Table S2. **(D)** Nucleotide composition at the 3′ terminal (n) and the immediate downstream (n+1) nucleotide of the 117 Fe-responsive positions. Filled circles indicate observed frequencies; open circles indicate frequencies expected from the rRNA-species-weighted composition of eligible internal cleavage bonds in 18S and 25S rRNAs. Frequencies are expressed as percentages. No significant overall nucleotide preference was detected on either side of the cleavage position. **(E)** Distribution of Fe-induced cleavage hotspots (shown in red) identified along the primary sequences of 18S, 5.8S, and 25S rRNAs using a 5-nt sliding window (see Fig. S2B, Table S3, and Supplementary Methods for details). Profiles are shown for Fe²⁺/ascorbate treatment alone (top) and DFO pretreatment followed by Fe²⁺/ascorbate (bottom). Each hotspot is labeled by the position with the highest single-nucleotide ΔCLR within it.

Given the observed selectivity in Fe-responsive positions, we first asked whether this reflected a preference for particular nucleotides flanking the cleaved phosphodiester bond. Neither the nucleotide at the 3′ terminus (n) nor the immediately downstream nucleotide (n+1) exhibited a statistically significant overall difference in composition from the corresponding rRNA background (Fig. 3D; Extended Supplementary Results ESR2). Thus, nucleotide identity at the cleaved bond does not account for cleavage-site selection. A closer examination of the data, however, revealed a striking pattern: Fe-responsive positions frequently occurred at several consecutive nucleotides rather than at isolated sites (Fig. S2A; Extended Supplementary Results ESR2). This pattern suggests that Fe-dependent cleavage can affect short stretches of consecutive phosphodiester bonds rather than isolated single bonds. To identify such multi-position damage sites systematically, we integrated the 3′-end signal across adjacent nucleotides using a five-nucleotide sliding window (Fig. 3E, Fig. S2B). This analysis identified 20 sequence hotspots (Table S3): 18 in 25S and 2 in 18S rRNA, with none in 5.8S rRNA. A hotspot may reflect a single prominent position dominating the window or arise from several neighboring positions with modest individual signals (Fig. S3). DFO pretreatment virtually abolished the hotspot pattern (Fig. 3E).

Together, the single-position and hotspot analyses reveal a highly nonuniform landscape of Fe-dependent rRNA cleavage. Rather than being distributed evenly along the rRNA sequence, Fe-responsive strand breaks occur at selected positions and often affect short runs of neighboring phosphodiester bonds.

### (5) Structure-aware neighborhood analysis reveals spatial clustering of Fe-responsive damage within the ribosome

One potential explanation for the concentration of Fe-dependent cleavages among neighboring nucleotide positions is their proximity to a bound iron ion, which can locally generate reactive hydroxyl radicals (Chevion 1988; Berens et al. 1998; Heilek et al. 1995). Since hydroxyl radical damage from a bound metal radiates outward in three dimensions, mapping cleavage frequencies onto the primary sequence cannot fully capture relationships between positions that may be distant in the primary sequence but brought into proximity by rRNA folding within the ribosome.

To overcome this limitation, we extended our neighborhood analysis to three-dimensional structural space. We mapped the 3′-end profiling data onto the *S. cerevisiae* 80S ribosome structure (PDB 4V88; (Ben-Shem et al. 2011)), defining a 5 Å structural neighborhood for each structurally resolved nucleotide (Fig. 4A). This cutoff allowed us to capture close structural neighbors without the broader averaging that would result from larger neighborhoods (Fig. S4A; Extended Supplementary Results ESR3). Next, we calculated a structure-aware neighborhood (SAN) score, analogous to our sequence-hotspot analysis, but using the three-dimensional structural neighborhood as the grouping principle instead of the primary sequence window (Fig. 4A). Applying a fivefold enrichment threshold to the SAN scores identified 97 individual positions, which formed 44 contiguous regions along the primary rRNA sequences (Table S4), of which 18 regions overlapped hotspots identified by primary-sequence analysis (Table S5; Extended Supplementary Results ESR4). It is important to note that while the SAN analysis reveals spatial patterns of damage that sequence-based approaches miss, it does not identify individual cleavage sites because a high SAN score can result from Fe-dependent cleavage-associated signals in the surrounding structural neighborhoods without detectable individual Fe-dependent enrichment at the reference nucleotide (Fig. S4B).

**Figure 4.**
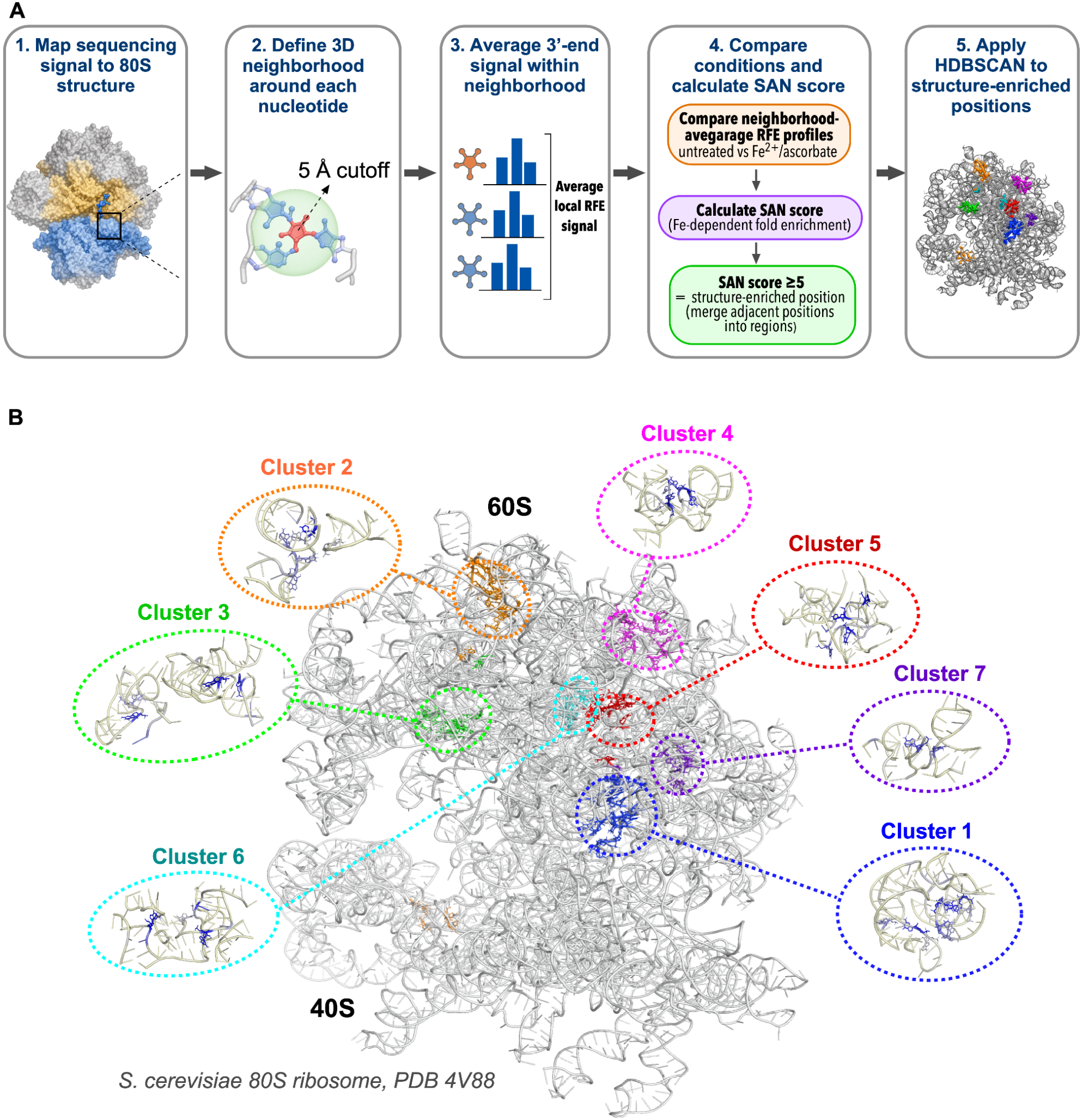
Structure-aware neighborhood analysis identifies spatial concentrations of Fe-associated rRNA damage in the ribosome. **(A)** Structure-aware neighborhood (SAN) analysis workflow. Nucleotide-resolved 3′-end profiling data were mapped onto the *S. cerevisiae* 80S ribosome structure (PDB 4V88). For each mapped nucleotide, a structural neighborhood was defined as the nucleotide itself and all other rRNA residues within a minimum atom-to-atom distance of 5 Å. RFE values within each neighborhood were averaged separately for untreated and Fe²⁺/ascorbate-treated libraries, log-transformed, and centered. The resulting SAN score is a metric of Fe-dependent damage enrichment in a nucleotide’s structural surroundings, rather than at the nucleotide itself. Positions with a SAN score ≥ 5 were retained, and consecutive positions along the primary rRNA sequence were merged into regions for reporting. HDBSCAN was then applied to the geometric centers of the individual SAN-selected nucleotides to identify spatial clusters. Because HDBSCAN evaluates clustering across a hierarchy of density thresholds, it accommodates irregularly shaped clusters of variable density and leaves positions that do not satisfy the clustering criteria unassigned. See Supplementary Methods for computational details. **(B)** The seven spatial clusters mapped onto the ribosome. The central view shows the full ribosome, with the 60S and 40S subunits indicated, and each cluster marked in a distinct color. The central representation shows HDBSCAN assignments of SAN-selected positions, whereas the enlarged views show selected nucleotide positions within and around the corresponding cluster-associated structural environments. In the enlarged views, highlighted residues are colored by individual Fe-dependent fold enrichment (rather than SAN score), with darker blue indicating greater enrichment. These selected positions do not necessarily coincide with HDBSCAN cluster members. The HDBSCAN cluster assignments are provided in Table S4, and the positions selected for structural interpretation and their relationships to the computationally defined clusters are documented in Table S6 (“Illustrated positions” and “Expanded inventory”).

To investigate whether SAN-selected positions form higher-order spatial groups, we applied HDBSCAN, a density-based clustering algorithm that does not require the number of clusters to be specified in advance, using the geometric centers of the 97 SAN-selected nucleotides, independently of their individual enrichment values or SAN scores (Fig. 4A; see Supplementary Methods). HDBSCAN assigned 91 nucleotides to seven spatial clusters, all located in the 60S subunit, leaving six nucleotides unclustered (Fig. 4B; Table S4; Table S6, “HDBSCAN assignments”). Notably, Cluster 2 contained SAN-selected positions associated with the ES7L region together with positions in its structural neighbors, thus placing this benchmark cleavage within one of the clusters recovered by the unbiased analysis. The remaining six clusters identified previously uncharacterized spatial associations among SAN-selected positions, including rRNA elements widely separated in the primary sequence but located in proximity in the ribosome structure. The five SAN-selected positions in 18S rRNA did not satisfy the density requirements for HDBSCAN clustering. For structural interpretation, selected individually Fe-responsive 18S positions were examined separately as two descriptive structural groups based on their structural locations and the two 18S sequence hotspots (Table S3; Table S6, “Illustrated positions”). The clusters and the two descriptive 18S groups are described in the Supplementary Structural Atlas (Extended Supplementary Results ESR5).

Together, these results indicate that the organization of Fe-dependent rRNA cleavages extends beyond the concentration of strand breaks in the primary sequence. The structure-aware analysis reveals local structural neighborhoods with elevated Fe-associated damage that converge into broader spatial territories, several of which unite rRNA elements that are distant in the primary sequence.

### (6) Spatial clusters of Fe-associated damage are associated with distinct structural and functional contexts of the 60S subunit

To better understand the topography of the regions with intense Fe-associated damage in the ribosome, we focused on three 60S clusters selected to illustrate complementary aspects of the structure-aware analysis (Fig. 5): (i) the spatial convergence of Fe-responsive positions widely separated in the primary sequence (Cluster 1), (ii) the extension of a previously characterized Fe-dependent cleavage site within ES7L to a broader structural environment (Cluster 2), and (iii) the identification of Fe-associated damage within the ribosomal exit-tunnel vestibule, a hub for co-translational protein folding (Cluster 4).

**Figure 5.**
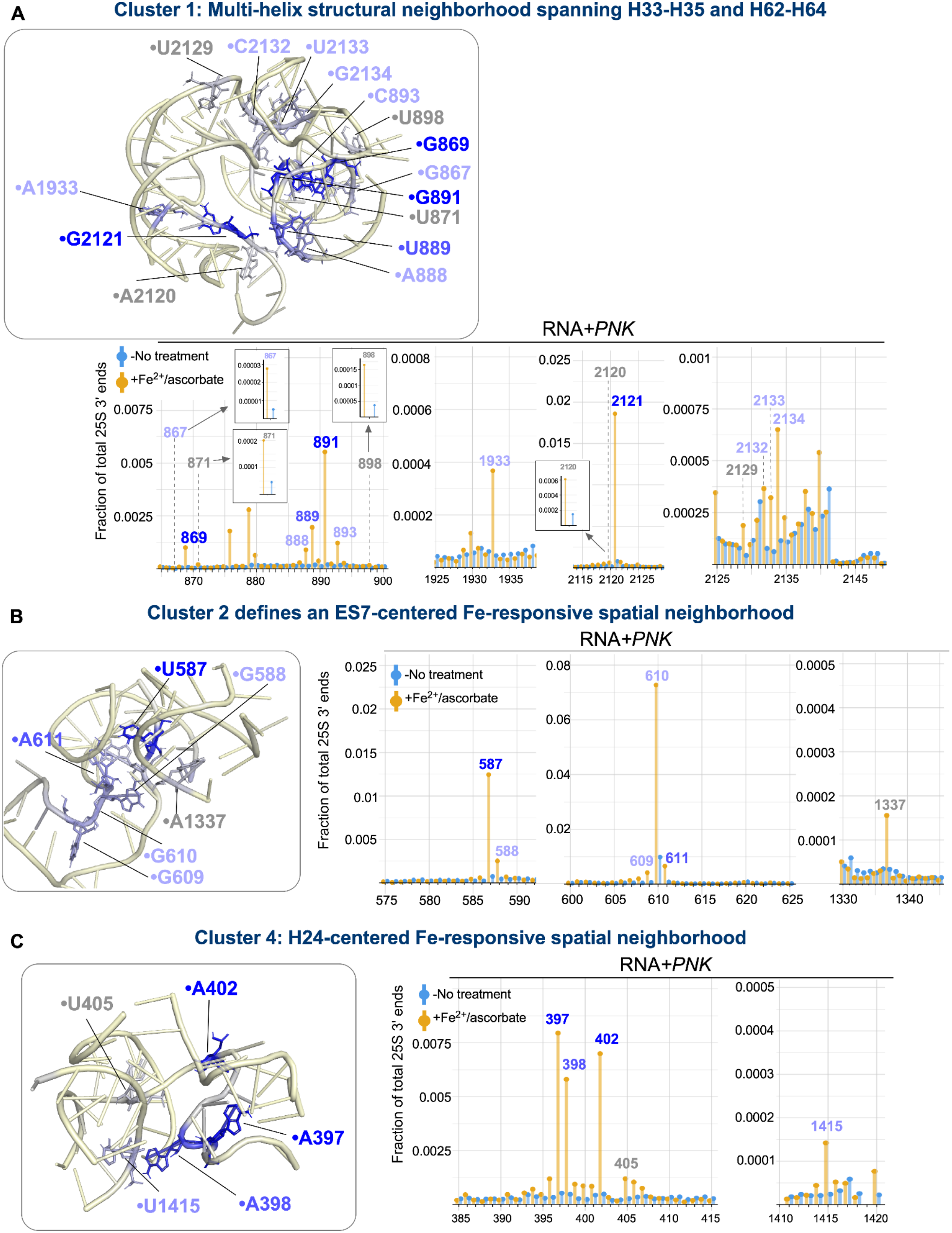
Structural environments associated with representative 60S spatial clusters. Nucleotide positions selected for illustration include formal cluster members, additional individually Fe-responsive positions, and nucleotides that provide structural context. The illustrated nucleotides are color-coded according to their individual CLR-scale fold enrichment (2^ΔCLR^), with darker blue indicating greater enrichment (Table S6). Corresponding lollipop plots show normalized distributions of 3′ ends in untreated (blue) and Fe²⁺/ascorbate-treated (gold) +PNK libraries. Each bar indicates the fraction of 3′ ends at a given position relative to the total number of ends mapped to 25S rRNA in the same library. Highlighted residues are labeled in blue to indicate their treatment-dependent enrichment, as above. All positions are numbered according to mature yeast 25S rRNA. See Supplementary Fig. S6 and S7 for more detailed views of the structures. **(A) Cluster 1: Multi-helix structural environments spanning H33–H35 and H62–H64.** This structural environment comprises several widely separated regions of the 25S rRNA primary sequence, including those around nucleotides 867–898, 1933, and 2120–2134. Strongly enriched Cluster 1 members (dark blue) include G869 and G891, as well as the prominent 3′-end peak at G2121. Notably, even low-frequency strand-break positions G867, U871, U898, and A2120 show at least fivefold individual Fe-dependent enrichment (see insets for expanded plotting scales). **(B)** Cluster 2: ES7L-centered Fe-responsive structural neighborhood. Highlighted Fe-responsive nucleotide positions include U587, G588, G609, G610, and A611 within ES7L, together with the sequence-distant A1337. These include the prominent ES7L-associated peak at G610 and the highly enriched U587. For clarity, only the ES7L-associated portion of the larger Cluster 2 (Table S6, “HDBSCAN assignments“) is shown. **(C) Cluster 4: H24-associated structural environment.** Cluster members include A397, A398, A402, and U405 in the area of H24, together with U1415. As in Cluster 1 (panel A), this illustrates how Fe-responsive positions that are both close and distant in the primary sequence can nevertheless be associated within the same spatially defined cluster.

**Cluster 1** encompasses the H33–H35 region of domain II and the sequence-distant H62–H64 region of domain IV (Figs. 5A and S6). Examination of individual cleavage signals within and around this cluster revealed multiple individually Fe-responsive positions associated with both structural elements (Table S6). The nucleotide-resolution profiles reveal pronounced differences in the abundance of Fe-induced 3′ termini, with a prominent signal at G891, strong Fe-dependent enrichment at G869, and lower-abundance signals at A888, U889, and C893. The high concentration of Fe-responsive positions in this area also gives rise to several hotspots detected in the primary sequence analysis (hotspots 6, 7, 8; Table S3). These positions converge in the folded 60S subunit with A1933 and the A2120–G2121 region, located more than 1,000 nucleotides away in the primary sequence. Cluster 1 thus illustrates how Fe-associated damage of different intensities across widely separated rRNA sequence intervals converges within a common three-dimensional structural environment.

Within the domain II component of this structural environment, Fe-responsive 3′ termini include two 2′-O-methylated residues, Gm867 and Um898 (Lowe and Eddy 1999; Piekna-Przybylska et al. 2007; Yang et al. 2016). The domain IV component includes A1933, located near the base of expansion segment 27 (ES27L). Notably, depletion of the DEAD-box RNA helicase Spb4 reduces the DMS accessibility of this nucleotide (Brüning et al. 2018), consistent with the extensive Spb4-dependent remodeling of this region during pre-60S subunit maturation observed in cryo-EM studies (Cruz et al. 2022; Mitterer et al. 2023). These observations identify Cluster 1 as a structurally dynamic interface where two 60S subunit rRNA domains come into close proximity.

**Cluster 2** comprises 19 SAN-selected positions distributed across eight sequence intervals, including regions associated with the conserved central junction of ES7L (Table S4, Table S6, “HDBSCAN assignments”). Of these 19 cluster members, six exhibit individual Fe-dependent enrichment of at least fivefold: U587, G588, G609, G610, A611, and A1337 (Figs. 5B and S7A; Table S6), with particularly prominent Fe²⁺/ascorbate-responsive 3′-end accumulation at G610. While Fe-dependent cleavage within the central junction of ES7L has been characterized previously ((Shedlovskiy et al. 2017; Zinskie et al. 2018); Fig. 2B–F), the structure-aware analysis reveals new Fe-responsive positions, at U587 and G588, that lie in spatial proximity to G609–A611 (Fig. 5B). Likewise, A1337 lies outside ES7L in the primary sequence but is spatially associated with this cleavage environment in the folded ribosome. Thus, the structure-aware analysis not only recovers the previously characterized ES7L cleavage site but also reveals additional Fe-responsive positions within its three-dimensional neighborhood.

ES7L is one of the largest and most evolutionarily diverse expansions of the conserved ribosomal core (Hariharan et al. 2023). Previous studies have implicated ES7L in yeast 60S subunit biogenesis (Ramesh and Woolford 2016; Wang et al. 2021) and in the binding of aminoacyl-tRNA synthetases and factors involved in nascent polypeptide processing, ribosome biogenesis and stress responses (Krauer et al. 2021; Knorr et al. 2019; Duppe et al. 2025; Gómez Ramos et al. 2016). Despite the expansion of its peripheral helices during eukaryotic evolution, ES7L retains a conserved central junction structural motif known as the ES7 Signature Fold (Biesiada et al. 2022). Our previous studies showed that subtle perturbations to the ES7L central junction can induce proteotoxic stress without abolishing ribosomal translational activity (Ghosh et al. 2020). This junction constitutes the focal point of the Fe-responsive oxidative damage associated with Cluster 2.

**Cluster 4** reveals a Fe-responsive structural environment within the polypeptide exit-tunnel vestibule. The cluster contains a compact group of individually Fe-responsive positions in Helix 24 (H24): A397, A398, and A402, each producing prominent Fe²⁺/ascorbate-dependent 3′-end peaks, and U405, which exhibits a lower-abundance signal. These positions converge spatially with U1415, which lies within a separate internal-loop element approximately 1,000 nucleotides away in the linear rRNA sequence (Figs. 5C and S7B; Table S6).

The spatial convergence of these positions is particularly interesting in view of the role of the exit-tunnel vestibule in nascent polypeptide passage and co-translational protein folding. Molecular-dynamics simulations of an archaeal ribosome predicted that a 23S rRNA tetraloop within H24 and ribosomal protein eL39 could form a dynamic gate-like element at this site (Petrone et al. 2008), while subsequent structural studies highlighting the contribution of eL39 to the architecture of the tunnel vestibule and its interactions with the translocon further underscore the functional significance of this region (Voorhees et al. 2014; Micic et al. 2022). Structural and mutational studies have also identified H24 as an important anchoring site for the ribosome-associated chaperone complex (RAC), mediated by interactions between the H24 tetraloop and conserved arginine residues of the Zuo1 homology domain (ZHD) (Kaschner et al. 2015; Kišonaitė et al. 2023; Lee et al. 2016). Both the H24-containing and U1415-containing structural elements are positioned adjacent to overlapping ribosomal-protein environments involving uL4, uL22, and uL24 (Ben-Shem et al. 2011). Notably, U1415 has no established residue-specific functional role, and its association with this exit-tunnel-associated cluster emerged from the spatial analysis rather than from prior functional annotation.

These few examples illustrate how spatial clustering identifies structurally and functionally distinct rRNA environments susceptible to Fe-mediated damage, providing a framework for exploring the functional consequences of such damage in the future studies. A comprehensive inventory of the analyzed nucleotide positions, including their individual enrichment values, SAN scores, and spatial relationships to the computationally defined clusters, is provided in Table S6 (“Expanded inventory”). Detailed structural descriptions of the remaining four 60S clusters and the two descriptive 40S groups are provided in the Supplementary Structural Atlas (Extended Supplementary Results ESR5, Figs. S5-S12).

### (7) Fe-responsive rRNA positions show nonrandom spatial connectivity and distinctive local structural features

The SAN analysis (Fig. 4) identified structural neighborhoods with elevated Fe-associated damage in rRNA. Subsequent HDBSCAN clustering revealed broader spatial concentrations of SAN-selected positions. Neither analysis, however, directly establishes whether individual Fe-responsive nucleotides themselves exhibit nonrandom spatial organization. Therefore, we devised a complementary position-based structural-connectivity approach (Fig. 6A) to ask whether the Fe-responsive positions lie closer to one another in the ribosome than expected by chance. In this analysis, positions within 5 Å of each other (including consecutive nucleotides) were considered directly connected, and positions linked directly or through other Fe-responsive positions formed connected groups. We then compared the observed number of groups with randomizations matched for local RNA packing, separately for each rRNA. Applying this algorithm to Fe-responsive positions yielded 43 groups in 25S rRNA and 28 groups in 18S rRNA, which in both cases was substantially fewer than expected under the packing-matched null model (Fig. 6B). Thus, Fe-responsive positions in both rRNAs are more spatially connected than local RNA packing alone predicts.

**Figure 6.**
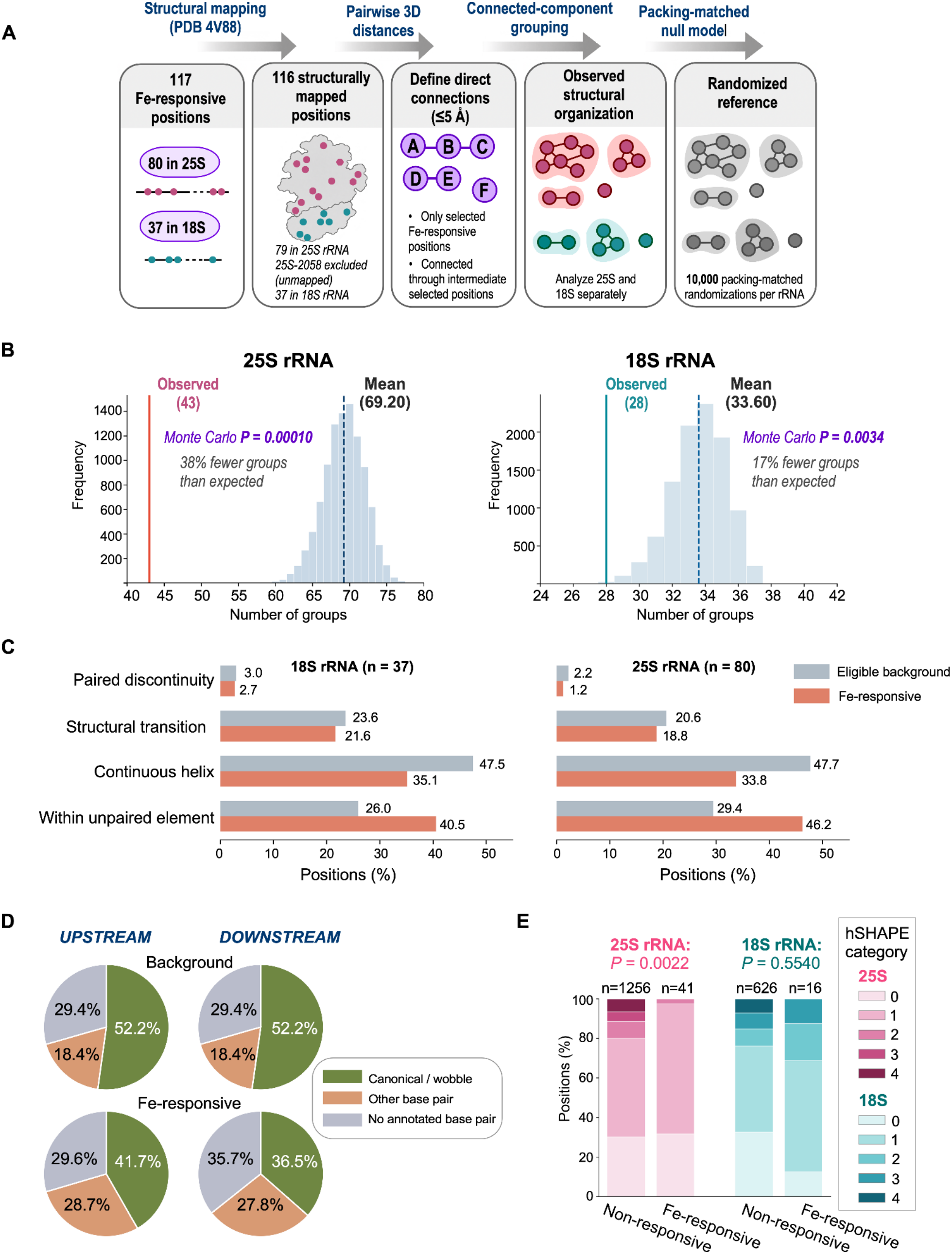
Spatial connectivity, secondary-structure context, and hSHAPE reactivity of Fe-responsive rRNA positions. **(A)** Schematic of the spatial-connectivity analysis. Of the 117 Fe-responsive positions (Table S2), 116 could be mapped onto the *S. cerevisiae* 80S ribosome structure (PDB 4V88); 25S position 2058 lacked coordinates. Direct connections were defined between these 116 Fe-responsive positions with a minimum interatomic distance of ≤5 Å, including consecutive nucleotides. Connected groups comprised positions linked directly or through other Fe-responsive positions; isolated positions counted as single-member groups. Observed group counts were compared with 10,000 Monte Carlo randomizations matched for local RNA packing, performed separately for 25S and 18S rRNAs. **(B)** Fe-responsive positions in both rRNAs exhibit greater spatial connectivity than predicted by local RNA packing. Histograms show the distributions of connected-group counts obtained from packing-matched randomizations. Solid vertical lines indicate the observed numbers of groups; dashed lines indicate the means of the corresponding null distributions. In 25S rRNA, 79 positions formed 43 connected groups, compared with an expected mean of 69.20 (Monte Carlo *P* = 0.0001; about 38% fewer than expected). In 18S rRNA, 37 positions formed 28 connected groups, compared with an expected mean of 33.60 (*P* = 0.0034; about 17% fewer). **(C)** Secondary-structure context of Fe-responsive cleavage positions. Bars compare the percentages of Fe-responsive positions (orange) with the eligible rRNA background (gray). Fe-responsive positions were enriched within unpaired elements in both 18S (15 of 37 positions, 40.5% versus 26.0%; *P* = 0.0493) and 25S (37 of 80, 46.3% versus 29.4%; *P* = 0.0046) rRNAs, whereas continuous helices were underrepresented. **(D)** Distribution of base-pairing interactions immediately upstream (n) and downstream (n+1) of Fe-responsive cleavage sites, classified from FR3D annotations of PDB 4V88. Pie charts compare the observed frequencies among 115 structurally evaluable Fe-responsive positions (bottom) with the rRNA-weighted background (top); 25S-2058 and 18S-1699 could not be evaluated. Canonical or wobble pairing was depleted downstream (36.5% versus 52.2% expected; Holm-adjusted *P* = 0.0036). Other annotated base pairs were enriched upstream (28.7% versus 18.4%; Holm-adjusted *P* = 0.027) and downstream (27.8% versus 18.4%; Holm-adjusted *P* = 0.044). **(E)** hSHAPE reactivity of unpaired Fe-responsive and non-responsive nucleotides. Bars show the proportions in reactivity categories 0–4; unmeasured positions (category 5) were excluded. Categories 0–1 were classed as low and 2–4 as high reactivity. In 25S rRNA, high reactivity occurred at 1 of 41 Fe-responsive positions (2.4%) versus 249 of 1,256 non-responsive positions (19.8%; Fisher’s exact *P* = 0.0022). In 18S rRNA, it occurred at 5 of 16 (31.2%) versus 150 of 626 (24.0%; *P* = 0.554).

We next asked whether Fe-responsive positions share local structural features by classifying their secondary-structure contexts using published yeast 18S and 25S rRNA models (Sweeney et al. 2021). In both rRNAs, Fe-responsive cleavage positions were enriched within unpaired RNA elements (Fig. 6C), an association that remained significant in sequence-group-preserving permutation analysis (Fig. S13A). Among individual structural elements, internal loops in 25S rRNA showed significant enrichment (Fig. S13B). Nucleotides flanking the cleaved bonds participated in noncanonical base pairs more often than expected, while canonical or wobble pairs were significantly depleted at the downstream nucleotide (Fig. 6D). The enrichment of noncanonical base pairing remained significant after accounting for sequence clustering (Fig. S13C, Extended Supplementary Results ESR6).

Because unpaired nucleotides are not necessarily conformationally flexible, we further examined their properties using published high-throughput SHAPE (hSHAPE) reactivities of yeast ribosomes (Leshin et al. 2011). Unexpectedly, among unpaired nucleotides in 25S rRNA, only 1 of 41 Fe-responsive positions showed high hSHAPE reactivity, compared with approximately one in five non-responsive positions (Fig. 6E). This depletion persisted in separate analyses accounting for secondary-structure context and sequence clustering (Extended Supplementary Results ESR6). Unpaired Fe-responsive positions overlapping the primary-sequence intervals of SAN regions likewise exhibited predominantly low hSHAPE reactivity, a pattern observed among regions assigned to six spatial clusters (Fig. S13D). In contrast, no comparable depletion was observed in 18S rRNA (Fig. 6E), although only 16 unpaired Fe-responsive 18S positions were measurable.

Thus, although Fe-responsive cleavage positions are enriched in unpaired RNA elements, those in 25S rRNA are unexpectedly depleted of highly hSHAPE-reactive nucleotides. Because hSHAPE reactivity is sensitive to local nucleotide conformation and backbone dynamics, this finding is consistent with the possibility that many cleavage-susceptible regions of 25S are conformationally constrained despite lacking conventional secondary-structure base pairing.

### (8) Fe-responsive rRNA positions exhibit preferential proximity to modeled Mg²⁺ ions

Divalent metal ions play a central role in stabilizing rRNA tertiary architecture (Klein et al. 2004; Zheng et al. 2015; Leonarski et al. 2025). Such stabilization may constrain local RNA conformations even within unpaired structural elements. Given the nonrandom spatial connectivity of Fe-responsive positions (Fig. 6B) and their distinct secondary-structure and hSHAPE characteristics (Fig. 6C-E), we asked whether Fe-responsive positions are preferentially located near Mg²⁺ ions modeled in the ribosome.

Using the *S. cerevisiae* 80S ribosome structure (PDB 4V88), we calculated the minimum distance between the sugar–phosphate backbone of each structurally-mapped Fe-responsive nucleotide (corresponding to the mapped 3′ terminus) and its nearest modeled Mg²⁺ ion. Using a proximity threshold of 5 Å, we found that Fe-responsive positions were significantly enriched near modeled Mg²⁺ ions relative to randomizations matched for rRNA species and local RNA packing (Fig. 7A). The Fe-responsive positions exhibited shorter distances to the nearest Mg²⁺ ion compared to a matched reference population even without a pre-set distance cutoff (Fig. 7B). When the two rRNAs were analyzed separately (Fig. 7C), Mg²⁺ proximity was significantly higher among Fe-responsive positions in 25S rRNA (68% versus 54% expected; *P* = 0.0044) but not in 18S rRNA (30% versus 27% expected). The pooled enrichment in Mg²⁺ proximity under this distance definition thus arises primarily from 25S rRNA, although a formal interaction test did not establish a significant difference between the two rRNAs (*P* = 0.257; Fig. 7C). When distances were measured from the immediately downstream nucleotides, Mg²⁺ proximity enrichment was observed in both rRNAs (Extended Supplementary Results ESR7).

**Figure 7.**
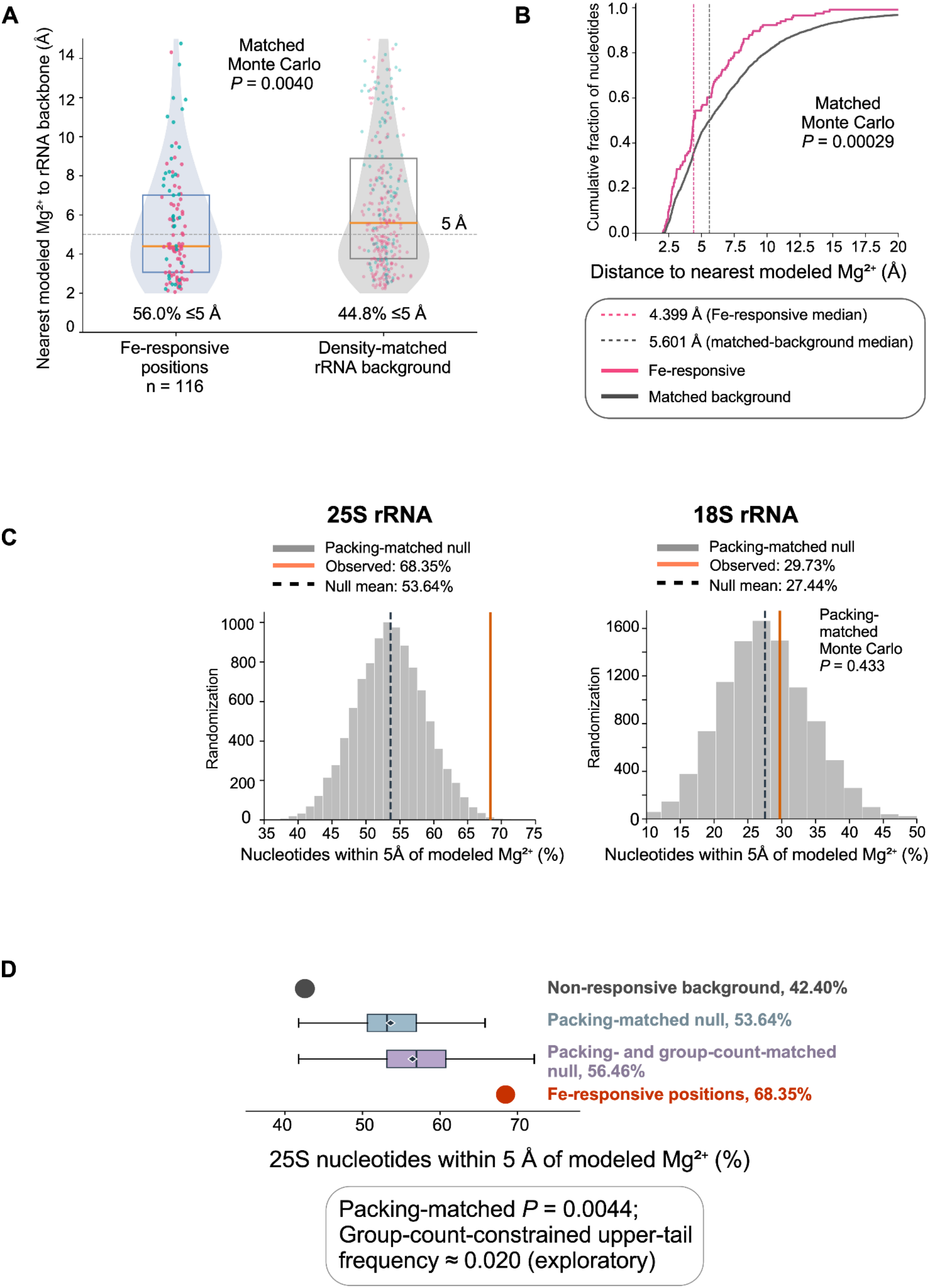
Fe-responsive rRNA positions exhibit preferential proximity to modeled Mg²⁺ ions. **(A)** Minimum distance between the sugar–phosphate backbone of nucleotide *n*, corresponding to the mapped 3′ terminus, and the nearest Mg²⁺ ion modeled in PDB 4V88, for the 116 structurally mapped Fe-responsive positions and an rRNA-species- and packing-matched reference population. Violin plots show the distance distributions; points mark individual nucleotides and internal boxplots summarize each distribution. The dashed line indicates the 5 Å proximity threshold. Statistical significance was assessed by sampling with replacement from matched non-responsive positions (10,000 Monte Carlo randomizations). Individual Mg²⁺ distance measurements for Fe-responsive positions are provided in Table S7 (“All 117”). **(B)** Cumulative distributions of distances to the nearest modeled Mg²⁺ ion for Fe-responsive positions (pink) and the packing-matched reference population (gray). Dashed vertical lines indicate median distances of 4.399 Å and 5.601 Å, respectively. The maximum positive separation between the observed and weighted reference cumulative distance distributions was evaluated using a packing-matched Monte Carlo test (100,000 randomizations without replacement from matched non-responsive positions; *P* = 0.00029), providing a cutoff-independent assessment of Mg²⁺ proximity. **(C)** Mg²⁺ proximity enrichment in 25S and 18S rRNAs. Histograms show the null distributions obtained from 10,000 randomizations without replacement from structurally eligible positions, matched for local RNA packing within each rRNA; dashed lines indicate the null means; orange lines indicate the observed percentages. In 25S rRNA, 54 of 79 mapped Fe-responsive positions (68.35%) were within 5 Å of a modeled Mg²⁺ ion, versus 53.64% expected (Monte Carlo *P* = 0.0044). In 18S rRNA, 11 of 37 positions (29.73%) were Mg²⁺-proximal, versus 27.44% expected (*P* = 0.433). The difference between the two rRNAs could not be statistically established (interaction *P* = 0.257). **(D)** Mg²⁺ proximity among Fe-responsive 25S rRNA positions evaluated using progressively constrained reference populations: packing-matched and those constrained to match local RNA packing and the observed number of connected groups (43; Fig. 6B). Gray and orange circles indicate the non-responsive background and Fe-responsive positions, respectively. Boxes indicate interquartile ranges, central lines mark medians, diamonds indicate means, and whiskers extend to the most extreme values within 1.5 times the interquartile range of the corresponding quartiles. Outliers are not shown. The group-count-constrained estimate is based on correlated Markov chain Monte Carlo (MCMC) samples and serves as a sensitivity analysis rather than an independent permutation test. Supporting analyses, including sensitivity to the choice of nucleotide flanking the cleavage bond for distance measurements, are described in Extended Supplementary Results ESR7.

Since Fe-responsive positions in 25S rRNA also exhibit spatial connectivity, we next explored whether this organizational pattern could account for their preferential proximity to modeled Mg²⁺ ions. We examined Mg²⁺ proximity specifically within 25S rRNA using progressively constrained reference populations. As shown in Fig. 7D, Mg²⁺ proximity of Fe-responsive positions remained higher than expected after accounting for both local RNA packing and the observed number of connected groups. Mg²⁺ proximity also remained associated with Fe-responsiveness in packing-adjusted regression (Extended Supplementary Results ESR7). Furthermore, an exploratory analysis of unpaired 25S nucleotides showed that Mg²⁺ proximity was associated with low hSHAPE reactivity among non-responsive positions and that its association with Fe-responsiveness persisted when hSHAPE reactivity was taken into account (Extended Supplementary Results ESR7). Thus, the preferential Mg²⁺ proximity of Fe-responsive 25S positions cannot be fully explained by local RNA packing or the number of connected groups and is consistent with the local conformational constraints suggested by the exploratory hSHAPE analysis.

Collectively, these analyses indicate that Fe-responsive positions, particularly in 25S rRNA, preferentially occupy environments in proximity to modeled Mg²⁺ ions, beyond what local RNA packing predicts. It is important to note, however, that proximity to a modeled ion does not imply that Fe²⁺ binds at the same site, and ion identities in current ribosome structures are partly inferential (Leonarski et al. 2025; Naleem et al. 2026). For illustration, the positions of modeled Mg²⁺ ions relative to the individually illustrated nucleotides within the cluster-associated structural environments and the two descriptive 18S groups are shown in Figs. S14 and S15.

### (9) Mn²⁺-dependent attenuation indicates variable divalent-cation selectivity at Fe-responsive sites

The preferential proximity of Fe-responsive cleavage sites to modeled Mg²⁺ ions suggested that their susceptibility to Fe-induced oxidative damage might depend on the ability of particular rRNA environments to accommodate alternative divalent cations. Our previous biochemical studies showed that Mn²⁺ can compete with Fenton-active Fe²⁺ at the ES7L region of 25S rRNA (Smethurst et al. 2020). The nucleotide-resolution dataset analysis (Fig. 2A) also indicated an overall reduction in Fe²⁺/ascorbate-induced rRNA cleavage following Mn²⁺ pretreatment, as well as cleavage attenuation within ES7L (Fig. 2F). This led us to investigate whether Fe-responsive sites across the ribosome are uniformly affected by Mn²⁺ pretreatment, or if their responses differ between individual sites.

Using matched Mn²⁺+ Fe²⁺/ascorbate and Fe²⁺/ascorbate (Replicate 2) reactions (Fig. 2A), we calculated a Mn²⁺ attenuation score for the positions classified above as Fe-responsive (Table S7). A positive value, indicating a relative reduction in the cleavage-associated 3′-end signal after Mn²⁺ pretreatment, was observed in 106 of the 117 Fe-responsive positions, including 75 in 25S and 31 in 18S rRNA (Fig. 8A), a significantly higher proportion than among non-responsive positions (Extended Supplementary Results ESR8). Among the 43 connected groups of Fe-responsive 25S positions, 40 exhibited positive group-level attenuation (Fig. 8B). Thus, the ability of Mn²⁺ to attenuate Fe²⁺-associated rRNA damage was common across Fe-responsive positions and their connected structural groups. However, the magnitude of attenuation varied widely among individual sites. For example, multiple positions illustrated in the Cluster 2 environment (U587, G588, G610, A611, A1337) were all strongly attenuated, whereas those illustrated in the Cluster 1 environment (G891, U889 and G2121) exhibited considerably weaker attenuation (Fig. 8A; Table S7). No significant monotonic association was detected between attenuation magnitude and distance to the nearest modeled Mg²⁺ ion (Extended Supplementary Results ESR8).

**Figure 8.**
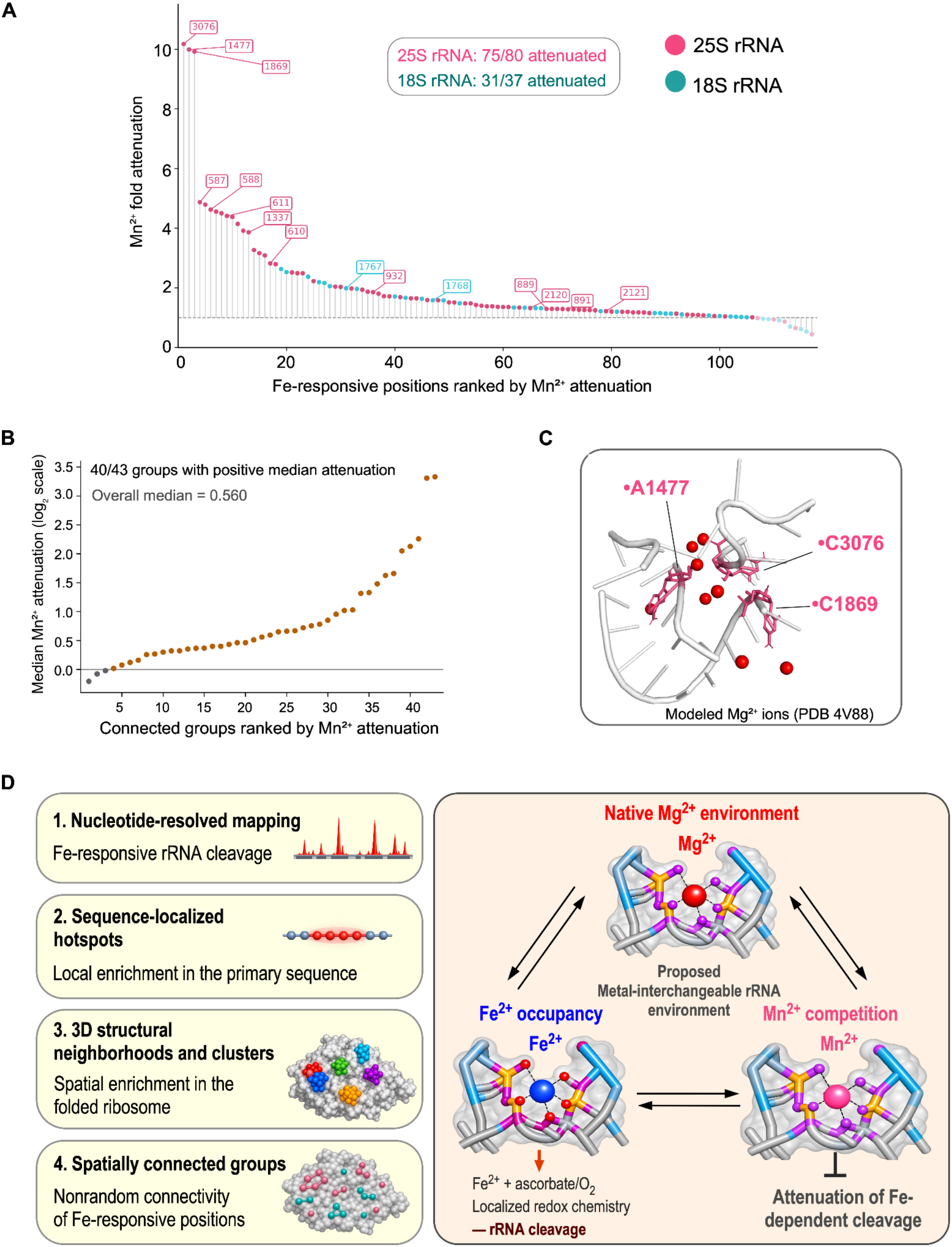
Widespread Mn²⁺ attenuation of Fe-responsive rRNA cleavage and a proposed model of localized metal-dependent oxidative damage. **(A)** Mn²⁺ attenuation at the 117 Fe-responsive positions (Fig. 3C; Table S2), evaluated by comparing the Fe²⁺/ascorbate library from Replicate 2 with the corresponding Mn²⁺-pretreated Fe²⁺/ascorbate library. For each library, nonzero 3′-end counts were log₂-transformed and centered separately within each rRNA. Attenuation scores were calculated by subtracting the centered values obtained with Mn²⁺ pretreatment from those obtained without Mn²⁺ pretreatment and were converted to fold attenuation by exponentiation with base 2 for visualization. Fold attenuation greater than 1 indicates a reduction in normalized cleavage-associated 3′-end abundance after Mn²⁺ pretreatment. Positions are ranked by attenuation magnitude; the dashed horizontal line indicates no relative change (fold attenuation = 1). Selected nucleotides are labeled; attenuation scores for all positions are provided in Table S7 (“All 117”). **(B)** Median Mn²⁺ attenuation in each of the 43 connected groups comprising the 79 structurally mapped Fe-responsive 25S positions (Fig. 6A–B). Attenuation was calculated using the same procedure as in panel A. For each group, the median of the individual nucleotide attenuation scores was calculated on the log₂ scale. Forty groups exhibited positive attenuation (orange), and three exhibited negative attenuation (gray). Each point represents one group, ordered by increasing attenuation; the solid horizontal line marks zero attenuation. **(C)** Structural view of the three most strongly Mn²⁺-attenuated, spatially proximal Fe-responsive positions, A1477, C1869, and C3076, within the structural environment associated with Cluster 7 (Extended Supplementary Results ESR5 and ESR8; Table S7, “Positions discussed”). The three positions, surrounding rRNA, and Mg²⁺ ions (red spheres) are modeled on the *S. cerevisiae* 80S ribosome structure (PDB 4V88). **(D)** Schematic overview of the analytical pipeline (left) and proposed model (right). The successive levels of analysis include nucleotide-resolved detection of cleavage-associated 3′ ends, sequence hotspots, structural neighborhoods, and spatial clustering in the ribosome, as well as the independent analysis of spatial connectivity among Fe-responsive positions. The right panel illustrates a model in which Mg²⁺, Fe²⁺, and Mn²⁺ compete for a binding pocket in rRNA. Binding of redox-active Fe²⁺ can generate radicals that damage neighboring nucleotides and cause strand cleavage. The depicted ion configurations are conceptual and do not imply identical coordination sites.

Strikingly, the three positions most strongly attenuated by Mn²⁺, C3076, A1477, and C1869 (Fig. 8A), converge within the same structural environment associated with Cluster 7, forming a compact pocket in which several Mg²⁺ ions have been modeled (Fig. 8C). These positions lie at an interdomain rRNA junction near ribosomal protein eL31, within the broader structural environment of the polypeptide exit tunnel (Extended Supplementary Results ESR5; Fig. S12). The pronounced effect of Mn²⁺ on divalent metal ion exchange properties thus identifies this site as a potential candidate for native Mn²⁺ interaction and warrants further investigation into its metal ion selectivity and the consequences of Fe-mediated oxidative damage on this functionally important ribosomal region.

Collectively, these data support a model in which the fundamental requirement for Mg²⁺ to stabilize local structural elements within the ribosome’s three-dimensional architecture allows certain RNA regions to accommodate alternative divalent cations when they are available (Fig. 8D). When Fe²⁺ availability increases, such environments become sites of localized Fe-mediated oxidative cleavage. The widespread attenuation by Mn²⁺, which cannot support Fenton-type chemistry, is consistent with broad interchangeability of divalent cations at these sites. At the same time, the variability in Mn²⁺-dependent attenuation raises the possibility that local RNA geometry may also permit fine discrimination between cations with similar coordination geometry and ionic radii, such as Mn²⁺ and Fe²⁺ at some sites.

## DISCUSSION

In this study, we combined nucleotide-resolved 3′-end profiling with sequence-neighborhood analysis, structure-aware neighborhood averaging, and spatial clustering (Fig. 8D, left) to show that Fe-mediated rRNA cleavage is site-selective, reproducible, and linked to the ribosome’s three-dimensional architecture rather than distributed as uniform degradation. Fe-responsive positions exhibit nonrandom spatial connectivity in both major rRNAs, are enriched within unpaired elements that are nevertheless depleted of high hSHAPE reactivity in 25S rRNA, and lie preferentially close to modeled Mg²⁺ ions in 25S rRNA. Together with the widespread attenuation of cleavage following Mn²⁺ pretreatment, these observations support a model in which the local divalent-cation environments that can accommodate Mg²⁺, Fe²⁺, and Mn²⁺ interchangeably are prone to localized oxidative cleavage when redox-active Fe²⁺ occupies these environments (Fig. 8D, right). Importantly, neither the structural nor the Mn²⁺ association was universal, indicating that interchangeability is a property of a subset, rather than all, ribosomal divalent-cation environments.

### A structure-aware framework for interpreting site-specific radical damage

The analytical pipeline described here utilizes profiling of RNA strand breaks, a form of oxidative damage, to investigate the local structural environments where such damage occurs and to map its higher-order spatial organization within ribosomes. Here, the ribosome’s structure serves as the foundational coordinate system through which a non-uniform damage signal is interpreted. We employ the controlled *in vitro* conditions of redox cycling of Fe²⁺ bound to yeast ribosomes (Zinskie et al. 2018; Smethurst et al. 2020) to identify the distribution of Fe-mediated oxidative rRNA cleavage sites across the ribosome, and probe the ability of the identified local environments to accommodate different transition-metal ions.

The two spatial approaches described here address complementary aspects of damage in structured rRNA caused by localized chemistry. SAN analysis integrates cleavage-associated signals across structural neighborhoods, with subsequent HDBSCAN clustering assessing their broader structural topography on the ribosome (Fig. 4). This provides a means of discovering whether remote rRNA sequence regions converge within shared damage zones without prior functional annotation. Clusters 1 and 4 illustrate the value of this approach, uniting positions separated by >1,000 nucleotides in the primary sequence within a common structural environment (Fig. 5A, C; Fig. S6, S7B). Other Fe-responsive clusters include regions involved in intersubunit communication, long-range rRNA tertiary interactions, ribosome assembly, and interactions with ribosomal proteins (Extended Supplementary Results ESR5), connecting Fe-induced damage with structurally and functionally important regions of the ribosome.

In comparison, connectivity analysis (Fig. 6) uses statistical inference tools to assess the spatial organization of individual Fe-responsive positions without averaging or merging signals across their structural surroundings or relying on previously defined clusters. This approach independently shows that Fe-responsive positions exhibit nonrandom spatial connectivity in both major rRNAs, beyond what local RNA packing predicts (Fig. 6B). The selectivity observed in the analyses of both structural properties (Fig. 6C-E, S13) and Mn²⁺ attenuation of Fe-dependent rRNA cleavages (Fig. 8A, C) provides further insights into the environments capable of divalent-cation interchangeability that render them susceptible to Fe-associated oxidative damage.

### End chemistry of Fe-mediated RNA strand scission

Oxidative reactions with nucleic acids are known to generate a wide range of nucleobase and sugar derivatives (Cadet et al. 2017; Küpfer and Leumann 2014). In this study, we focused on a distinct lesion type, oxidatively induced strand breaks in RNA. The addition of an iron-specific chelator (DFO) to our *in vitro* reactions completely abrogated the formation of the strand breaks (Fig. 2A, 3E), consistent with the mechanism depending on an iron-mediated process. The increased recovery of the 3′ ends after PNK treatment (Fig. 2A, D, E) indicates that the products generated through iron-driven reactions tend to retain 3′-phosphate or 2′,3′-cyclic phosphate termini, prompting questions about the mechanism of this cleavage. In DNA, strand scission by oxidizing radicals is thought to begin with hydrogen abstraction from the deoxyribose ring, followed by molecular rearrangements and culminating in a variety of end products (Pogozelski and Tullius 1998). RNA offers an additional route through the 2′-OH group: using model substrates, Küpfer and Leumann showed that strand breaks at abasic sites in RNA form predominantly through the RNA-specific 2′,3′-cyclic phosphate pathway, with a smaller contribution from the β,δ-elimination mechanism that occurs more frequently in DNA (Küpfer and Leumann 2007). Given these observations, we speculate that oxidative radical attack on a nucleobase could plausibly precede RNA sugar-phosphate backbone scission, initiating a hydrolytic cleavage mechanism analogous to that observed at abasic sites. Because not every radical attack is expected to culminate in a strand break, additional products of oxidation in rRNA very likely exist within the zones of damage identified through strand-break detection.

Our system employs ascorbate to initiate redox cycling reactions that continuously regenerate reduced iron and H₂O₂, which in turn can lead to the localized generation of hydroxyl radicals (Zinskie et al. 2018). Fenton-like reactions can also yield other oxidizing species, including high-valent Fe(IV) intermediates (Bataineh et al. 2012) and, in the presence of bicarbonate, carbonate radical anions (Fleming and Burrows 2020). In addition, previous studies also demonstrated non-oxidative Fe²⁺-mediated cleavage of nucleic acids via the “in-line” mechanism (Polacek and Barta 1998; Guth-Metzler et al. 2020). While our data cannot attribute strand breaks to a particular reactive species or mechanism, the observed end chemistry has practical implications: any ligation-based method that captures only 3′-OH termini will systematically undercount iron-dependent strand breaks, a limitation addressed here by the paired ±PNK design (Fig. 1A).

### Localized Fe chemistry and native divalent-cation environments

In folded RNA, Mg²⁺ and other cations are essential for neutralizing the densely charged phosphate backbone and bridging distant RNA elements, thereby enabling RNA to adopt its functional three-dimensional conformation (Auffinger et al. 2011; Klein et al. 2004; Zheng et al. 2015). Iron’s ability to occupy sites compatible with magnesium and locally cleave strands through radical chemistry was illustrated in early studies of site-specific Fe²⁺ binding to folded group I intron RNA (Berens et al. 1998). The ribosome, with its intricately structured rRNA, may be particularly susceptible to this type of chemistry. The combination of high-throughput sequencing and structure-aware interpretation of localized radical chemistry enables comprehensive analysis in this complex structural context: even when cleaved residues are separated in the primary sequence, our workflow identifies where they converge within shared three-dimensional spatial neighborhoods (Figs. 4–5, S5–S12).

Our results reveal several features commonly associated with local metal-binding environments that permit iron exchange. Although Fe-responsive cleavage sites are underrepresented in locally helical regions (Fig. 6C), they are not concentrated in flexible or exposed regions. Indeed, the consistently low hSHAPE reactivity of Fe-responsive positions in 25S rRNA (Fig. 6E) suggests that ferrous iron binding may favor conformationally constrained environments, which are normally stabilized by tertiary RNA interactions, ribosomal proteins, or Mg²⁺ ions. Consistent with this interpretation, Fe-responsive positions lie significantly closer to modeled Mg²⁺ ions at the sugar-phosphate backbone than do structurally comparable nonresponsive positions. This association persists in 25S rRNA after accounting for local RNA packing and the observed number of spatially connected groups (Fig. 7A–D).

The similar ionic radii and shared preference for octahedral coordination among Mg²⁺, Fe²⁺, and Mn²⁺ (Dudev and Lim 2014) provide a chemical basis for competition among these ions for the same binding sites in biomolecules. Studies of metalloproteins, however, offer ample evidence that even subtle changes in binding-site structure can alter metal utilization and activity (Barwinska-Sendra et al. 2020; Smethurst and Shcherbik 2021). Our data show highly nonuniform patterns of Fe-responsive cleavage across the rRNA (Fig. 3E, 4B), indicating substantial variation in the metal selectivity of local rRNA environments. Likewise, our analysis of Mn²⁺-mediated attenuation (Fig. 8A–C) reveals substantial variation, which would not be expected if all ribosomal Mg²⁺ environments were equally permissive to metal exchange. Furthermore, the existence of a small subset of Fe-responsive positions that are neither attenuated by Mn²⁺ nor proximal to Mg²⁺ raises the possibility of yet another mode of interaction that may not even require displacement of an existing ion. Precise localization and characterization of individual metal-binding sites in rRNA will be an important next step toward elucidating the structural determinants of their capacity to accommodate alternative ions.

### Iron coordination by rRNA: adventitious or functional binding?

The concept of Fe²⁺ interaction with the ribosome through competition with Mg²⁺ is supported by an evolutionary argument: in primordial anoxic environments, Fe²⁺ was abundant and may have served as an ancestral rRNA cofactor, before being replaced by redox-inert Mg²⁺ during the Great Oxidation Event (Athavale et al. 2012; Okafor et al. 2017). Consistent with this hypothesis, Fe²⁺ and Mn²⁺ can still substitute for Mg²⁺ in rRNA folding and support translation *in vitro* (Bray et al. 2018). Accordingly, some Fe-responsive neighborhoods identified in this study may represent sites at which this ancestral metal ion interchangeability has been retained.

While Mg²⁺-binding elements are ubiquitous in the ribosome (Klein et al. 2004; Holvec et al. 2024; Leonarski et al. 2025), the observed variation in their capacity to accommodate alternative ions raises the question of whether these differences reflect incidental features of rRNA architecture or, in some cases, selective pressure. For example, functionally critical regions of the ribosome may have evolved to limit adventitious binding by redox-active metals such as iron, thereby minimizing oxidative damage to these regions. Another intriguing possibility is that some sites may present coordination geometries that, conversely, favor interactions with metals other than Mg²⁺. As such, the unusually strong suppression of the Fe²⁺-responsive signal in Cluster 7 by Mn²⁺ (Fig. 8A, C) makes this cluster a plausible candidate for a structural pocket specifically tuned for manganese binding.

Another interesting precedent is suggested by the recently discovered interaction between ES7L (Fig. 5B, S7A) and Mak16, a yeast 60S subunit assembly factor that harbors a [4Fe-4S] cluster in its N-terminal domain (Duppe et al. 2025). Notably, mutations affecting only three of the four cysteines coordinating Mak16’s [4Fe-4S] cluster were observed to cause significant growth defect, consistent with the cluster configuration in which one iron atom remains available for ligand interaction (Mulliez et al. 2017; Vallières et al. 2024). The iron-binding pocket in ES7L could therefore interact with Mak16’s iron-sulfur cluster, helping anchor Mak16’s N-terminal domain during ribosome assembly. At the same time, this may create a liability in mature ribosomes, contributing to the frequent baseline cleavage observed at this location and the prominent damage hotspot in the *in vitro* reactions (Fig. 2B–G, 3C, 5B).

### Limitations and future perspectives

The analytical and computational workflow presented in this study provides a capability to evaluate and interpret RNA damage and modification patterns that propagate from a specific site within an RNA structure. This differentiates it from previous methodologies that examine RNA exposed to reactive chemicals in the liquid phase, where solvent accessibility is the primary determinant governing modification intensity along polynucleotide chains, as exemplified by classical hydroxyl radical footprinting (Tullius and Dombroski 1986; Latham and Cech 1989).

Several limitations of our current molecular biology workflow should be noted. Some 3′ terminal positions resulting from strand breaks in RNA may be underrepresented in sequencing libraries if they also carry chemical modifications that make them refractory to ligation. In addition, some strand breaks may be missed if they occur close to the native 5′ ends of rRNAs, due to the depletion of short fragments during sequencing library preparation. Furthermore, the structural analysis presented here relies on a single static model (Ben-Shem et al. 2011), which does not capture the dynamics of conformational states during translation. The identity of the modeled divalent cations is also partly inferential; even in a 1.55 Å bacterial ribosome structure, a substantial number of modeled Mg²⁺ ions were found to have incomplete coordination shells or to correspond to monovalent ions (Leonarski et al. 2025; Naleem et al. 2026).

Looking forward, the structural geography of Fe-responsive cleavage defined here *in vitro* should provide a reference map for exploring the impact of oxidative and metal dyshomeostasis on ribosome damage in cellular models. We anticipate that the analytical tools described here may also be useful in other applications, such as mapping other types of environmentally induced modifications onto complex RNA structures. In addition, they may find utility in experiments employing radical-generating probes placed at specific locations within RNA molecules to generate conformationally sensitive readouts.

## Supporting information

Extended Supplementary Results

## Acknowledgements

This work was supported in part by grants from the National Institutes of Health R01GM114308 (to N.S.) and R21CA293416 (to D.G.P.). K.V.I. was supported by the Rowan-Virtua School of Translational Biomedical Engineering & Sciences. A.K. and S.P. were supported by the Summer Medical Research Fellowship Program of the Rowan-Virtua School of Osteopathic Medicine.

