## Extended Supplementary Results for "Structure-informed profiling of strand breaks in rRNA reveals the ribosome’s vulnerabilities to iron-mediated oxidative damage"

#### [ESR 1] Reproducibility of rRNA 3′-end profiles in replicate $Fe^{2+}$/ascorbate reactions

***(Fig. S1)***

To assess the reproducibility of the overall nucleotide-resolution 3'-end abundance profiles, we compared the $Fe^{2+}$/ascorbate-treated +PNK libraries from the two replicates, which used separate aliquots of the same ribosome preparation. CLR-transformed 3'-end abundance showed strong concordance across the 5,219 analyzed rRNA positions (Pearson $r = 0.911$; Fig. S1A). Similarly, strong concordance was observed between the corresponding −PNK libraries (Pearson $r = 0.922$; Fig. S1B).

Because this analysis encompasses the entire 3′-end abundance profile, including constitutive termini present in untreated ribosomes, the observed concordance does not necessarily reflect the reproducibility of Fe-dependent enrichment. We therefore examined the overlap between the populations of Fe-responsive positions identified in the two replicates. Applying the same selection criteria separately to the two +PNK replicates identified 117 and 100 Fe-responsive positions, respectively, of which 84 were shared (Fig. S1C). Thus, 71.8% of the positions identified in the first experiment met the same selection criteria in the second replicate. Notably, all 117 positions selected in the first replicate exhibited Fe-dependent enrichment ($\Delta CLR > 0$) in the second replicate, even when they did not meet the formal selection criteria.

Two features of the experimental design limit these comparisons. First, both treatment-versus-untreated comparisons used the same untreated reference. Consequently, position-specific variation and measurement error in the shared untreated 3′-end abundance profile may contribute to the observed agreement between the selected populations. Second, both replicates used aliquots from a single ribosome preparation. Thus, the comparison assesses reproducibility between separately performed reactions and library preparations rather than variation between independently purified ribosome preparations or biological replicates.

#### [ESR 2] Sequence characteristics and distribution of Fe-responsive cleavage sites

***(Fig. 3D, S2A)***

The nucleotide identities at the 3’ terminus ($n$) and the immediately downstream position ($n+1$) of the 117 Fe-responsive positions were compared with the expected nucleotide composition at the corresponding flanks of internal phosphodiester bonds in 18S and 25S rRNAs, weighted by rRNA species. No significant global deviation from the expected composition was detected for $n$

(100,000 stratified permutations, $P = 0.459$) or $n+1$ ($P = 0.183$). The only nominally significant deviation, an excess of C at $n+1$ (32 observed versus 22.8 expected; 27.4% versus 19.5%; unadjusted $P = 0.033$), did not remain significant after Holm correction for multiple comparisons ($P = 0.266$).

**Consecutive Fe-responsive positions (Fig. S2A).** The 117 Fe-responsive positions (Table S2) contained 26 adjacent pairs, distributed among 21 runs of two to four consecutive positions (17 runs of two, three runs of three, and one run of four, at 25S positions 608–611). Randomly relocating the same number of positions within each rRNA gave a mean of 2.6 adjacent pairs (3.6 when relocation was restricted to positions that met the abundance criteria in both libraries); none of 20,000 randomizations reached the observed number (empirical $P < 0.0001$). Adjacent Fe-responsive positions are therefore far more frequent than expected from the density of selected positions alone, consistent with Fe-dependent cleavage affecting short stretches of neighboring phosphodiester bonds.

#### [ESR 3] Choice of the SAN distance cutoff and robustness of spatial clustering

***(Fig. S4A)***

Because the composition of a three-dimensional structural neighborhood depends on the distance cutoff used to define neighboring residues, we first evaluated several minimum atom-to-atom cutoffs: 2.5, 5, 7.5, and 10 Å (Fig. S4A). We operationally selected positions exhibiting greater than fivefold SAN enrichment for subsequent spatial clustering. Consecutive selected positions were combined into SAN regions for reporting. The number of regions ranged from 31 to 44 across cutoffs, while the total sequence they encompassed was relatively stable, at 91–102 nt. Increasing the cutoff progressively reduced the maximum observed enrichment, from 24.0-fold at 2.5 Å to 10.9-fold at 10 Å, as expected when larger neighborhoods average over more residues.

We selected 5 Å as an intermediate scale that includes physically adjacent residues while avoiding the broader averaging of larger cutoffs. At 5 Å, the SAN analysis identified 97 positions distributed across 44 regions, with a maximum enrichment of approximately 17.9-fold, and this representation was carried forward for subsequent analyses.

Independent computational validation using the original nucleotide-center coordinates reproduced the original HDBSCAN cluster assignments exactly for all four SAN cutoffs and both sequence-based region datasets (adjusted Rand index = 1.000, with identical assignments of unclustered positions). To assess the sensitivity of spatial clustering to HDBSCAN parameter selection, we evaluated 20 combinations of minimum cluster size (4–7) and minimum samples (3–7). These configurations yielded six to eight clusters, with adjusted Rand indices ranging from 0.897 to 1.000 relative to the original cluster assignments. Notably, at the original effective minimum samples value of five, varying the minimum cluster size from four to seven reproduced the original seven-cluster partition exactly.

Cluster-specific comparisons revealed differences in stability. Five of the seven original clusters (Clusters 1–4 and 6) exhibited minimum Jaccard similarities of at least 0.90 across all tested configurations. Cluster 5 retained at least 90% of its original members within its best-matching cluster, whereas Cluster 7 exhibited greater sensitivity to parameter selection, with six of its eight original members becoming unassigned at a minimum sample value of seven. Thus, the overall spatial organization of SAN-selected positions was relatively robust to the tested parameter changes, although individual cluster boundaries and membership were parameter-dependent. These differences did not affect the identification of the underlying SAN-selected positions or regions.

#### [ESR 4] Comparison of cleavage patterns identified by single-position, sequence-window and SAN analyses

***(Fig. 4A, Fig. S4B; Table S5)***

Of the 44 regions identified by SAN analysis, 18 overlapped in sequence with 15 of the 20 sequence hotspots. The remaining 26 regions did not intersect any hotspot (Table S5). Five of these 26 regions (25S rRNA regions 405, 1148, 1336–1337, 1931–1933, and 3075–3076) each contained one formally selected Fe-responsive position, whereas the other 21 contained none. Overall, 16 of the 44 regions contained at least one of the 117 Fe-responsive positions, and 24 of the 97 SAN-selected positions were themselves formally Fe-responsive. Thus, 21 of the 44 SAN regions (47.7%) overlapped with neither a sequence hotspot nor a formally selected Fe-responsive position. Overlap here means sharing at least one nucleotide coordinate in the same rRNA, and it does not capture spatial proximity between distinct sequence intervals, which is what the SAN analysis adds.

Two examples illustrate the range of outcomes (Fig. S4B). In the 25S rRNA 395–405 region (three SAN regions: 396–398, 400–402, and 405), all three analyses converged. Strong single-nucleotide enrichment was accompanied by sustained enrichment in the five-nucleotide window, and the 5 Å SAN profile exceeded the threshold across several positions within the same interval. In contrast, the 25S rRNA 503–505 region was identified by SAN analysis, but both the single-nucleotide and sequence-window profiles showed no Fe-dependent enrichment and therefore did not identify this interval. The elevated SAN scores reflect enrichment of cleavage-associated signals within the surrounding three-dimensional neighborhoods. Thus, a high SAN score at a given nucleotide position does not necessarily imply that the nucleotide itself is cleaved.

### [ESR 5] Supplementary Structural Atlas

#### Table 1. Structural and functional environments associated with spatial clusters of Fe-associated damage and descriptive 18S groups in the *S. cerevisiae* 80S ribosome

| Cluster / structural group | Subunit | HDBSCAN-assigned positions (n) | Positions selected for structural interpretation (n) | Illustrated nucleotide positions | Key structural and functional elements | Figure(s) |
| --- | --- | --- | --- | --- | --- | --- |
| **Cluster 1** | 60S | 21 | 15 | 25S: G867, G869, U871, A888, U889, G891, C893, U898; A1933; A2120, G2121, U2129, C2132, U2133, G2134 | H33–H35 (domain II) and H62–H64 (domain IV); modification-rich domain-II region and Spb4-remodeled 60S-assembly environment | Fig. 5A; Fig. S6, Fig. S14 |
| **Cluster 2** | 60S | 19 | 6 | 25S: U587, G588, G609, G610, A611, A1337 | ES7L central junction and conserved signature fold within a broader spatial cluster; previously established Fe-dependent cleavage benchmark | Fig. 5B; Fig. S7A, Fig. S14 |
| **Cluster 3** | 60S | 12 | 12 | 25S: G993, G999, A1047, G1117, G1127, A1133, G1148, G1149, G1171, A1195, C1196, A1197 | H37–H39/A-site-finger region; B1a intersubunit bridge; neighboring 25S–5S rRNA interface | Fig. S8; Fig. S9, Fig. S14 |
| **Cluster 4** | 60S | 12 | 5 | 25S: A397, A398, A402, U405, U1415 | H24/exit-tunnel vestibule; RAC (Zuo1) docking environment; nearby uL4/uL22/uL24 proteins | Fig. 5C; Fig. S7B, Fig. S15 |

| | | | | | | |
|---|---|---|---|---|---|---|
| **Cluster 5** | 60S | 10 | 11 | 25S: A876, U879, G880, G1447, A1449, G1450, C1451, A1452, C2346, U2347, C2389 | Conserved U879–A2357 tertiary pairing with A1446 base-triple interaction; exit-tunnel-associated elements and H61/uL3 environment | Fig. S10, Fig. S15 |
| **Cluster 6** | 60S | 9 | 6 | 25S: G805, A807, U932, A933, G1429, U1430 | Gm805/Am807 modification sites; H46–H47 region; exit-tunnel/GET-factor interaction surface | Fig. S11, Fig. S15 |
| **Cluster 7** | 60S | 8 | 3 | 25S: A1477, C1869, C3076 | H47 root (domain III) and H96 (domain VI); eL31-associated interdomain junction | Fig. 8C;<br>Fig. S12, Fig. S15 |
| **18S**<br>**group 1** | 40S | — | 4 | 18S: G1281, U1282, U1283, G1622 | H34 and sequence-distant G1622; near $ac^4C1280$ and the decoding-facing region | Fig. S5, Fig. S14 |
| **18S**<br>**group 2** | 40S | — | 3 | 18S: A1763, G1767, G1768 | 3′ minor domain near the H44–H45 junction and decoding/intersubunit-bridge B2a environment | Fig. S5, Fig. S14 |

***Notes.*** *Illustrated position counts and identities refer to individually highlighted or labeled nucleotides selected for structural interpretation and do not necessarily coincide with formal HDBSCAN cluster membership. Formal cluster member counts refer to SAN-selected positions assigned to each cluster by HDBSCAN. Of the positions selected for structural interpretation, 8/15, 6/6, 2/12, 5/5, 2/11, 2/6, and 2/3 were formal HDBSCAN members of their respective spatial clusters (Clusters 1–7, respectively). Nucleotide identities are given in mature-rRNA numbering. Clusters 1–7 are HDBSCAN-defined 60S spatial clusters; the two 18S groups are descriptive, not HDBSCAN-defined. Individual enrichment values, SAN scores, residue-level computational assignments, and cross-cluster proximity annotations are provided in Table S6 (“Expanded inventory”). SAN region assignments are provided in Table S4.*

*The formal HDBSCAN membership of Cluster 4 includes two 5.8S rRNA nucleotides (positions 11–12), although no individual 5.8S rRNA position met the formal single-position selection criteria. These positions contribute to the SAN-selected population through cleavage-associated signals in their structural neighborhoods.*

**Relationship between computational selection and structural representation.**

The structural views presented in Fig. 5 and Figs. S5–S12 illustrate selected individual cleavage signals within and around the computationally identified spatial clusters. The illustrated positions are distinct from the complete population of SAN-selected nucleotides used for HDBSCAN clustering. Of the 91 nucleotides assigned to the seven spatial clusters, 27 exhibited individual Fe-dependent enrichment of at least fivefold, and all 27 are represented in the structural illustrations. The illustrations also include individually Fe-responsive positions outside the formal clusters and nucleotides providing structural context.

To further characterize the relationship between individual cleavage signals and computational cluster composition, we identified positions exhibiting individual enrichment of at least fivefold that either belonged to a formal HDBSCAN cluster or were located within 5 Å (minimum atom-to-atom distance) of at least one cluster member. This analysis identified 47 unique positions, including 27 formal cluster members and 20 additional structurally associated positions. Of these, 43 are individually illustrated. The four remaining positions (25S A608, C948, A1363, and C1364) are structurally associated with Cluster 2 and are documented in Table S6 (“Expanded inventory”). This proximity analysis was performed to characterize the relationship between the computational output and the structural views rather than to define the original selection of illustrated positions.

Several individually illustrated positions exhibit cross-cluster proximity. For example, G1148, a formal member of Cluster 3, is located within 5 Å of A1170, a member of Cluster 2. G1171, which was not selected by SAN analysis, lies within 5 Å of members of both clusters. Similarly, A876 lies within 5 Å of members of Clusters 5 and 7. These relationships illustrate that the broader structural environments associated with different spatial clusters are not necessarily mutually exclusive, even though formal HDBSCAN assignments are discrete.

The complete inventory of individually illustrated positions and their enrichment values is provided in Table S6 (“Illustrated positions”), while the broader computational inventory is provided in Table S6 (“Expanded inventory”). Definitions of the terminology used to distinguish the analytical populations and their structural representations are summarized below.

**Table 2. Terminology and definitions used in sequence-based and structure-aware analyses of Fe-dependent rRNA cleavage**

*The terms below distinguish individual 3′-end enrichment, sequence- and structure-based enrichment, computational cluster membership, and structural visualization.*

| Term | Definition | Usage |
| --- | --- | --- |
| **Fe-responsive position** | One of the 117 positions satisfying individual CLR-scale enrichment ≥5-fold and CLR abundance above the first quartile in both untreated and $Fe^{2+}$/ascorbate-treated libraries. | Formal single-position population (Table S2; Figs. 3, 6–8). |
| **Position with ≥5-fold individual enrichment** | A position exhibiting at least fivefold individual CLR-scale enrichment, irrespective of whether it meets the abundance criteria for formal Fe-responsive selection. | Structural interpretation of individual cleavage signals (Table S6; Fig. 5). |
| **Sequence hotspot** | A contiguous run of window centers with ≥5-fold enrichment of five-nucleotide window-averaged, CLR-transformed 3′-end frequencies. | Sequence-based analysis (Table S3; Fig. 3E). |
| **Structural neighborhood** | For a structurally mapped reference nucleotide, the rRNA residues within 5 Å by minimum atom-to-atom distance, including the reference nucleotide. | Reserved for the structure-aware neighborhood (SAN) calculation (Fig. 4A). |
| **SAN-selected position** | A nucleotide whose SAN score exceeds fivefold neighborhood enrichment; individual nucleotide-level enrichment is not required. | The 97 SAN-selected positions (Tables S4 and S6, “HDBSCAN assignments”). |
| **SAN region** | A contiguous primary-sequence interval of SAN-selected positions. | The 44 SAN regions in Table S4; distinguish regions from individual residues. |
| **Spatial cluster** | A group of SAN-selected nucleotide centers assigned by HDBSCAN. The 5 Å SAN cutoff is not an HDBSCAN distance constraint. | The seven computational clusters (Fig. 4; Table S4 and Table S6, “HDBSCAN assignments”). |
| **Cluster member** | A SAN-selected nucleotide formally assigned to a particular HDBSCAN cluster. | Use only for actual residue-level assignments, not all illustrated positions. |

| | | |
|---|---|---|
| **Cluster-associated structural environment** | The broader structural setting within and around a computational cluster, examined for individual cleavage signals and biological context. | Representative structural interpretation (Fig. 5; Structural Atlas; Table 1). |
| **Illustrated position** | A nucleotide individually highlighted or labeled in a structural illustration, whether or not it is a formal cluster member. | Table S6 (“Illustrated positions”) and structural figure legends. |
| **Contextual residue** | A nucleotide included to aid structural interpretation; it may or may not satisfy formal computational selection criteria. | Table S6 (“Illustrated positions”) and figure legends; do not infer historical selection rationale without evidence. |
| **Cross-cluster proximity** | Association with at least two distinct formal clusters through membership and/or minimum atom-to-atom proximity ≤5 Å to cluster members. | Table S6 (“Expanded inventory”) annotation; does not imply multiple HDBSCAN assignments. |
| **Connected group** | A connected component of structurally mapped Fe-responsive positions, in which directly connected residues have a minimum interatomic distance of ≤5 Å and indirect connections occur through other Fe-responsive positions. Includes singleton positions. Distinct from HDBSCAN spatial clusters. | Spatial connectivity and group-level $Mn^{2+}$ attenuation analyses (Figs. 6B, 7D and 8B; ESR6–ESR8). Distinct from HDBSCAN spatial clusters. |

#### Sensitivity of nucleotide-resolution visualization to data filtering.

To determine whether positive-value filtering during preparation of the lollipop plots affected the representation of individual cleavage-associated signals, we repeated the normalization without excluding positions with zero counts. Within the 25S rRNA normalization interval, the original filtered dataset retained 3,345 of 3,424 positions, corresponding to the exclusion of 79 positions (2.3%). Across the 3,345 shared positions, removal of the filtering step resulted in only minor changes in normalized abundance, with the maximum relative difference across the ten libraries being approximately 0.058%. Importantly, the representative positions G610, G867, A2120 and G2121 were retained in both datasets. Thus, the low-amplitude signals observed at G867 and A2120 in the Cluster 1 structural environment were not attributable to their exclusion during data filtering or to substantial changes in the normalization denominator. These observations further illustrate the distinction between relative nucleotide-level 3′-end abundance and treatment-dependent CLR-scale fold enrichment (Supplementary Methods, Section C6).

#### Cluster 3

An Fe-associated structural environment spanning the A-site finger and the 25S:5S rRNA interface. The structural environment associated with Cluster 3 contains individually Fe-responsive positions from several sequence-separated regions of 25S rRNA (Fig. S8; Table S6, “Illustrated positions”). The illustrated positions span the H37–H39 region, including positions associated with the A-site finger (H38), and extend toward the 25S:5S rRNA interaction interface. G993, G999, and A1047 lie within H38, a prominent domain-II helix that projects above the A-site tRNA-binding region, contacts the A-site tRNA elbow, and forms the B1a intersubunit bridge. Yeast mutational studies have shown that alterations within H38 increase aminoacyl-tRNA affinity and affect A-site drug responses and translational fidelity [1]. The surrounding H37–H39 structural region also contains an unusually dense cluster of pseudouridines whose collective depletion compromises polysome formation and translation [2].

A second group of positions, G1127 and A1133, maps to H39, near a region that undergoes structural remodeling during pre-60S maturation. Brüning et al. demonstrated that the RNA helicase Mak5 promotes remodeling of the H39 region and subsequent recruitment of the ribosomal protein Rpl10/uL16, which is required for late steps of large-subunit maturation [3]. A1133 corresponds to the snR61-guided 2′-O-methylation site Am1133 and shows a relatively low-amplitude but detectable $Fe^{2+}$/ascorbate-responsive 3′-end signal in our nucleotide-resolution profiles (Fig. S9). Thus, this portion of the Cluster 3 environment lies within an rRNA environment implicated in both post-transcriptional modification and ribosome assembly.

The more sequence-distal positions G1148, G1149, G1171, A1195, C1196, and A1197 lie near the mature 25S:5S rRNA interface. Structural analysis of the yeast 80S ribosome has shown that G1148 and G1171 participate in hydrogen-bonding interactions with 5S rRNA loop D, whereas 5S U86 stacks on A1197 [4]. In the present 3′-end profiles, G1148 and G1171 show strongly $Fe^{2+}$/ascorbate-induced cleavage signals, whereas A1197 and neighboring C1196 display lower-amplitude signals (Fig. S9). Although G1148 is a formal member of Cluster 3, G1171 was not selected by SAN analysis. Both exhibit cross-cluster proximity through their spatial association with A1170, a member of Cluster 2. Their close spatial proximity in the 4V88 structural model supports their joint representation within the 25S:5S rRNA interface environment (Table S6, “Illustrated positions”).

Thus, the Cluster 3 environment brings together individually Fe-responsive positions linking the A-site finger and intersubunit communication machinery, the dynamically remodeled H39 region involved in 60S assembly, and the mature 25S:5S rRNA interface. These associations illustrate how the spatial organization of the folded ribosome places cleavage-associated positions from distinct primary-sequence regions near structural elements involved in translation and ribosome maturation.

#### Cluster 5

An Fe-associated structural environment organized around a conserved long-range rRNA tertiary contact. The structural environment associated with Cluster 5 encompasses individually responsive and contextual nucleotide positions from several sequence-separated regions of 25S rRNA within a common three-dimensional neighborhood organized around a conserved long-range tertiary interaction (Fig. S10A; Table S6, “Illustrated positions”). This interaction involves an interdomain base pair between U879 and A2357, which participates in a base–backbone triple with A1446. Its structural and functional importance has been demonstrated experimentally: disruption of the interaction by the A1446G mutation impairs yeast growth and ribosome function [5]. The individually illustrated positions surround the three components of this tertiary contact. A876, U879, and G880 flank the U879 component; G1447, A1449, G1450, C1451, and A1452 lie adjacent to A1446; and C2346 and U2347 map to the H61 region containing A2357. C2389, which lacks an established residue-specific functional annotation, is also included in this structural environment. Notably, A876 exhibits cross-cluster proximity to members of Clusters 5 and 7, whereas U2347, included in the structural illustration, exhibits individual enrichment slightly below the fivefold threshold (Table S6, “Illustrated positions”**)**.

Several positions illustrated in the Cluster 5 environment are associated with post-transcriptional rRNA modifications. A876 corresponds to the snR72-guided 2′-O-methylation site Am876, whereas A1449 and G1450 are the U24-guided sites Am1449 and Gm1450, respectively. Together with Cm1437, the latter modifications form a coordinately modified group positioned near the polypeptide exit-tunnel constriction formed by uL4 and uL22 [6]. U2347 is another modification site, subject to heterogeneous 2′-O-methylation and pseudouridylation, and lies within H61 near an rRNA contact surface for Rpl3/uL3 associated with the aminoacyl-tRNA-binding region [7]. In the present 3′-end profiles, several positions show strongly $Fe^{2+}$/ascorbate-induced cleavage signals, whereas C1451, A1452, U2347, and C2389 display comparatively lower-amplitude responses (Fig. S10B).

Thus, the structural environment associated with Cluster 5 encompasses a conserved tertiary RNA scaffold that brings together elements associated with the polypeptide exit tunnel and the H61/uL3 environment. The concentration of cleavage-associated positions around this interaction suggests that long-range rRNA contacts may contribute to the spatial organization of Fe-dependent damage within the folded ribosome.

#### Cluster 6

A spatial convergence of modification-rich rRNA regions near the polypeptide exit tunnel. The structural environment associated with Cluster 6 encompasses individually Fe-responsive positions from three sequence-separated regions of 25S rRNA within a common three-dimensional neighborhood of the 60S subunit (Fig. S11A; Table S6, “Illustrated positions”**)**. The illustrated positions include G805 and A807, U932 and A933, and the more sequence-distant G1429 and U1430. The nucleotide-resolution 3′-end profiles show prominent $Fe^{2+}$/ascorbate-responsive 3′-end accumulation at U932 and within the G1429–U1430 region, whereas G805 and A[8,9]807 display lower-amplitude but detectable treatment-dependent signals (Fig. S11). These positions illustrate how distinct RNA elements, separated along the primary sequence, converge within the folded ribosome.

Of these illustrated positions, U932 and A933 are formal members of Cluster 6. The consecutive nucleotides G1429 and U1430 were not selected by SAN analysis but are located closer to Cluster 6 than to any other formal HDBSCAN cluster. Their minimum distances to the nearest Cluster 6 member, A933, are 10.73 and 12.55 Å, respectively. Their representation therefore reflects the broader structural environment rather than formal cluster membership (Table S6, “Illustrated positions”).

The G805–A807 region contains two snoRNA-guided 2′-O-methylation sites, Gm805 and Am807, directed by snR39b and snR39/snR59, respectively [8,9]. Modification of these positions is linked to snoRNP dynamics during ribosome biogenesis. The DEAD-box helicase Dbp3 contributes to efficient methylation at both sites, while the RNA helicase Prp43 promotes the release of several modification-guide snoRNPs from preribosomal particles [10,11].

In contrast, G1429 and U1430 lie near the H46–H47 region, immediately upstream of the U24-guided Cm1437, Am1449, and Gm1450 modification sites. These modified nucleotides occupy the polypeptide exit-tunnel environment near the uL4/uL22 constriction, and their coordinated modification is sensitive to Dbp3 and Prp43 function [6]. The H46–H47 region also contributes to a ribosomal surface associated with the GET pathway. Structural studies have shown that Get4 and Get5 interact with the ribosome near the tunnel exit, positioning Sgt2 for the capture of emerging tail-anchored proteins [12].

Thus, the Cluster 6 environment encompasses cleavage-associated positions from distinct rRNA regions associated with snoRNP-dependent modification and maturation, including an element located near the functionally specialized polypeptide exit-tunnel environment. This spatial association further illustrates how RNA elements with different positions along the primary sequence can contribute to a common structural environment susceptible to Fe-mediated damage.

##### Cluster 7

A cross-domain Fe-associated structural environment connecting H47 and H96. Three individually Fe-responsive positions from sequence-distant regions of 25S rRNA are illustrated in the structural environment associated with Cluster 7: A1477, C1869, and C3076 (Fig. S12A; Table S6, “Illustrated positions”). A1477 and C1869 lie near the 5′ and 3′ boundaries of domain III, respectively, within the structural environment of the H47 root region, whereas C3076 maps to H96 in domain VI. Despite their separation in the primary sequence, these positions converge within a compact three-dimensional neighborhood of the folded 60S subunit. A1477 and C3076 are formal members of Cluster 7, whereas C1869 was not selected by SAN analysis.

This spatial arrangement corresponds to an established cross-domain structural connection involving the ribosomal protein Rpl31/eL31. In the mature 60S subunit, eL31 is associated with domain III rRNA and bridges its root-helix region with elements of domain VI. The protein also contributes to the organization of the polypeptide exit-tunnel environment. In yeast, deletion of both Rpl31/eL31 paralogs causes substantial growth and translational-fidelity defects and affects the function of the ribosome-associated chaperone complex RAC [13]. Domain III also participates in structural changes associated with translation. State-resolved SHAPE analysis identified the H47–H59 region as part of an elongation-associated communication network connecting ES7, the peptidyl-transferase center, 5.8S rRNA, and ES27 [14].

In our nucleotide-resolution 3′-end profiles, A1477 and C3076 produce prominent $Fe^{2+}$/ascorbate-responsive 3′-end signals, whereas C1869 displays a weaker but detectable treatment-dependent increase (Fig. S12B). None of these three positions has an established residue-specific functional role.

#### 18S rRNA structural groups

Fe-associated cleavage environments near the decoding center. The Fe-responsive 18S rRNA positions highlighted in the 40S subunit (Fig. S5A) were organized into two descriptive spatial groups (Fig. S5B) associated with structural regions involved in decoding. Unlike the seven 60S spatial clusters, these groups were not defined by HDBSCAN. The grouping was guided by the two 18S sequence hotspots (Table S3) and structural mapping. All five SAN-selected 18S positions identified by the final SAN analysis remained unclustered (Table S4). Table S6 (“Illustrated positions”) provides the individually illustrated positions and their enrichment values.

The first group brings G1281, U1282, and U1283 in helix 34 into spatial proximity with the sequence-distant G1622 (Fig. S5B). The H34 positions lie immediately adjacent to $ac^4C1280$, a conserved modification site within the 3′ major domain whose loss perturbs 40S biogenesis and translational fidelity [15]. H34 contributes to the decoding environment and contains highly conserved nucleotides. In bacterial ribosomes, C1054 projects from H34 and interacts with the wobble position of the A-site tRNA anticodon, while mutations in this region produce decoding-related phenotypes [16]. In the nucleotide-resolution 3′-end profiles, G1281 and G1622 exhibit relatively low-amplitude treatment-dependent signals, whereas U1282 and U1283 show more prominent $Fe^{2+}$/ascorbate-responsive 3′-end accumulation (Fig. S5C).

The second group comprises A1763, G1767, and G1768 in the 3′ minor domain, immediately downstream of the essential H44 decoding-site nucleotides A1755 and A1756 and near the H44–H45 junction (Fig. S5B). The neighboring H44 region contributes to decoding and to intersubunit bridge B2a, and mutations in nearby conserved residues can alter aminoglycoside sensitivity and translational fidelity [17,18]. A1763 shows a comparatively low-amplitude $Fe^{2+}$/ascorbate-responsive 3′-end signal, whereas G1767 and G1768 exhibit stronger treatment-dependent accumulation (Fig. S5C).

Together, these 18S groups illustrate two spatially distinct structural environments susceptible to Fe-mediated cleavage associated with the decoding-facing surface and intersubunit communication machinery of the 40S subunit. Their locations suggest that Fe-dependent cleavage may affect structurally important rRNA environments, although the functional consequences of cleavage at these individual positions remain to be determined.

#### Functional implications of Fe-responsive structural environments

The present study does not directly test the translational consequences of rRNA cleavage, although structural features of the affected regions suggest several hypotheses that can be addressed in future studies. Notably, the Fe-responsive regions include rRNA elements involved in decoding, intersubunit communication, elongation, ribosome maturation, and cotranslational protein biogenesis (Fig. 5; Table 1; Figs. S5-S12; Supplementary Structural Atlas). Four recurring functional themes emerge.

***tRNA selection and intersubunit communication.*** The two 18S spatial groups occupy intersubunit-facing regions near H34 and the H44–H45 junction, whereas Cluster 3 includes H38, the A-site finger, and the neighboring H39/uL16 environment. Perturbations of these regions affect aminoacyl-tRNA interactions, stop-codon recognition, reading-frame maintenance, and other measures of translational fidelity [1,18–20]. Fe-dependent cleavage at these surfaces could therefore alter decoding or tRNA accommodation without completely preventing elongation.

***Coordination at the nascent-chain exit surface.*** Clusters 4 and 6 converge on rRNA environments at the exit-tunnel vestibule, the RAC/Zuo1 anchoring region, and adjacent cotranslational factor-binding surfaces. This region couples synthesis to folding, targeting, and quality control: Ssb preferentially engages nascent proteins prone to inefficient folding and its loss causes widespread aggregation, RAC is required for timely Ssb engagement, and the system also contributes to termination fidelity [21–24]. A lesion within a docking or conformational surface here need not block synthesis. It could instead partially uncouple elongation from the processes that normally accompany it, leaving a ribosome able to synthesize protein but less able to coordinate what happens to the product.

***Long-range conformational communication.*** Several Fe-responsive regions lie within long-range rRNA architecture rather than at functional centers. Cluster 5 surrounds a conserved interdomain tertiary contact, and Cluster 7 links domain III and domain VI elements. SHAPE probing across eight discrete elongation states placed domain III within a network that also includes ES7L, 5.8S rRNA, the peptidyl-transferase center, and ES27 [14]. Thus, the spatially distinct Cluster 7 and the ES7L-centered Cluster 2 fall within the same proposed communication network. Cleavage within such relays could alter the timing or coordination of conformational transitions without disabling a catalytic center directly.

***Relationships to ribosome assembly and degradation.*** Although several Fe-responsive regions undergo extensive remodeling or modification during ribosome assembly, mature ribosomes are normally long-lived. Most oxidative damage is therefore expected to occur after ribosomes have passed assembly checkpoints. Quality-control pathways can remove ribosomes with severe lesions, but functional perturbations do not always trigger turnover [25,26]. If damaged ribosomes persist in the translating pool, Fe-dependent damage could produce ribosomes with altered fidelity, kinetics, or cotranslational interactions.

ES7L provides the clearest precedent for this possibility. Mutations in its conserved central junction yield mature ribosomes that enter the translating polysome pool but induce proteotoxic stress and associate with compartments containing misfolded proteins [27]. Although Fe-mediated strand scission in the ES7L region is not equivalent to nucleotide substitution, ribosomes with cleaved ES7L also cofractionate with intact 60S subunits and repopulate polysomes after a starvation-induced translational block, indicating that they remain translationally competent [28]. Thus, localized oxidative lesions could subtly alter ribosome function without proportionally reducing overall translational capacity.

#### [ESR 6] Spatial connectivity, base pairing and conformational properties of Fe-responsive positions

***(Fig. 6; Fig. S13)***

**Spatial connectivity (Fig. 6A, B).** Connectivity was evaluated for the 116 Fe-responsive positions with available structural coordinates (79 in 25S, 37 in 18S). Two positions were considered directly connected when their minimum interatomic distance was $\leq 5$ Å. Because consecutive nucleotides are always within this distance, adjacent Fe-responsive positions are connected by construction. Connected groups were defined as sets of positions linked directly or through other Fe-responsive positions. The resulting connected groups are thus derived from individual Fe-responsive positions, differing from the HDBSCAN spatial clusters, which are defined from the geometric centers of individual SAN-selected positions identified by SAN analysis.

In 25S rRNA, the 79 positions formed 43 groups, compared with an expected 69.20 under 10,000 packing-matched randomizations (central 95% interval, 63–74; $P = 0.0001$). Randomized sets were matched to the observed Fe-responsive positions by local RNA packing, defined by the number of neighboring rRNA residues within 5 Å. The groups included 25 singletons, and the largest contained 7 positions. In 18S rRNA, the 37 positions formed 28 groups versus an expected 33.60 under the corresponding packing-matched null model (95% interval, 30–36; $P = 0.0034$). The analyses were performed separately for each rRNA, but they were not intended to establish a statistically significant difference in the strength of spatial connectivity between 18S and 25S rRNAs.

Because the packing-matched randomizations did not preserve the primary-sequence organization of Fe-responsive positions, the observed connectivity reflects both sequence-localized associations (Fig. S2A; ESR2) and longer-range spatial associations. Using a gap of more than five nucleotides between successive positions within a connected group to distinguish sequence-separated segments, we found that 11 of the 43 connected groups in 25S rRNA (39 positions) and two of the 28 groups in 18S rRNA (seven positions) connected such segments (Fig. 6A, B). The remaining multi-position groups contained only sequence-nearby positions (seven groups encompassing 15 positions in 25S and three groups encompassing seven positions in 18S). Thus, the observed spatial connectivity organization included connections between sequence-separated rRNA segments in addition to connections between nearby positions along the primary sequence. This descriptive classification does not, however, establish statistically significant connectivity beyond that expected after accounting for primary-sequence organization.

**Secondary structure (Fig. 6C; Fig. S13A, B).** Cleavage bonds were classified according to the secondary-structure environments of their two flanking nucleotides using published yeast 18S and 25S secondary-structure models (RiboVision/R2DT) [29]. Bonds within unpaired elements accounted for 15 of 37 Fe-responsive positions in 18S and 37 of 80 in 25S rRNA, corresponding to 1.56- and 1.57-fold enrichment relative to their respective eligible backgrounds. Conversely, continuous helices were underrepresented (18S, 35.1% versus 47.5%; 25S, 33.8% versus 47.7%). Unpaired-element enrichment was evaluated by relocating sequence groups of Fe-responsive positions within each rRNA while preserving their internal spacing (10,000 randomizations per rRNA). This gave $P = 0.0493$ for 18S and 0.0046 for 25S. Combining the two null distributions by discrete convolution gave 52 of 117 observed versus 33.18 expected (1.57-fold; $P = 0.00094$; Fig. S13A). Among individual classes of unpaired elements, only 25S internal loops remained significantly enriched after Holm correction (2.67-fold; 14 observed versus 5.24 expected; adjusted $P = 0.022$; Fig. S13B).

**Base pairing (FR3D) (Fig. 6D, Fig. S13C).** Of 117 positions, 115 had complete base coordinates for both flanking nucleotides. The distributions of base-pairing categories at both flanks differed from the rRNA-weighted background of 4,909 evaluable bonds (global permutation $P = 0.0091$ upstream, 0.0017 downstream). The other-base-pair category was enriched both upstream (28.7% versus 18.4% expected; Holm-adjusted $P = 0.027$) and downstream (27.8% versus 18.4% expected; Holm-adjusted $P = 0.044$), whereas canonical/wobble pairing was significantly depleted downstream (36.5% versus 52.2% expected; Holm-adjusted $P = 0.0036$). To account for clustering along the sequence, sequence groups were initially defined from all 117 Fe-responsive positions using a maximum gap of five nucleotides between successive positions. After excluding two structurally unevaluable positions, the remaining 115 positions were distributed among 72 sequence groups. These groups were randomly relocated within their respective rRNAs in 5,000 permutations, preserving their internal nucleotide spacing and preventing overlap between relocated positions. Other-base-pair enrichment remained significant upstream (33 observed vs. 21.22 expected, $P = 0.0056$) and downstream (32 observed vs. 21.25 expected, $P = 0.0116$; Fig. S13C).

**hSHAPE reactivity (Fig. 6E, Fig. S13D).** Published hSHAPE categories 0–4 were matched to mature rRNA positions, and category 5 (not measured) and missing values were excluded. Categories 0–1 were classified as low reactivity and categories 2–4 as high reactivity. Pairing status and hSHAPE reactivity were evaluated at nucleotide $n$, corresponding to the last retained nucleotide at the mapped 3′ terminus. Unlike the secondary-structure analysis of cleavage bonds, this analysis considers only nucleotide $n$ and requires an available hSHAPE measurement, resulting in a different population of unpaired Fe-responsive positions (41 in 25S). The depletion of high reactivity among unpaired Fe-responsive 25S positions (1 of 41 versus 249 of 1,256; odds ratio 0.101; two-sided Fisher’s exact test, $P = 0.0022$) was also observed when the non-responsive reference population was restricted to positions eligible for the original 3′-end profiling analysis (1 of 41 versus 247 of 1,234; $P = 0.0022$). The robustness of this depletion was further evaluated using two complementary approaches:

(i) Structure-class stratification. A test stratified by secondary-structure class gave one observed versus 6.98 expected high-reactivity positions (20,000 random selections; one-sided $P = 0.0037$).

(ii) Circular shift. A circular-shift control that preserves sequence spacing among all 80 Fe-responsive 25S positions retained 191 nonzero shifts containing comparable numbers of measured unpaired positions (39–43). These shifted configurations yielded a mean of 7.76 high-reactivity positions versus one observed ($P = 0.016$).

These two sensitivity analyses separately account for secondary-structure context and primary-sequence organization. In 18S rRNA, no depletion was detected (5 of 16 versus 150 of 626; $P = 0.554$), although only 16 unpaired Fe-responsive 18S positions were measurable.

In an exploratory analysis, 24 of the 80 Fe-responsive 25S positions overlapped the primary-sequence intervals of SAN regions assigned to the seven spatial clusters. Among the 11 overlapping positions annotated as unpaired and with available hSHAPE measurements, ten exhibited low reactivity, distributed among regions assigned to six spatial clusters (Fig. S13D). These 11 positions are a subset of the 41 unpaired positions analyzed above and include the single high-reactivity position (A402, Cluster 4). With 1–4 positions per cluster, no cluster-level comparison was possible. The two Fe-responsive positions overlapping SAN intervals assigned to Cluster 7 were both annotated as paired and therefore did not qualify for this analysis. These cluster associations reflect primary-sequence interval overlap rather than direct nucleotide-level HDBSCAN membership.

Together, these analyses indicate that the low hSHAPE reactivity characteristic of unpaired Fe-responsive 25S positions was not restricted to a single cluster-associated structural environment. While reduced hSHAPE reactivity is consistent with local conformational constraints, we note that it does not directly establish RNA rigidity or metal ion binding.

#### [ESR 7] Proximity of Fe-responsive positions to modeled $Mg^{2+}$ ions

***(Fig. 7)***

**Pooled analysis (Fig. 7A, B).** Of the 117 Fe-responsive positions, 116 could be mapped onto PDB 4V88 (79 in 25S, 37 in 18S). Of these, 65 (56.03%) lay within 5 Å of a modeled $Mg^{2+}$ ion, based on the minimum distance between the sugar–phosphate backbone of nucleotide $n$ (corresponding to the mapped 3′ terminus**)** and the nearest modeled ion, versus 44.80% expected under randomizations stratified by rRNA and local packing ($P = 0.0040$). We generated the pooled reference for this threshold-dependent test by sampling with replacement from non-responsive positions matched by rRNA identity and local packing, whereas the rRNA-specific analyses described below used sampling without replacement from structurally eligible positions. Two cutoff-independent statistics, computed from 100,000 randomizations using sampling without replacement from matched non-responsive positions, supported the enrichment. The median nearest-ion distance was 4.399 Å versus a weighted reference median of 5.601 Å ($P = 0.00013$), and the maximum positive separation between the observed and reference cumulative distance distributions gave $P = 0.00029$.

**25S rRNA (Fig. 7C, D).** In 25S rRNA, 54 of 79 Fe-responsive positions (68.35%) were $Mg^{2+}$-proximal. The corresponding figure was 42.39% among 3,022 non-responsive mapped positions and 53.64% under the packing-matched null (central 95% range, 43.04–63.29%; $P = 0.0044$). A logistic regression adjusted for local packing gave an odds ratio for $Mg^{2+}$ proximity of 2.18 (95% CI 1.31–3.61; $P = 0.0027$). A sensitivity analysis using Markov chain Monte Carlo (MCMC) sampling additionally constrained the null samples to reproduce the observed number of connected groups (43) (four chains, 3,200 retained samples). It gave an expected proximal fraction of

56.46%, with 65 of 3,200 samples reaching or exceeding the observed value (tail frequency 0.020; chain-specific range 0.009–0.034). Because these samples are correlated, this frequency is not an independent permutation $P$ value. The constraint also preserves the number of groups but not their full geometry.

**18S rRNA (Fig 7C).** In 18S rRNA, 11 of 37 positions (29.73%) were $Mg^{2+}$-proximal, versus 27.44% expected ($P = 0.433$). The packing-adjusted odds ratio was 1.28 (95% CI 0.60–2.75; $P = 0.523$). Constraining the null to the observed number of connected groups (28) gave an expected fraction of 28.33% (tail frequency 0.49). A formal test of the difference between rRNAs in the association of $Mg^{2+}$ proximity with Fe-responsiveness was not significant (interaction $P = 0.257$).

**Sensitivity to the nucleotide used for $Mg^{2+}$ distance measurements.** Because the mapped 3′ terminus corresponds to nucleotide $n$, whereas the cleaved phosphodiester bond lies between nucleotides $n$ and $n+1$, we examined whether the observed $Mg^{2+}$ proximity enrichment depended on the choice of nucleotide used for distance measurements. The analysis was restricted to positions with evaluable distances for both nucleotides, retaining all 116 Fe-responsive positions and excluding six non-responsive positions. When distances were calculated using the sugar–phosphate backbone of nucleotide $n+1$, while retaining the original Fe-responsive classification and local packing at nucleotide $n$, 80 of the 116 Fe-responsive positions (68.97%) were within 5 Å of a modeled $Mg^{2+}$ ion, compared with 43.14% expected under the packing-matched pooled null (10,000 randomizations; $P = 0.0001$). Enrichment was observed separately in both 25S (62 of 79 positions, 78.48%, versus 51.99% expected; $P = 0.0001$) and 18S rRNA (18 of 37 positions, 48.65%, versus 27.03% expected; $P = 0.0019$). The pooled enrichment was also retained when sampling without replacement from structurally eligible positions using the same reference design as the rRNA-specific analyses (nucleotide $n$, $P = 0.0072$; nucleotide $n+1$, $P = 0.0001$). These results indicate that preferential $Mg^{2+}$ proximity is not restricted to the backbone of the nucleotide carrying the mapped 3′ terminus. The stronger enrichment observed using the downstream nucleotide does not, however, establish preferential targeting of either nucleotide flanking the cleavage bond.

**Joint hSHAPE–$Mg^{2+}$ analysis (exploratory).** For the joint analysis, we restricted the population of measured, unpaired 25S nucleotides to positions with available structural mapping, $Mg^{2+}$ distance, and local-packing information. Compared with the primary hSHAPE analysis (ESR6), this restriction retained all 41 Fe-responsive positions but reduced the nonresponsive population from 1,256 to 1,159 positions. Among 1,159 measured, unpaired, non-responsive 25S positions, high hSHAPE reactivity (categories 2-4) occurred in 71 of 568 $Mg^{2+}$-proximal positions (12.5%) versus 149 of 591 distal positions (25.2%). Adjusted for local packing and secondary-structure class, the odds ratio for high reactivity was 0.65 (95% CI 0.47–0.90; $P = 0.010$). A joint logistic regression model of all 1,200 measured, structurally mapped, unpaired 25S positions (41 Fe-responsive) included $Mg^{2+}$ proximity, high vs. low hSHAPE reactivity, packing, and structure class.

In that model, $Mg^{2+}$ proximity remained associated with Fe-responsiveness (OR 2.32, 95% CI 1.13–4.73; $P = 0.021$). High hSHAPE reactivity was not independently significant (OR 0.17, 95% CI 0.02–1.17; $P = 0.072$). Both models used HC3 robust covariance estimates. Exclusion of the exterior structural class, which contained no Fe-responsive positions and caused separation in the joint model, did not materially alter the principal estimates. The joint model is limited by the small number of Fe-responsive positions (41), only one of which exhibited high hSHAPE reactivity. Neither model explicitly accounts for spatial dependence among positions.

#### [ESR 8] Effects of $Mn^{2+}$ pretreatment on Fe-dependent rRNA cleavage

***(Fig. 8A–B; Table S7)***

**Comparison with non-responsive positions.** Because $\log_2$-transformed counts were centered separately within each rRNA in each library, attenuation scores represent position-specific changes relative to the corresponding rRNA-wide normalization centers. To evaluate whether positive attenuation scores were preferentially associated with Fe-responsive positions, we compared their frequency with that observed among non-responsive positions. Here, non-responsive positions were defined as analyzed positions that did not meet the Fe-responsive selection criteria and may therefore include positions exhibiting Fe-dependent enrichment. Approximately half of the non-responsive positions exhibited positive scores, whereas positive attenuation was substantially more frequent among Fe-responsive positions:

**25S rRNA:** 75 of 80 Fe-responsive positions (93.8%) had positive scores, compared with 1,604 of 3,269 non-responsive positions (49.1%). The median score was 0.536 for Fe-responsive positions versus −0.011 for non-responsive positions (Fisher's exact test, odds ratio 15.6, $P = 2 \times 10^{-17}$).

**18S rRNA:** The corresponding values were 31 of 37 (83.8%) versus 920 of 1,718 (53.6%), with medians of 0.283 versus 0.043 (odds ratio 4.5, $P = 1.8 \times 10^{-4}$).

These comparisons were performed at the nucleotide level without accounting for spatial dependence among positions and do not assess variability between biological replicates.

**Robustness to differences in Fe-associated 3′-end abundance.** Attenuation-score distributions differed significantly between Fe-responsive and nonresponsive positions in both rRNAs (two-sided Mann–Whitney tests; 25S, $P = 3.57 \times 10^{-26}$; 18S, $P = 1.81 \times 10^{-5}$). In exploratory regression models adjusting for $Fe^{2+}$/ascorbate-associated 3′-end abundance and Fe-dependent changes in counts relative to untreated ribosomes, with standard errors clustered by 25-nt sequence blocks, Fe-responsive selection remained positively associated with attenuation in 25S rRNA ($\beta = 0.580$, 95% CI: 0.334–0.827, $P \approx 4 \times 10^{-6}$), but not in 18S rRNA ($\beta = -0.085$, 95% CI: −0.264 to 0.095, $P = 0.355$). These exploratory analyses do not establish independent causal effects or direct competition between $Fe^{2+}$ and $Mn^{2+}$ at individual metal-binding sites.

**Connected groups.** For each of the 43 connected groups comprising the 79 structurally mapped Fe-responsive 25S positions, we calculated a group-level attenuation score as the median of the individual nucleotide attenuation scores. Of the 43 groups, 40 exhibited positive attenuation, and the median across all 43 group-level scores was 0.560. The three groups with negative attenuation scores were at positions 520, 1486, and 1905–1906.

**Relationship to $Mg^{2+}$ distance.** No significant monotonic correlation was detected between attenuation magnitude and the minimum distance from the rRNA sugar-phosphate backbone of nucleotide $n$ (the mapped 3’ terminus) to the nearest modeled $Mg^{2+}$ ion (Spearman $\rho = 0.005$, $P = 0.966$, $n = 79$ in 25S; $\rho = -0.119$, $P = 0.484$, $n = 37$ in 18S). Fe-responsive 25S positions as a group lie preferentially near modeled $Mg^{2+}$ ions (Extended Supplementary Results ESR7), but we detected no significant monotonic association between their distance to these ions and the magnitude of $Mn^{2+}$ attenuation.

#### ESR References
