## Supplementary Figures for "Structure-informed profiling of strand breaks in rRNA reveals the ribosome’s vulnerabilities to iron-mediated oxidative damage"

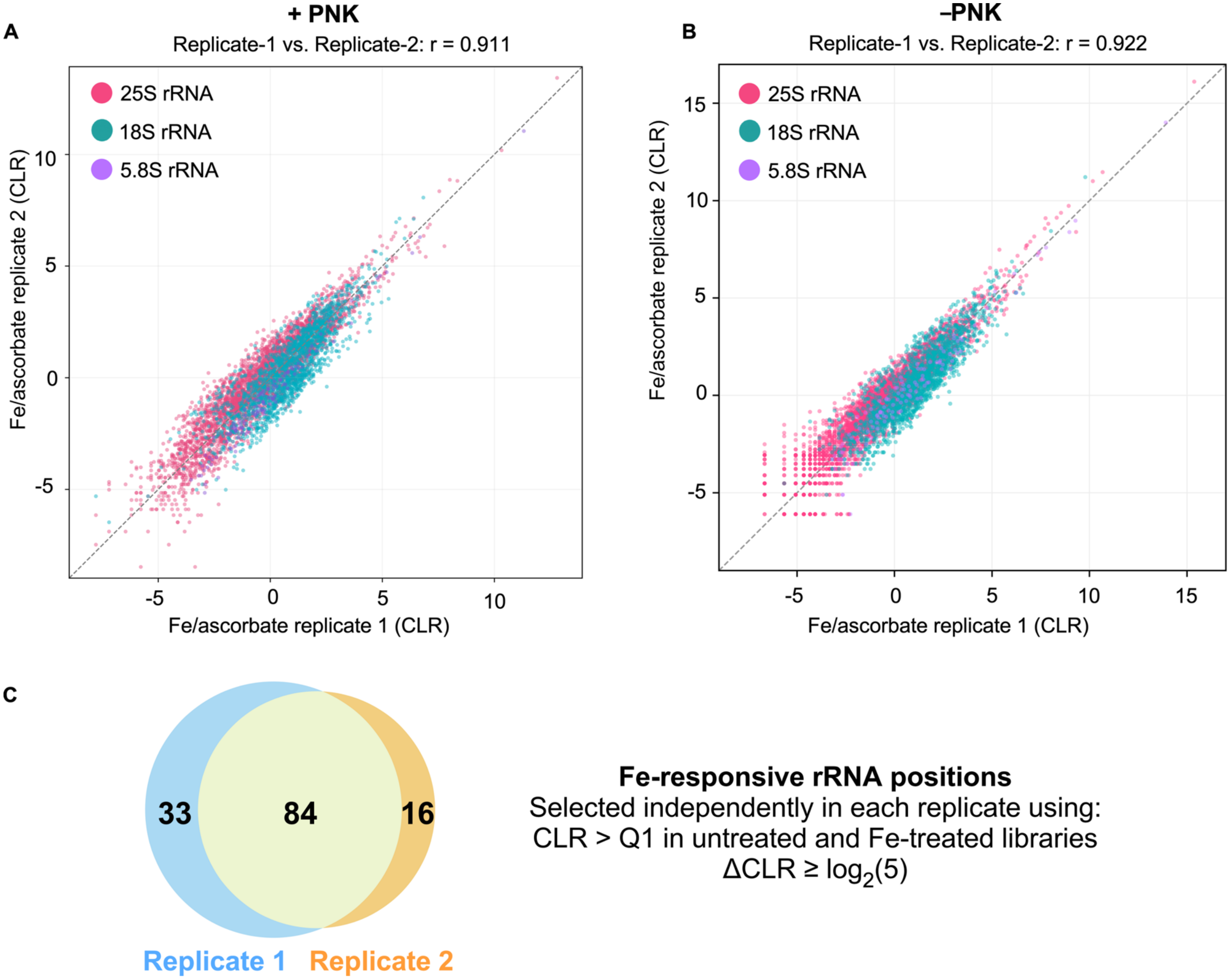

A
+ PNK
Replicate-1 vs. Replicate-2: r = 0.911
25S rRNA
18S rRNA
5.8S rRNA
Fe/ascorbate replicate 2 (CLR)
10
5
0
-5
-5
0
5
10
Fe/ascorbate replicate 1 (CLR)
B
–PNK
Replicate-1 vs. Replicate-2: r = 0.922
25S rRNA
18S rRNA
5.8S rRNA
Fe/ascorbate replicate 2 (CLR)
15
10
5
0
-5
-5
0
5
10
15
Fe/ascorbate replicate 1 (CLR)
C
33
84
16
Replicate 1
Replicate 2
**Fe-responsive rRNA positions**
Selected independently in each replicate using:
CLR > Q1 in untreated and Fe-treated libraries
$\Delta CLR \geq \log_2(5)$

**Supplementary Figure S1. Reproducibility of rRNA 3′-end abundance and selection of Fe-responsive positions between two $Fe^{2+}$/ascorbate replicates.**

**(A)** Pairwise comparison of CLR values for individual rRNA 3′-termini in +PNK libraries from $Fe^{2+}$/ascorbate-treated ribosomes in Replicate 1 (x-axis) and Replicate 2 (y-axis). The two replicates used separate aliquots of the same ribosome preparation. Each point represents one of 5,219 analyzed positions, colored by rRNA (25S, pink; 18S, turquoise; 5.8S, purple). The dashed diagonal indicates equal values. Pearson's correlation coefficient ($r$) = 0.911.

**(B)** The same analysis as in (A) for −PNK libraries. Pearson $r = 0.922$.

**(C)** Venn diagram showing the overlap between sets of Fe-responsive rRNA positions selected separately in the two replicates using a shared untreated +PNK reference. Positions were retained if their CLR values exceeded the respective first quartile (Q1) in both untreated and $Fe^{2+}$/ascorbate-treated libraries and their Fe-dependent enrichment was at least fivefold ($\Delta CLR \geq \log_2(5)$). Numbers indicate positions unique to each replicate or shared between the two replicates. The underlying nucleotide-resolution data are provided in Table S1.

**A**

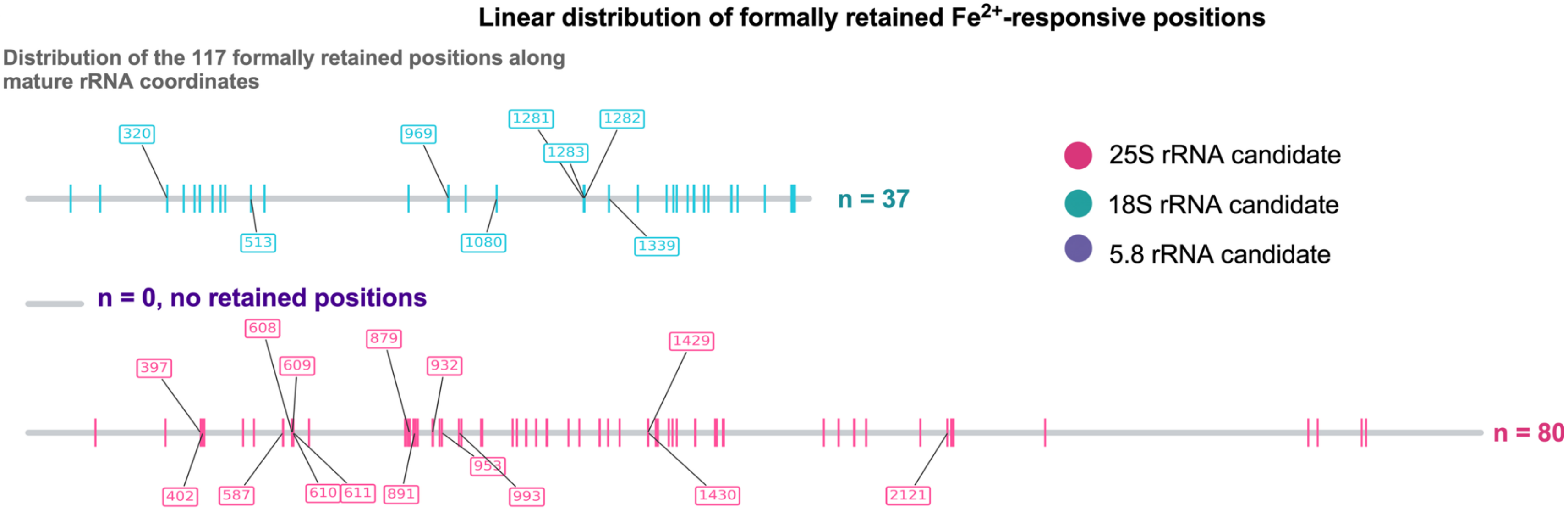


Linear distribution of formally retained $Fe^{2+}$-responsive positions
Distribution of the 117 formally retained positions along mature rRNA coordinates
320
969
1281
1283
1282
513
1080
1339
n = 37
25S rRNA candidate
18S rRNA candidate
5.8 rRNA candidate
n = 0, no retained positions
397
608
609
879
932
1429
402
587
610
611
891
953
993
1430
2121
n = 80


**B**

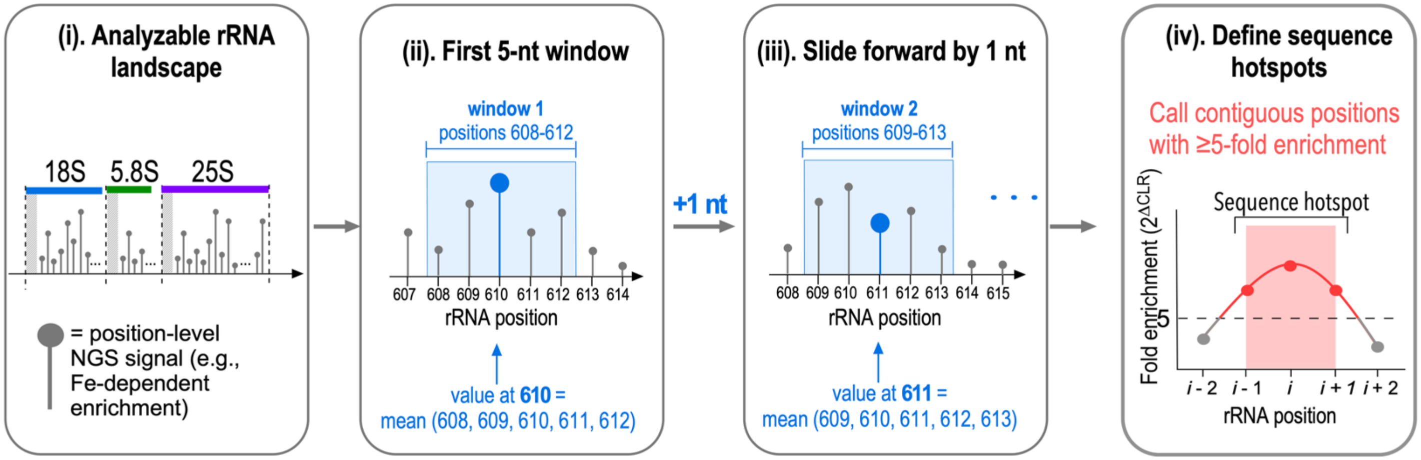


(i). Analyzable rRNA landscape
18S
5.8S
25S
...
...
...
= position-level NGS signal (e.g., Fe-dependent enrichment)
(ii). First 5-nt window
window 1
positions 608-612
607 608 609 610 611 612 613 614
rRNA position
value at **610** =
mean (608, 609, 610, 611, 612)
+1 nt
(iii). Slide forward by 1 nt
window 2
positions 609-613
608 609 610 611 612 613 614 615
rRNA position
value at **611** =
mean (609, 610, 611, 612, 613)
. . .
(iv). Define sequence hotspots
Call contiguous positions with ≥5-fold enrichment
Sequence hotspot
Fold enrichment ($2^{\Delta CLR}$)
5
$i$ - 2
$i$ - 1
$i$
$i$ + 1
$i$ + 2
rRNA position

**Supplementary Figure S2. Distribution of Fe-responsive positions and the sliding-window hotspot analysis.**

**(A)** Distribution of the 117 Fe-responsive positions along the mature rRNA sequences: 80 in 25S (pink) and 37 in 18S (turquoise) rRNA, with none in 5.8S rRNA (Table S2). Representative positions are labeled to illustrate closely spaced Fe-responsive termini. For instance, four consecutive Fe-responsive positions were identified in 25S rRNA at nucleotides 608–611 (the previously characterized ES7L-associated region), two were observed at 1429–1430, while in 18S rRNA, three consecutive positions were identified at 1281–1283. Positions use mature-rRNA numbering.

**(B)** Schematic of the five-nucleotide sliding-window analysis used to identify sequence hotspots. **(i)** The analysis spans the analyzable 18S, 5.8S, and 25S rRNA sequences, independently of the selection of the 117 Fe-responsive positions. **(ii)** For each position in rRNA, the mean RFE value across a centered five-nucleotide window is calculated. The example shown is the window for positions 608–612, centered at 610. Zero counts were replaced by the RFE equivalent of one deduplicated 3′-end count before window averaging. **(iii)** The window advances one nucleotide at a time. **(iv)** Window values are expressed relative to the library-wide geometric center using CLR transformation. Fe-dependent enrichment (ΔCLR) is then calculated, and runs of consecutive windows with at least fivefold enrichment are called as hotspots using window-level enrichment values.

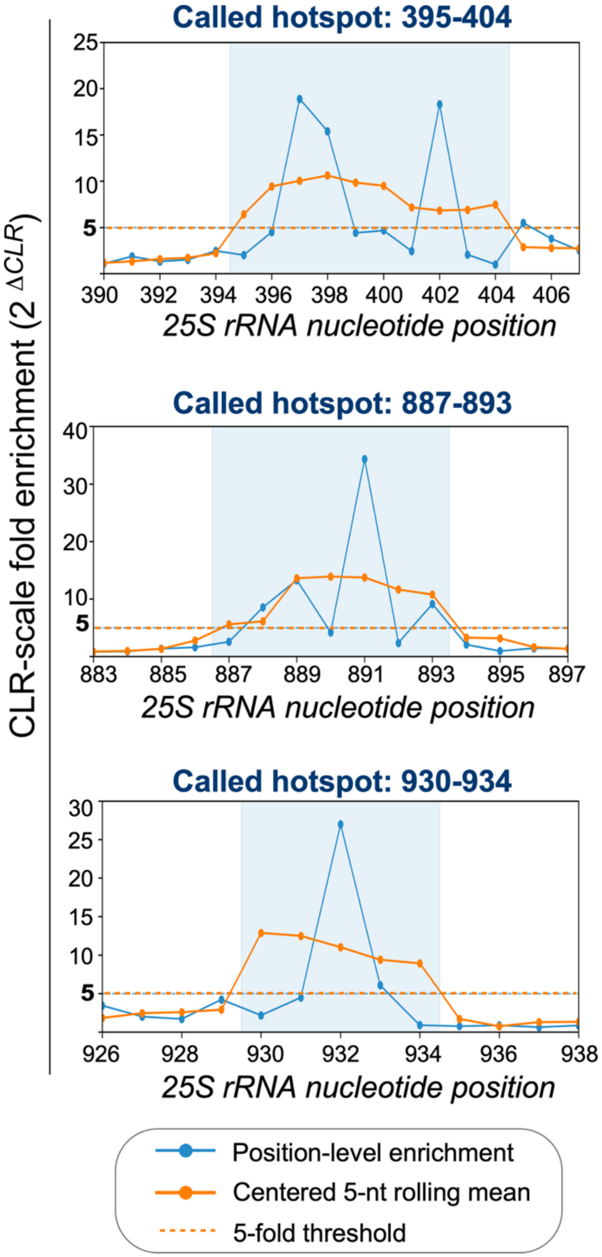

CLR-scale fold enrichment ($2^{\Delta CLR}$)
Called hotspot: 395-404
25
20
15
10
5
390 392 394 396 398 400 402 404 406
25S rRNA nucleotide position
Called hotspot: 887-893
40
30
20
10
5
883 885 887 889 891 893 895 897
25S rRNA nucleotide position
Called hotspot: 930-934
30
25
20
15
10
5
926 928 930 932 934 936 938
25S rRNA nucleotide position
Position-level enrichment
Centered 5-nt rolling mean
5-fold threshold

**Supplementary Figure S3. Hotspots represent Fe-responsive sequence neighborhoods rather than distinct cleavage events.**

A hotspot may reflect multiple nearby 3′ ends or a single prominent position that contributes strongly to the window average. Hotspot number and width should therefore not be read as direct measures of cleavage frequency or of the number of phosphodiester bonds cleaved. Here, Fe-dependent enrichment is shown for three representative 25S regions spanning nucleotides 395–404, 887–893, and 930–934. Blue traces show enrichment at individual nucleotides. Orange traces show Fe-dependent enrichment calculated from the five-nucleotide window-averaged RFE profiles, the metric used for hotspot identification (Fig. S2B). The dashed orange line indicates the fivefold threshold, and shaded areas mark the called sequence hotspots. Distinct signals near positions 397–398 and 402 integrate into a single hotspot spanning 395–404. Signals near positions 891 and 932 give rise to hotspots spanning 887–893 and 930–934, respectively. See Extended Supplementary Results ESR2 and Table S3 for details.

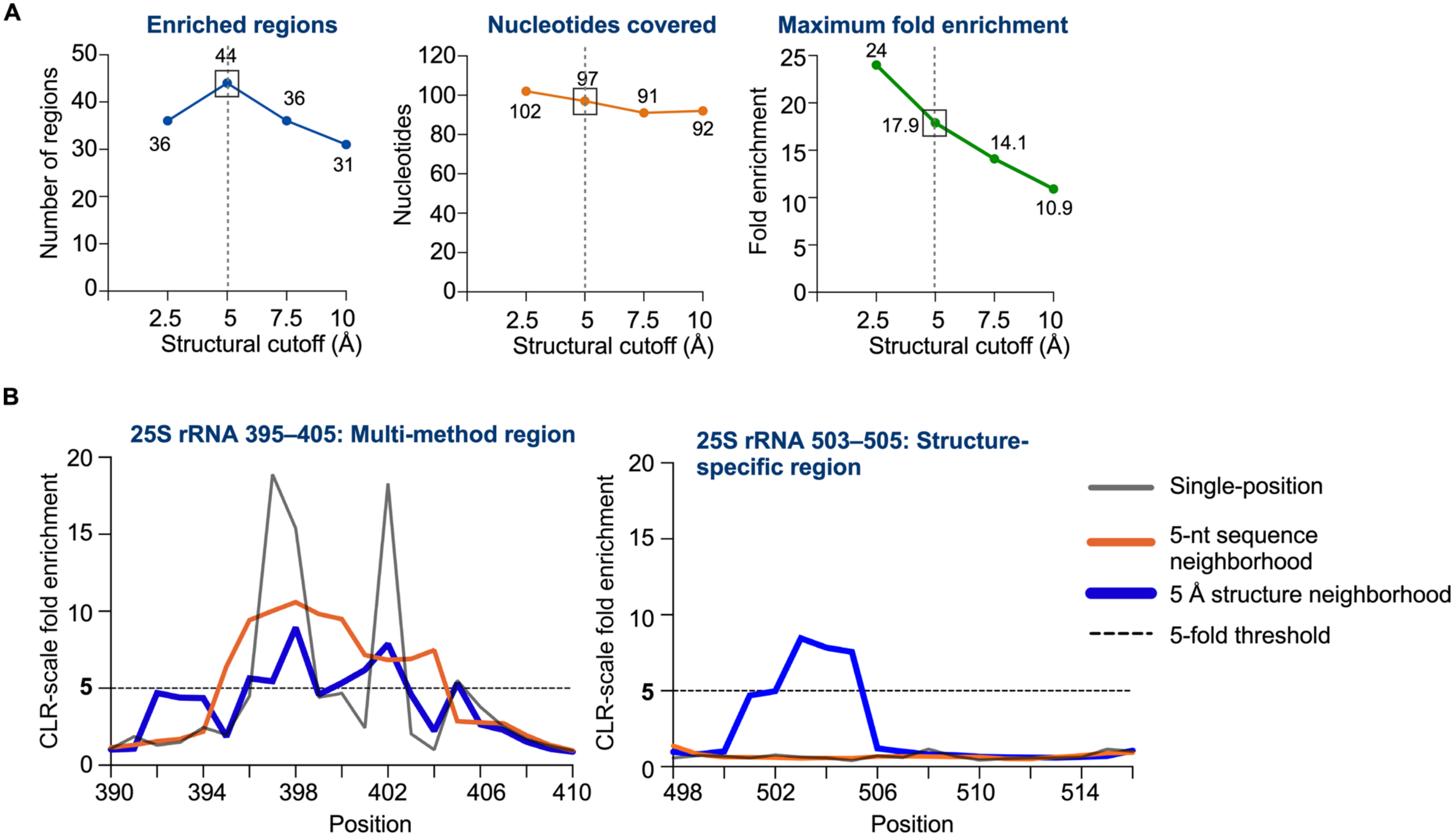

A
Enriched regions
Number of regions
50
40
30
20
10
0
36
44
36
31
2.5
5
7.5
10
Structural cutoff (Å)
Nucleotides covered
Nucleotides
120
100
80
60
40
20
0
102
97
91
92
2.5
5
7.5
10
Structural cutoff (Å)
Maximum fold enrichment
Fold enrichment
25
20
15
10
5
0
24
17.9
14.1
10.9
2.5
5
7.5
10
Structural cutoff (Å)
B
25S rRNA 395–405: Multi-method region
CLR-scale fold enrichment
20
15
10
5
0
390
394
398
402
406
410
Position
25S rRNA 503–505: Structure-specific region
CLR-scale fold enrichment
20
15
10
5
0
498
502
506
510
514
Position
Single-position
5-nt sequence neighborhood
5 Å structure neighborhood
5-fold threshold

**Supplementary Figure S4. Structural-neighborhood cutoff optimization and comparison with sequence-based analyses.**

**(A)** Effect of the structural-neighborhood cutoff. SAN analysis was performed using minimum atom-to-atom cutoffs of 2.5, 5, 7.5, and 10 Å. For each cutoff, the panels show the number of SAN regions identified using a greater than fivefold enrichment threshold, the total number of nucleotides spanned, and the maximum fold enrichment. The 5 Å cutoff (dashed lines and boxes) was used for all subsequent analyses (Table S4).

**(B)** Two representative 25S rRNA regions analyzed in three ways: single nucleotide (gray), five-nucleotide sequence window (orange), and 5 Å structural neighborhood (blue) (Table S5). The dashed line marks the arbitrary fivefold threshold for all three methods. The 25S rRNA 395–405 region represents a multi-method locus, with enrichment detected by all three approaches. In the 25S rRNA 503–505 region, identified by SAN analysis, the enrichment comes from nucleotides that are spatially proximal in the ribosome; the single-nucleotide and sequence-neighborhood profiles remain below the threshold.

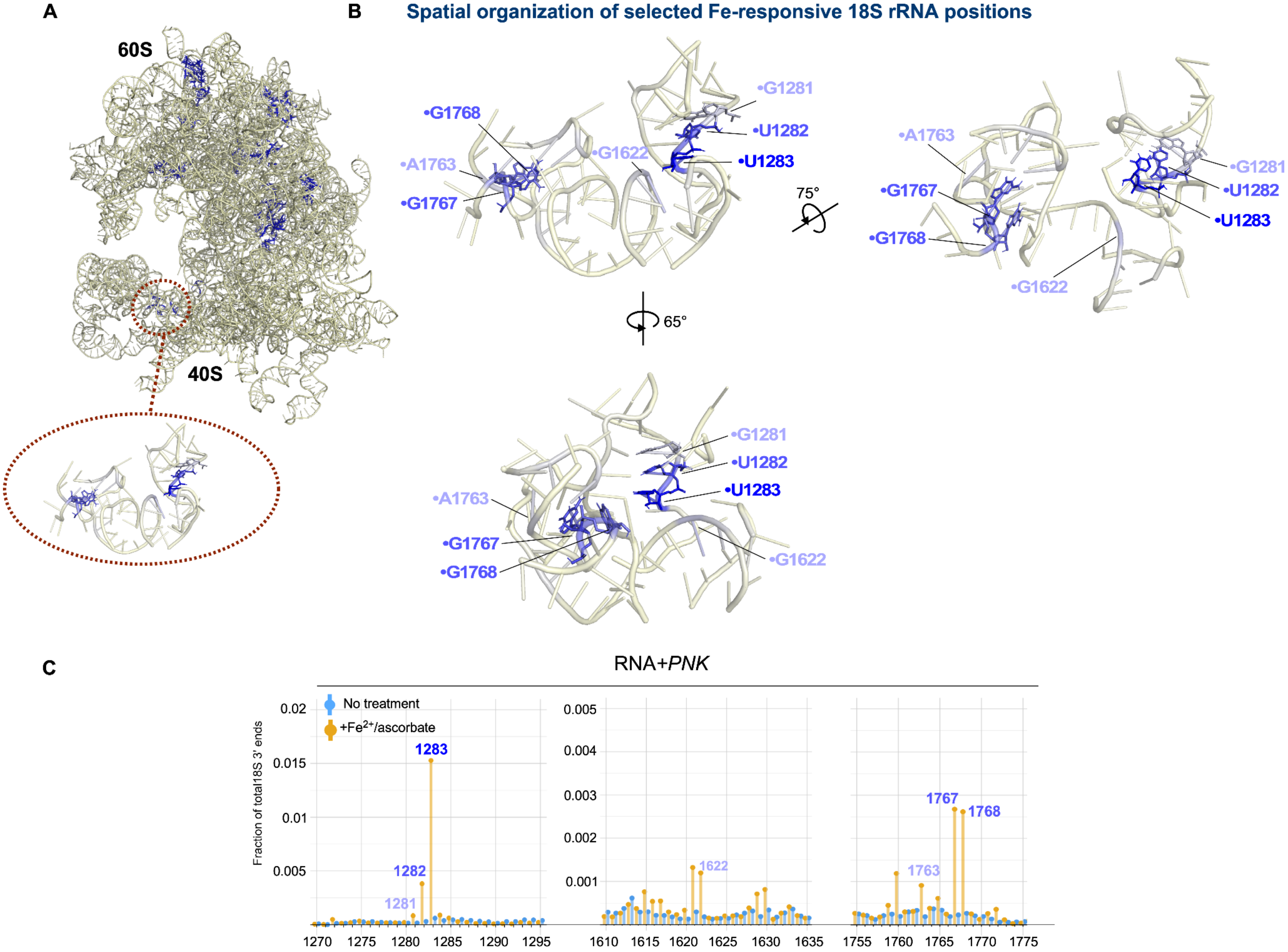

A
60S
40S
B
Spatial organization of selected Fe-responsive 18S rRNA positions
•G1768
•A1763
•G1767
•G1622
•G1281
•U1282
•U1283
75°
•A1763
•G1767
•G1768
•G1622
•G1281
•U1282
•U1283
65°
•G1281
•U1282
•U1283
•A1763
•G1767
•G1768
•G1622
C
RNA+*PNK*
No treatment
+$Fe^{2+}$/ascorbate
Fraction of total18S 3' ends
0.02
0.015
0.01
0.005
1281
1282
1283
1270 1275 1280 1285 1290 1295
0.005
0.004
0.003
0.002
0.001
1622
1610 1615 1620 1625 1630 1635
1763
1767
1768
1755 1760 1765 1770 1775

**Supplementary Figure S5. Spatial organization and nucleotide-resolution cleavage profiles of selected Fe-responsive 18S rRNA positions.**

**(A)** Location of selected Fe-responsive 18S rRNA positions within the *Saccharomyces cerevisiae* 80S ribosome structure (PDB 4V88). These structural groups are descriptive and do not represent formal HDBSCAN assignments. The analytical characteristics of the selected nucleotide positions are provided in Table S6 (“Illustrated positions”).

**(B)** Enlarged structural representations of the two descriptive 18S rRNA structural groups in three orientations. The first group includes G1281, U1282, U1283, and the sequence-distant G1622; the second contains A1763, G1767, and G1768. Residues are colored according to their individual Fe-dependent CLR-scale enrichment, with darker blue indicating greater enrichment.

**(C)** Distribution of captured 3′ ends within the corresponding 18S rRNA regions in +PNK libraries from untreated (blue) and $Fe^{2+}$/ascorbate-treated (gold) ribosomes. Each lollipop indicates the fraction of 3′ ends at a given position relative to the total number of ends mapped to 18S rRNA. Positions are numbered according to mature yeast 18S rRNA. Highlighted residues are labeled in blue to indicate their degree of treatment-dependent enrichment, as in panel B.

### Expanded structural view of Cluster 1

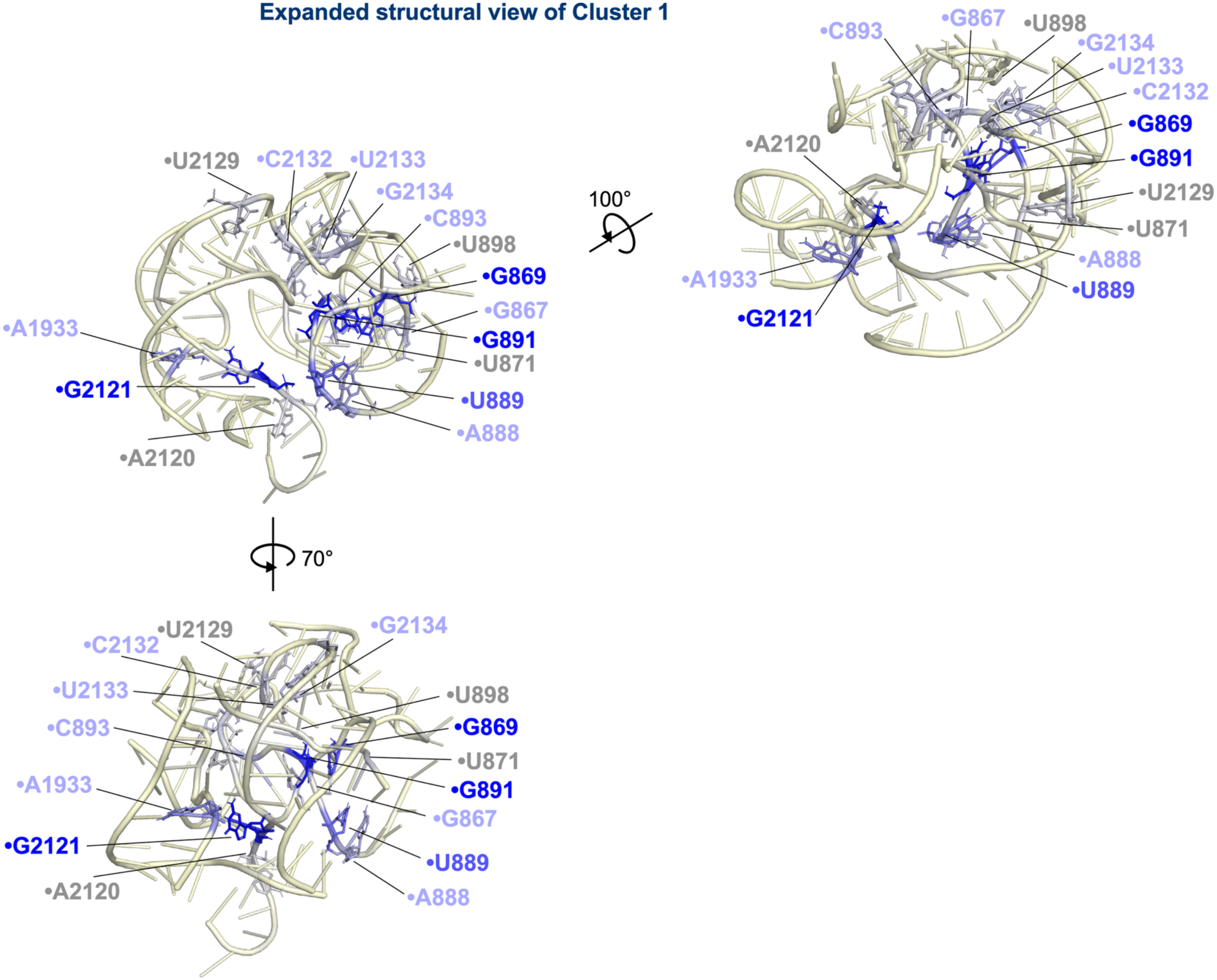

**Supplementary Figure S6. Expanded views of Cluster 1 illustrate spatial convergence of sequence-distant 25S rRNA elements.**

Three orientations of the structural environment associated with HDBSCAN-defined Cluster 1. The selected positions illustrate the spatial association of individually Fe-responsive nucleotides within the H33–H35 region of 25S rRNA with sequence-distant positions associated with H62–H64, including A1933, A2120, and G2121. Individual nucleotides are colored according to their Fe-dependent CLR-scale enrichment, with darker blue indicating greater enrichment and lighter blue or gray indicating lower enrichment. The surrounding rRNA backbone is shown in pale neutral colors. Rotation angles between views are indicated. Positions are labeled using mature-25S rRNA numbering. The illustrated positions include both HDBSCAN-assigned nucleotides and additional positions selected for structural interpretation (Table S6, “Illustrated positions”).

**A** **Expanded structural view of Cluster 2**

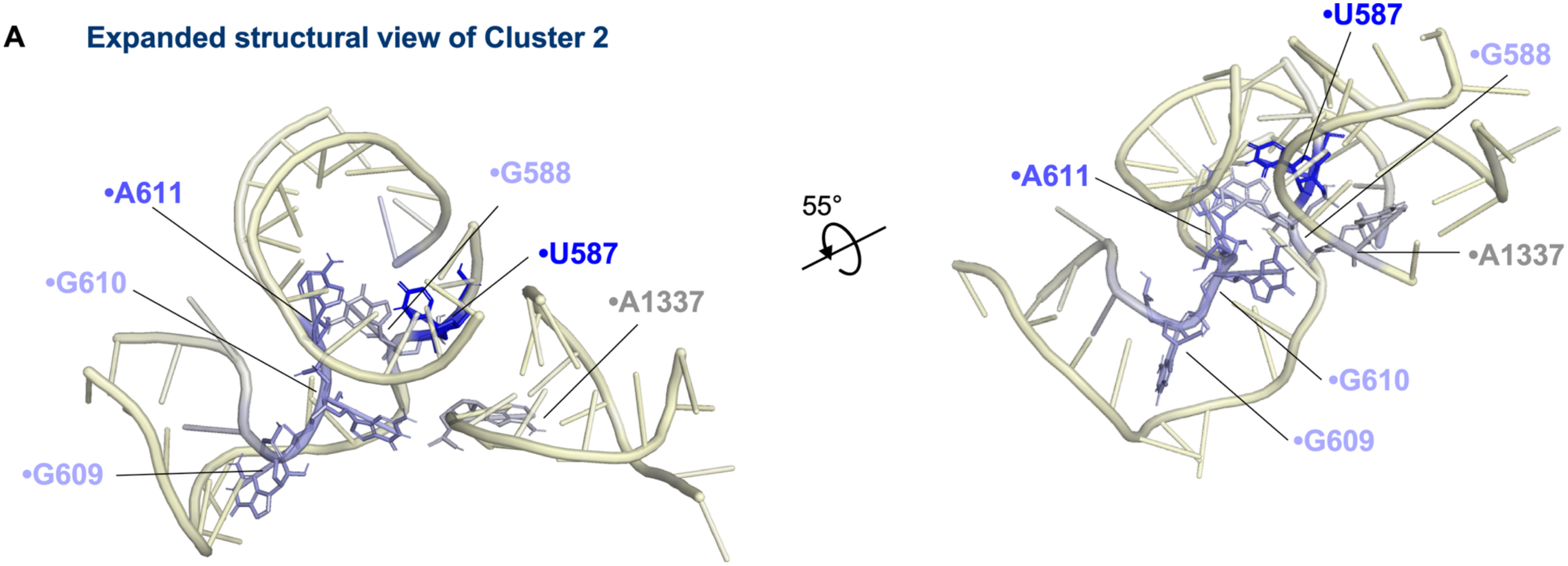


**B** **Expanded structural view of Cluster 4**

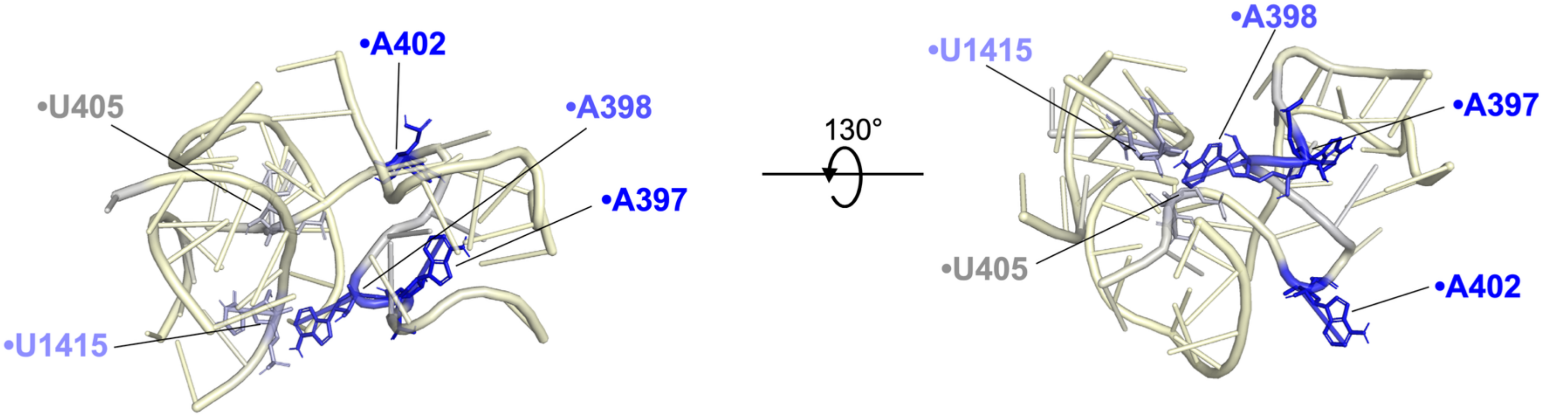

**Supplementary Figure S7. Expanded structural views of the ES7L-associated Cluster 2 and H24-associated Cluster 4.**

**(A)** Two orientations of the ES7L-associated portion of Cluster 2, highlighting U587, G588, G609, G610, and A611 within the ES7L central-junction region, together with the sequence-distant A1337. These six individually Fe-responsive positions are members of the broader HDBSCAN-defined spatial cluster.

**(B)** Two orientations of HDBSCAN-defined Cluster 4, which brings together the H24-associated positions A397, A398, A402, and U405 with the sequence-distant U1415. The structural representations illustrate the spatial proximity of these residues within the folded 25S rRNA.

In both panels, residue coloring reflects individual Fe-dependent CLR-scale enrichment, with darker blue indicating greater enrichment. Surrounding rRNA is shown in pale neutral colors, and rotation angles are indicated. Positions are labeled using mature-25S numbering. See Table S6 (“Illustrated positions”) for individual enrichment values and HDBSCAN assignments.

### Cluster 3: H38-H39/5S-contact-associated Fe-responsive spatial neighborhood

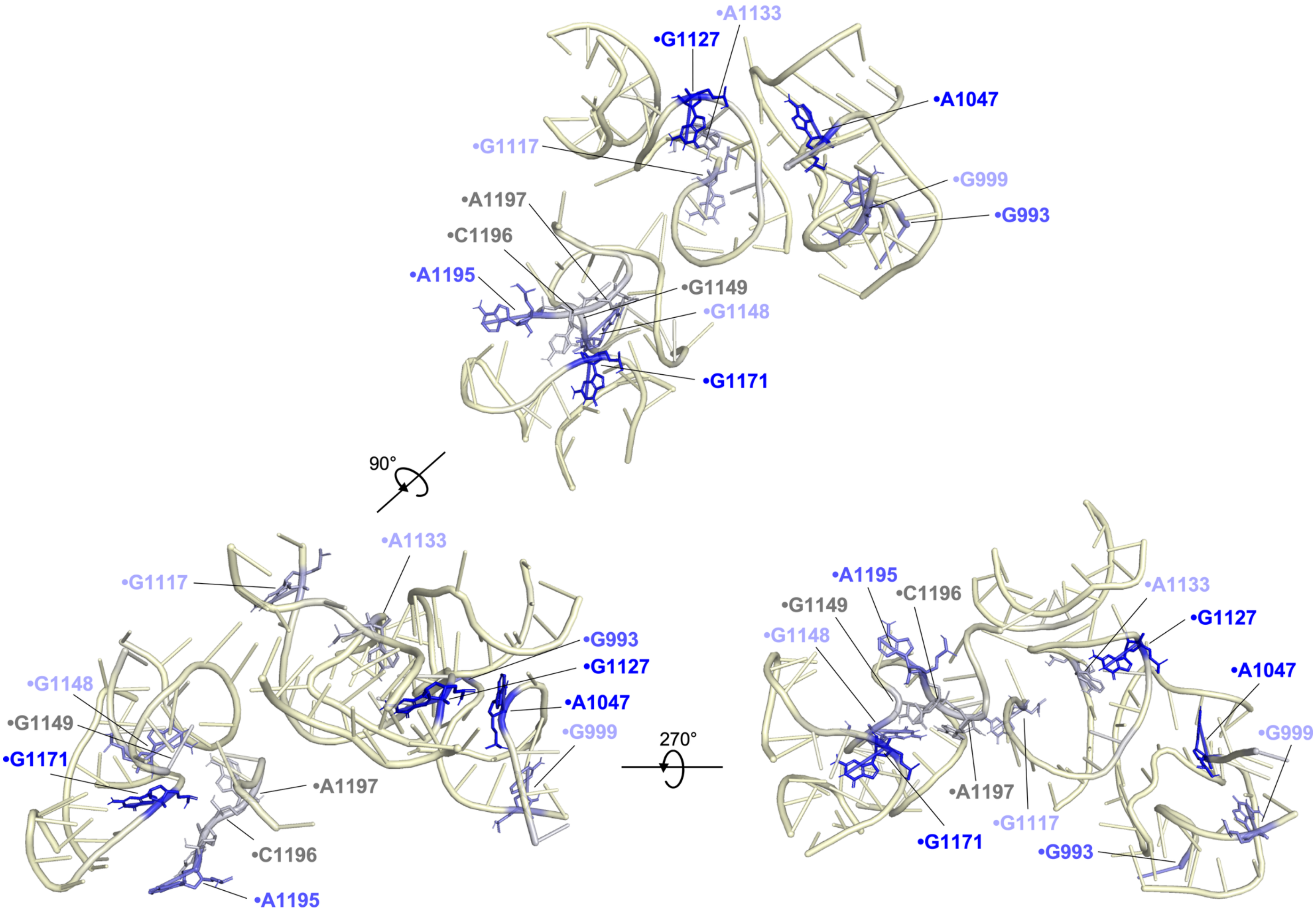

**Supplementary Figure S8. Spatial associations of 25S rRNA elements near the A-site finger and 25S–5S rRNA interface in Cluster 3.**

Three orientations of the structural environment associated with HDBSCAN-defined Cluster 3. The illustrated positions are distributed across the H38–H39 region, including G993, G999, A1047, G1117, G1127, and A1133, together with positions G1148, G1149, G1171, A1195, C1196, and A1197 near the 25S–5S rRNA interaction interface. The structural views illustrate the convergence of these primary-sequence-separated elements within a common three-dimensional structural environment. The illustrated positions include both HDBSCAN-assigned nucleotides and additional positions selected for structural interpretation, including positions exhibiting cross-cluster proximity (Table S6, “Illustrated positions”). Nucleotide coloring reflects per-position Fe-dependent CLR-scale enrichment, with darker blue indicating greater enrichment. Surrounding rRNA is shown in pale neutral colors. Positions are labeled using mature-25S numbering.

### Cluster 3: H38-H39/5S-contact-associated Fe-responsive spatial neighborhood

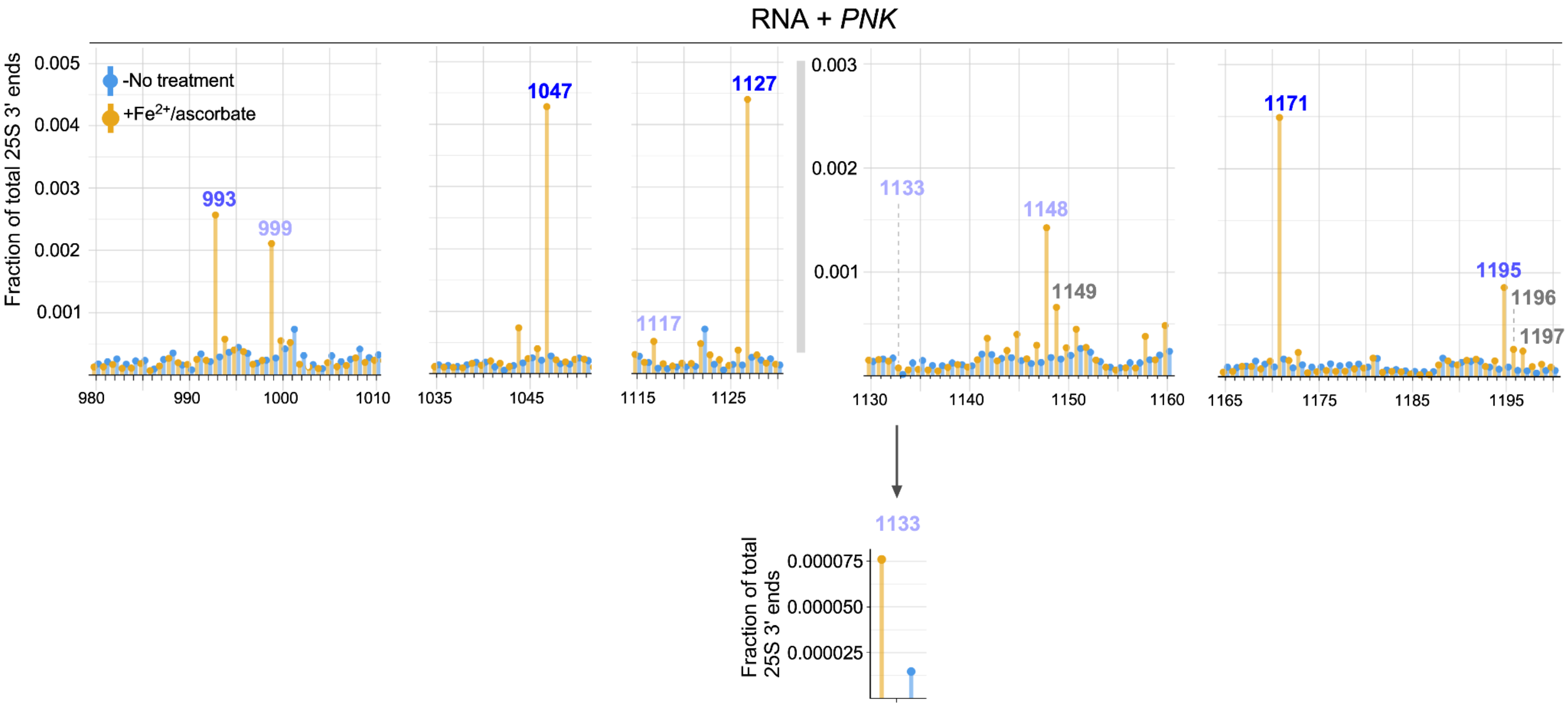

**Supplementary Figure S9. Nucleotide-resolution cleavage profiles of positions associated with Cluster 3 reveal heterogeneous Fe-responsive signals.**

Nucleotide-resolution 3′-end profiling of the 25S rRNA regions represented in the Cluster 3 environment (Fig. S8), comparing untreated (blue) and $Fe^{2+}$/ascorbate-treated (gold) ribosomes in +PNK libraries. The displayed sequence intervals encompass positions associated with H38–H39 and the 25S–5S rRNA interface. Each lollipop indicates the fraction of 3′ ends at a given position relative to the total number of ends mapped to 25S rRNA. Positions are numbered according to mature yeast 25S rRNA. Highlighted residues are labeled in blue to indicate their degree of treatment-dependent enrichment, as in Fig. S8.

The profiles reveal prominent Fe-dependent 3′-end accumulation at positions including G993, A1047, G1127, and G1171, whereas other cluster-associated positions show lower focal signals at corresponding regional scales. An expanded view of A1133 illustrates its low-amplitude Fe-responsive signal. Thus, positions associated with the same structural environment do not necessarily exhibit comparable nucleotide-level 3′-end abundances.

### Cluster 5 links sequence-distant 25S rRNA regions within a Fe-responsive spatial neighborhood

**A**

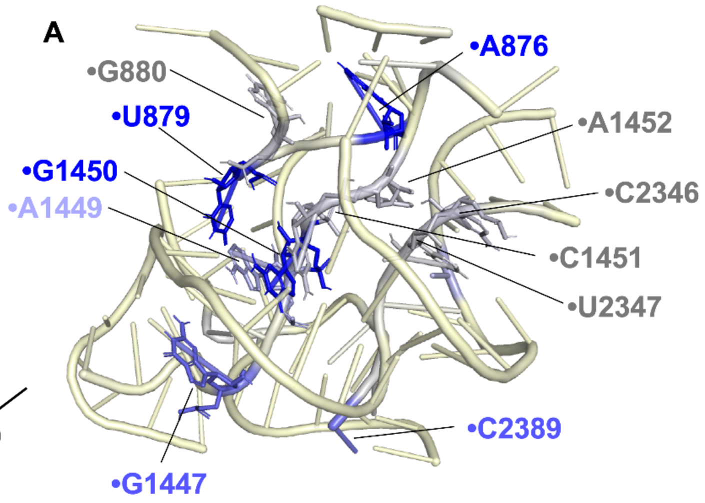


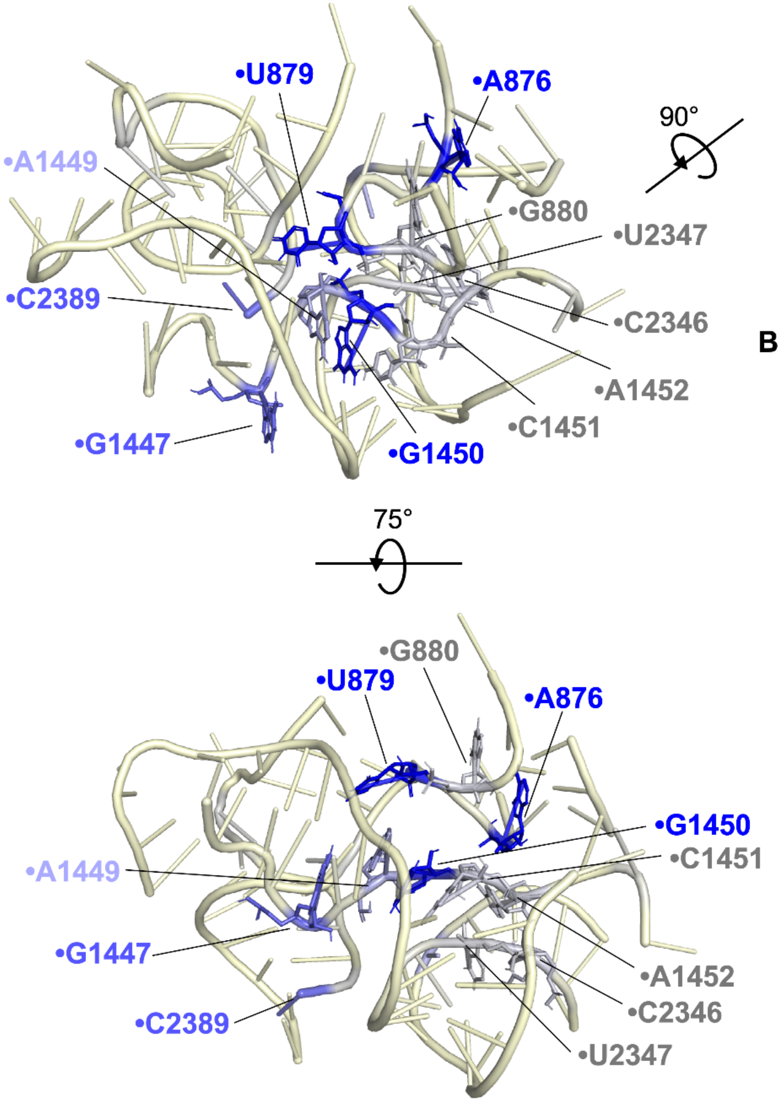


**B**

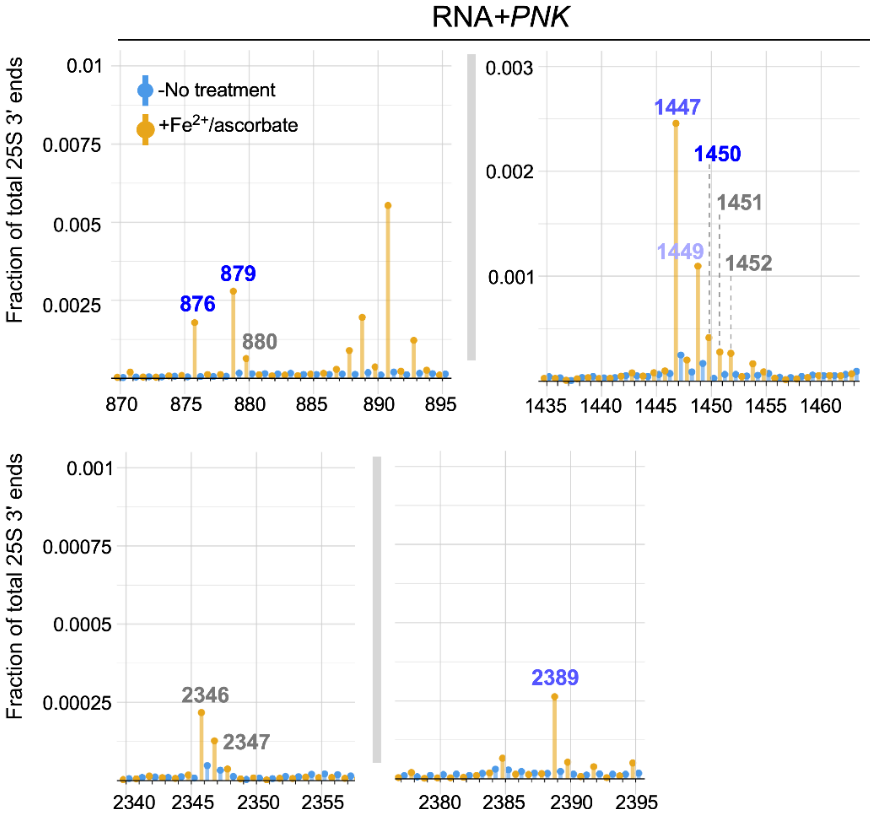

**Supplementary Figure S10. Spatial convergence of 25S rRNA regions around a conserved tertiary interaction associated with Cluster 5.**

**(A)** Three orientations of the structural environment associated with HDBSCAN-defined Cluster 5, illustrating the spatial association of residues from the A876–U879–G880 region, positions surrounding A1446 within the 1440s, and the sequence-distant H61-associated region containing C2346, U2347, and C2389. These elements converge around a previously characterized long-range rRNA tertiary interaction. Residue colors indicate individual Fe-dependent CLR-scale enrichment, with darker blue corresponding to greater enrichment. The illustrated positions include individually Fe-responsive and contextual nucleotides that do not necessarily coincide with HDBSCAN cluster members (Table S6, “Illustrated positions”).

**(B)** Distribution of captured 3′ ends within the corresponding 25 rRNA regions in +PNK libraries from untreated (blue) and $Fe^{2+}$/ascorbate-treated (gold) ribosomes. Each lollipop indicates the fraction of 3′ ends at a given position relative to the total number of ends mapped to 25 rRNA. Highlighted residues are labeled in blue to indicate their degree of treatment-dependent enrichment, as in panel A. The profiles show prominent Fe-responsive signals at selected positions, including A876, U879, and G1447, and strong induction at G1450 despite its lower abundance, alongside lower-amplitude signals at other cluster-associated residues. Positions are numbered according to mature yeast 25S rRNA.

**A**

**Cluster 6: Fe-responsive neighborhood linking a modification-rich domain II region with the H46-H47 element**

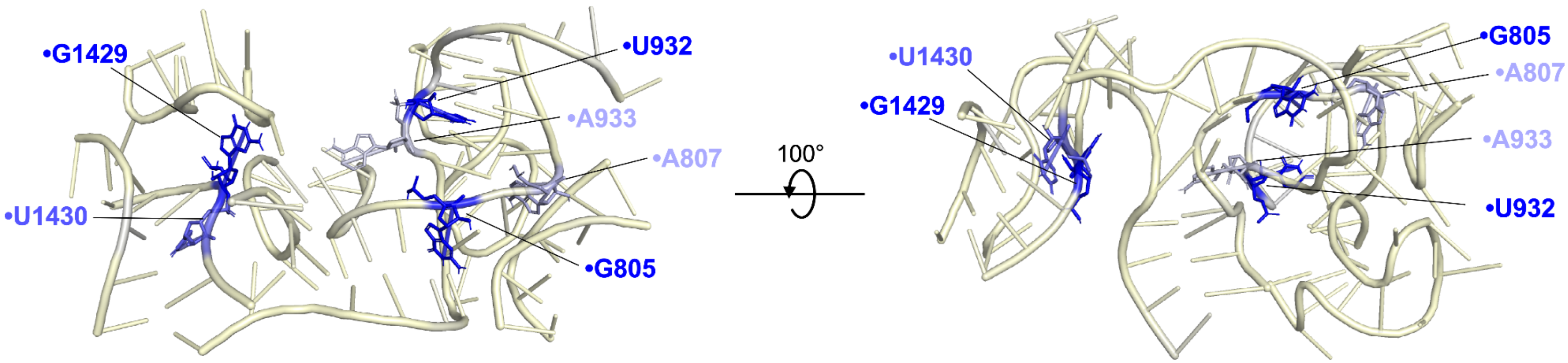


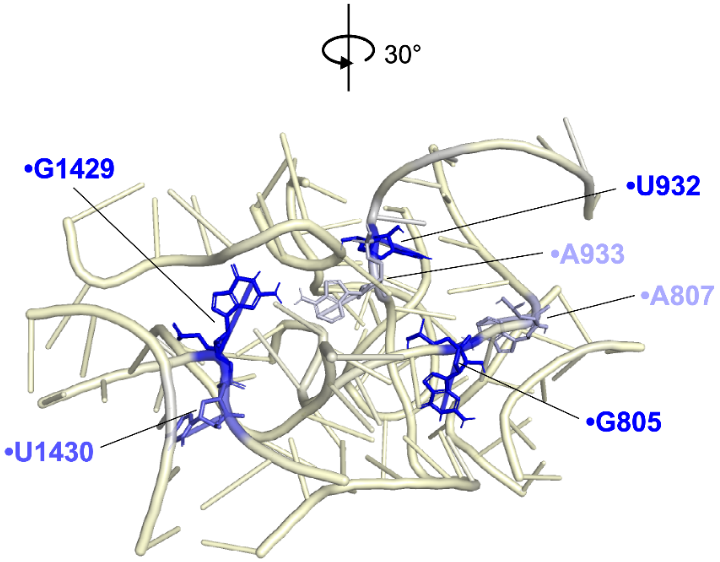


**B**

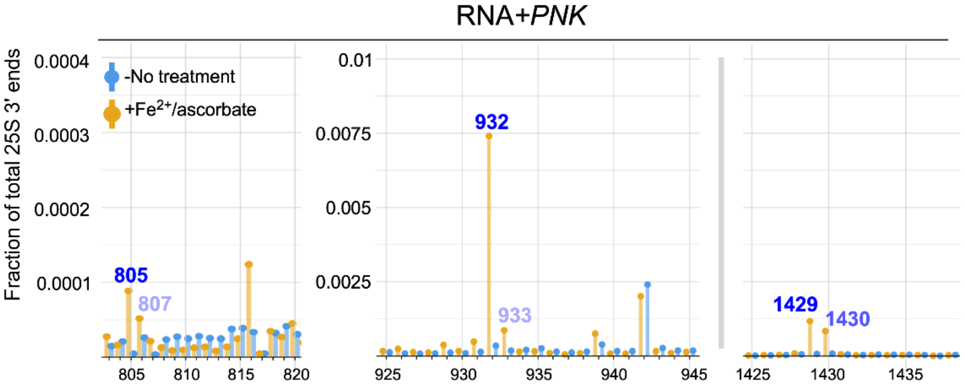

**Supplementary Figure S11. Spatial convergence of modification-rich 25S rRNA regions near H46–H47.**

**(A)** Three orientations of the structural environment associated with HDBSCAN-defined Cluster 6, illustrating the spatial convergence of sequence-separated 25S rRNA regions containing G805 and A807, U932 and A933, and G1429 and U1430. Of these six illustrated positions, U932 and A933 are HDBSCAN-assigned positions, whereas the remaining nucleotides were selected for structural interpretation within the broader cluster-associated environment (Table S6, “Illustrated positions”). Residues are colored according to individual Fe-dependent CLR-scale enrichment, with darker blue indicating greater enrichment. The surrounding rRNA backbone is shown in pale neutral colors, and rotation angles are indicated.

**(B)** Distribution of captured 3′ ends within the corresponding 25 rRNA regions in +PNK libraries from untreated (blue) and $Fe^{2+}$/ascorbate-treated (gold) ribosomes. Each lollipop indicates the fraction of 3′ ends at a given position relative to the total number of ends mapped to 25S rRNA. Highlighted residues are labeled in blue to indicate their degree of treatment-dependent enrichment, as in panel A. Prominent Fe-dependent 3′-end accumulation is evident at U932, with additional signals in the G1429–U1430 and G805–A807 regions. Signals vary substantially in magnitude among cluster-associated positions. Positions are numbered according to mature yeast 25S rRNA.

**A**

**Cluster 7 links the domain III root helix (H47) with domain VI in a Fe-responsive cross-domain neighborhood**

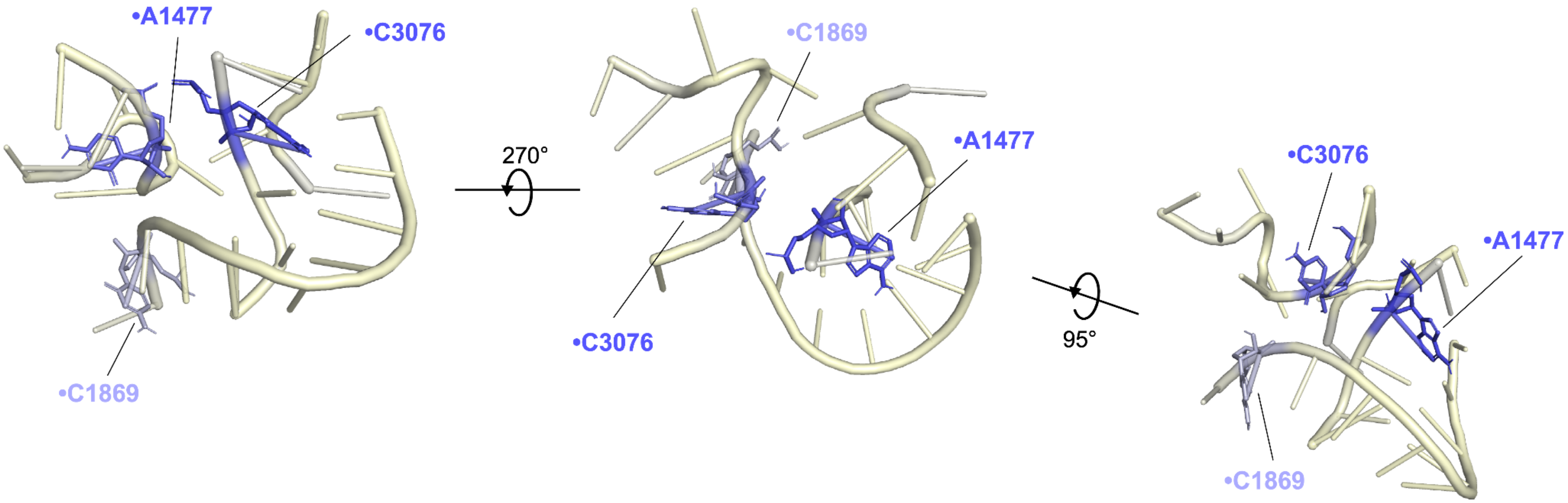


**B**

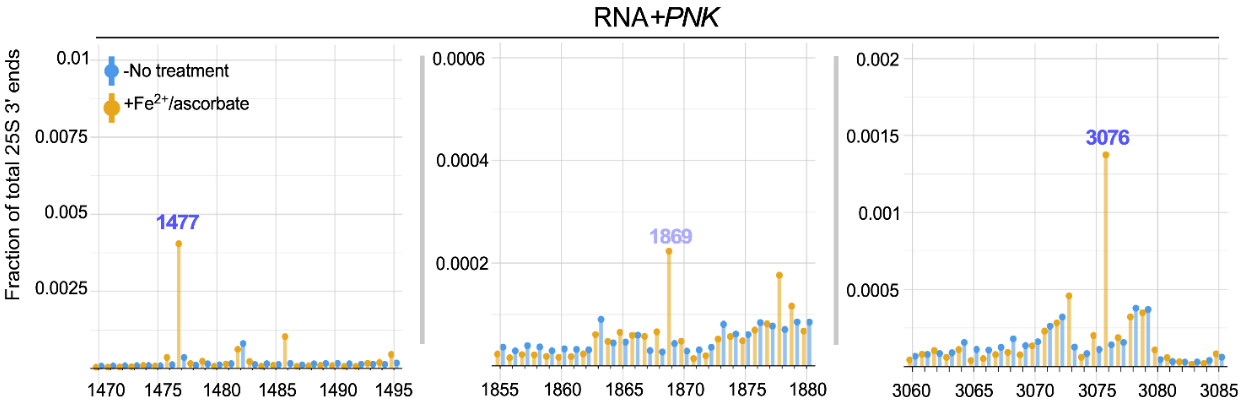

**Supplementary Figure S12. Fe-responsive positions at an interdomain junction connecting domains III and VI of 25S rRNA.**

**(A)** Three orientations of the structural environment associated with HDBSCAN-defined Cluster 7, illustrating the spatial convergence of A1477, C1869, and C3076 within the folded 25S rRNA. A1477 and C1869 are associated with the domain III H47 root region, whereas C3076 maps to H96 in domain VI. Despite their wide separation in the primary sequence, these residues occupy a compact three-dimensional structural environment associated with the eL31-linked interdomain junction. A1477 and C3076 are HDBSCAN-assigned positions, whereas C1869 is an additional individually Fe-responsive position selected for structural interpretation (Table S6, “Illustrated positions”). Residue coloring represents individual Fe-dependent CLR-scale enrichment, with darker blue indicating greater enrichment. Rotation angles between views are indicated.

**(B)** Distribution of captured 3′ ends within the corresponding 25 rRNA regions in +PNK libraries from untreated (blue) and $Fe^{2+}$/ascorbate-treated (gold) ribosomes. Each lollipop indicates the fraction of 3′ ends at a given position relative to the total number of ends mapped to 25 rRNA. Positions are numbered according to mature yeast 25S rRNA. A1477 and C3076 exhibit prominent Fe-responsive 3′-end accumulation, whereas C1869 displays a smaller focal signal on its regional plotting scale.

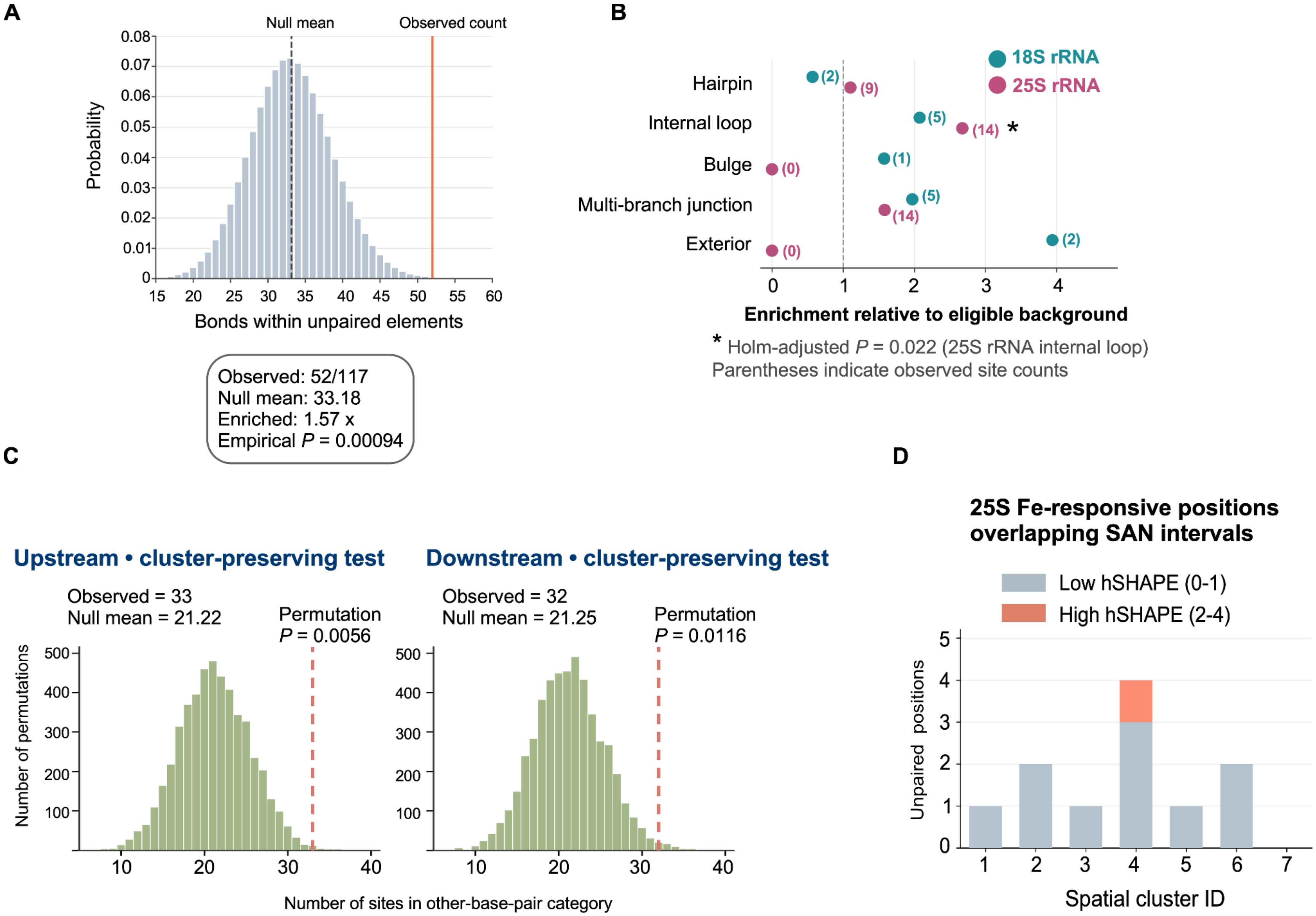

A
Null mean
Observed count
Probability
0.08
0.07
0.06
0.05
0.04
0.03
0.02
0.01
0
15 20 25 30 35 40 45 50 55 60
Bonds within unpaired elements
Observed: 52/117
Null mean: 33.18
Enriched: 1.57 x
Empirical $P$ = 0.00094
B
18S rRNA
25S rRNA
Hairpin (2) (9)
Internal loop (5) (14) *
Bulge (0) (1)
Multi-branch junction (5) (14)
Exterior (0) (2)
0 1 2 3 4
Enrichment relative to eligible background
* Holm-adjusted $P$ = 0.022 (25S rRNA internal loop)
Parentheses indicate observed site counts
C
Upstream • cluster-preserving test
Observed = 33
Null mean = 21.22
Permutation
$P$ = 0.0056
Number of permutations
500
400
300
200
100
10 20 30 40
Downstream • cluster-preserving test
Observed = 32
Null mean = 21.25
Permutation
$P$ = 0.0116
500
400
300
200
100
10 20 30 40
Number of sites in other-base-pair category
D
25S Fe-responsive positions
overlapping SAN intervals
Low hSHAPE (0-1)
High hSHAPE (2-4)
Unpaired positions
5
4
3
2
1
0
1 2 3 4 5 6 7
Spatial cluster ID

**Supplementary Figure S13. Supporting analyses of the secondary-structure enrichment, base-pairing interactions, and hSHAPE reactivity at Fe-responsive rRNA positions.**

**(A)** Sequence-group-preserving randomization analysis of Fe-responsive cleavage positions within unpaired structural elements. Sequence groups of Fe-responsive positions were randomly relocated within each rRNA while preserving their internal spacing. The combined null distribution was calculated by discrete convolution of the rRNA-specific null distributions. Among the 117 Fe-responsive positions (Table S2), the observed count is 52 versus an expected mean of 33.18 (1.57-fold enrichment, empirical $P = 0.00094$). The dashed line indicates the null mean, and the solid orange line indicates the observed count.

**(B)** Enrichment of Fe-responsive cleavage positions within individual classes of unpaired structural elements in 18S and 25S rRNAs. Observed counts are given in parentheses. Values indicate the ratio of observed frequencies to those expected from the eligible rRNA background. Structural categories include hairpin loops, internal loops, bulges, multibranch junctions, and exterior unpaired regions. Internal loops in 25S rRNA were significantly enriched (2.67-fold; 14 observed versus 5.24 expected; Holm-adjusted $P = 0.022$), whereas no other class remained significant after correction for multiple comparisons. The dashed line indicates the background expectation, corresponding to an enrichment ratio of 1.

**(C)** Sequence-group-preserving permutation analysis of enrichment in the other-base-pair annotation category. To account for clustering of Fe-responsive positions along the primary rRNA sequence, sequence groups were defined from the 117 Fe-responsive positions using a maximum gap of five nucleotides between successive positions. After excluding two structurally unevaluable positions, 115 positions distributed among 72 sequence groups were retained for analysis. Groups were randomly relocated within their respective rRNAs while preserving internal nucleotide spacing and preventing overlap between relocated groups. Histograms show the distributions of other-base-pair counts obtained from 5,000 permutations; dashed vertical lines indicate the observed counts. Enrichment remained significant both upstream (33 observed versus a null mean of 21.22; empirical $P = 0.0056$) and downstream (32 versus 21.25; $P = 0.0116$).

**(D)** Published hSHAPE reactivity of Fe-responsive 25S rRNA positions overlapping the primary-sequence intervals of SAN regions assigned to the seven spatial clusters. Only positions annotated as unpaired and having available hSHAPE measurements were included (n = 11; a subset of the 41 unpaired positions in Fig. 6E). Bars indicate the number of positions exhibiting low (categories 0–1, gray) or high (categories 2–4, orange) hSHAPE reactivity. Ten positions exhibited low reactivity, distributed among regions assigned to six spatial clusters. No qualifying positions were associated with Cluster 7 because both Fe-responsive positions overlapping its SAN intervals were annotated as paired. Cluster associations were determined by primary-sequence interval overlap with the corresponding SAN regions rather than by direct nucleotide-level HDBSCAN membership.

**18S structural neighborhoods**

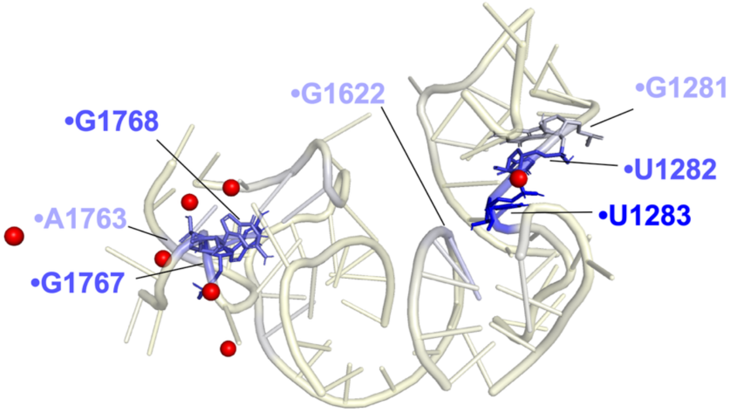


**25S Cluster 1**

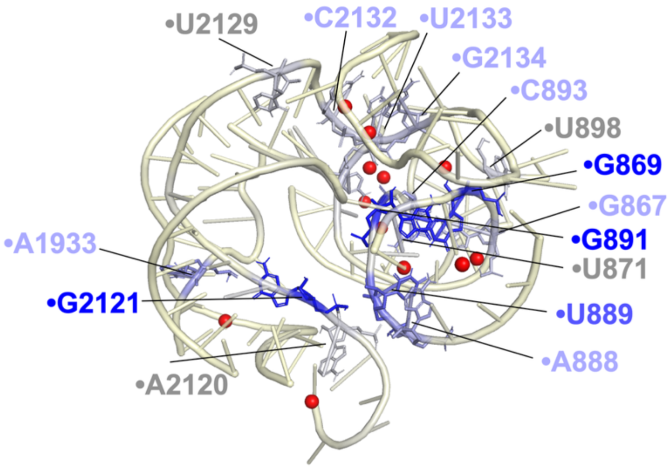


**25S Cluster 2**

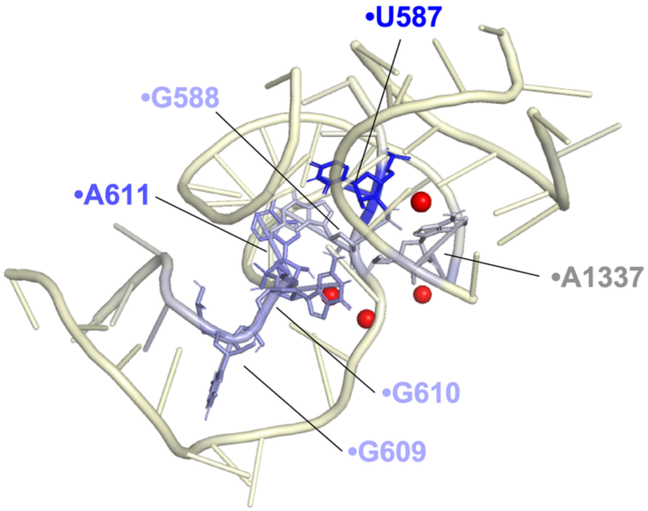


**25S Cluster 3**

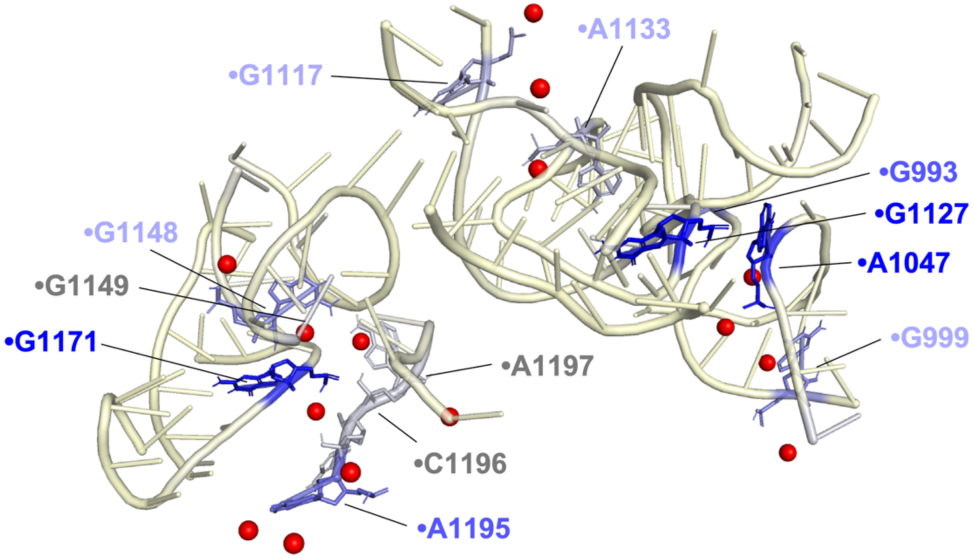

**Supplementary Figure S14. Distribution of modeled $Mg^{2+}$ ions near illustrated positions in the 40S subunit and 60S Clusters 1–3.**

Structural representations of selected nucleotide positions and nearby modeled $Mg^{2+}$ ions in the two descriptive 40S structural groups and the structural environments associated with HDBSCAN-defined 60S Clusters 1, 2, and 3.

Residues are colored according to their individual Fe-dependent CLR-scale enrichment, with darker blue indicating greater enrichment and lighter blue or gray indicating lower enrichment. Surrounding rRNA is shown in pale neutral colors, and red spheres represent $Mg^{2+}$ ions modeled in the *S. cerevisiae* 80S ribosome structure (PDB 4V88). These representations provide structural context for the quantitative $Mg^{2+}$ proximity analyses in Fig. 7 but do not establish direct $Fe^{2+}$ binding or competition at individual modeled $Mg^{2+}$ sites. Positions are labeled using mature-rRNA numbering. The identities and analytical characteristics of the selected positions are provided in Table S6 ("Illustrated positions").

**25S Cluster 4**

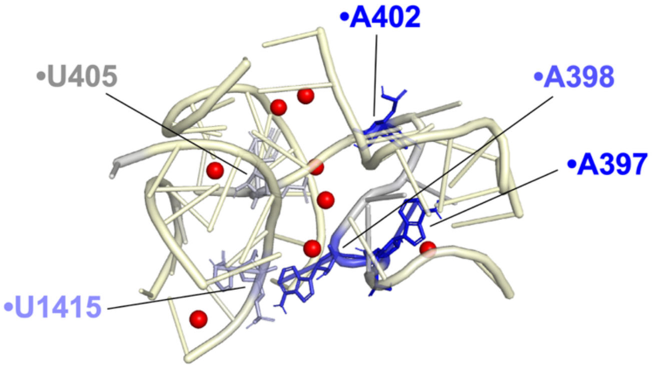


**25S Cluster 5**

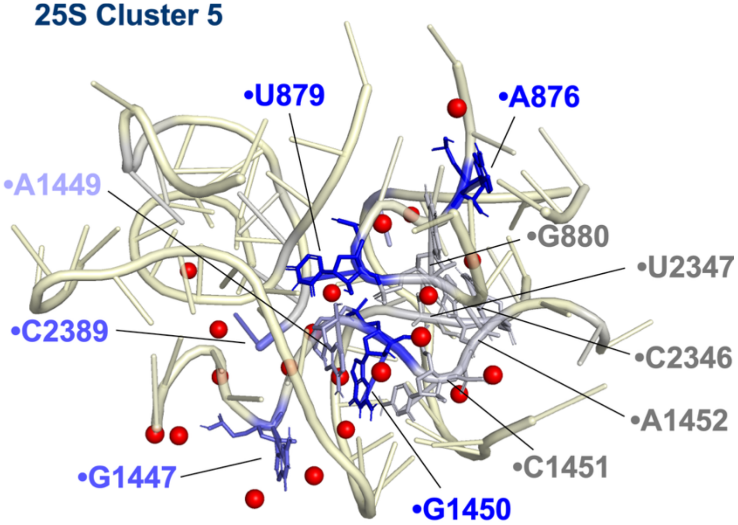


**25S Cluster 6**

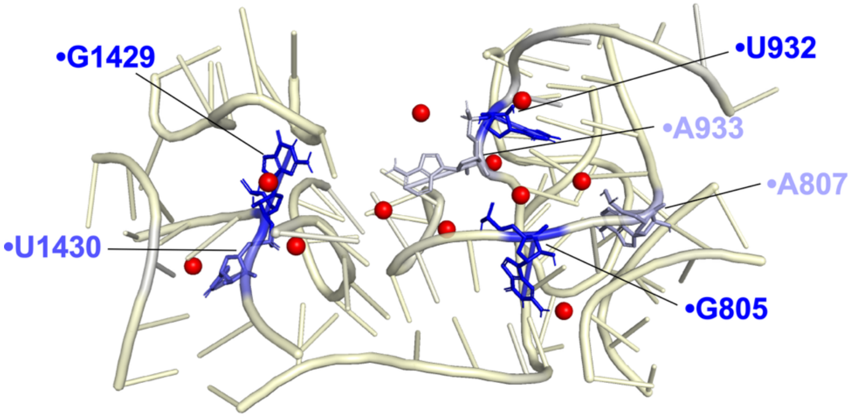


**25S Cluster 7**

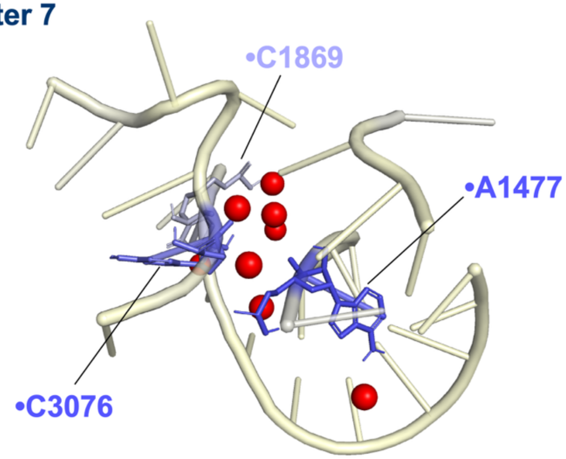

**Supplementary Figure S15. Distribution of modeled $Mg^{2+}$ ions near illustrated positions associated with 60S Clusters 4–7.** Structural representations of selected nucleotide positions and nearby modeled $Mg^{2+}$ ions in the H24-associated Cluster 4, the long-range tertiary-interaction-associated Cluster 5, the H46–H47-associated Cluster 6, and the cross-domain Cluster 7. Other drawing conventions and details are as in Fig. S14.
