## Supplementary Tables S1-S7 for "Structure-informed profiling of strand breaks in rRNA reveals the ribosome’s vulnerabilities to iron-mediated oxidative damage": Table_S2.docx

**Supplementary Table S2. Fe-responsive rRNA positions identified by single-position analysis**

| **Rank** | **rRNA** | **Position (mature rRNA)** | **CLR, untreated** | **CLR, Fe²⁺/ascorbate** | **ΔCLR** | **CLR-scale fold enrichment** |
| --- | --- | --- | --- | --- | --- | --- |
| **1** | **25S** | **25S-610** | **7.117** | **10.321** | **3.204** | **9.22** |
| 2 | 25S | 25S-2121 | 3.431 | 8.353 | 4.922 | 30.31 |
| 3 | 25S | 25S-587 | 3.401 | 7.775 | 4.374 | 20.74 |
| 4 | 25S | 25S-397 | 2.891 | 7.127 | 4.235 | 18.84 |
| 5 | 25S | 25S-932 | 2.275 | 7.025 | 4.750 | 26.90 |
| 6 | 25S | 25S-402 | 2.752 | 6.943 | 4.191 | 18.26 |
| 7 | 25S | 25S-611 | 3.438 | 6.850 | 3.413 | 10.65 |
| 8 | 25S | 25S-398 | 2.733 | 6.673 | 3.941 | 15.35 |
| 9 | 25S | 25S-891 | 1.507 | 6.605 | 5.098 | 34.25 |
| 10 | 25S | 25S-520 | 3.605 | 6.483 | 2.877 | 7.35 |
| 11 | 18S | 18S-1283 | 1.474 | 6.403 | 4.929 | 30.46 |
| 12 | 25S | 25S-1127 | 1.887 | 6.275 | 4.388 | 20.93 |
| 13 | 25S | 25S-1047 | 2.010 | 6.234 | 4.224 | 18.68 |
| 14 | 25S | 25S-609 | 3.085 | 6.195 | 3.109 | 8.63 |
| 15 | 25S | 25S-1477 | 2.330 | 6.153 | 3.823 | 14.15 |
| 16 | 18S | 18S-1339 | 1.822 | 5.998 | 4.177 | 18.08 |
| 17 | 25S | 25S-879 | 1.277 | 5.618 | 4.341 | 20.27 |
| 18 | 25S | 25S-993 | 2.041 | 5.497 | 3.457 | 10.98 |
| 19 | 25S | 25S-588 | 2.706 | 5.473 | 2.768 | 6.81 |
| 20 | 25S | 25S-1171 | 1.269 | 5.453 | 4.184 | 18.18 |
| 21 | 25S | 25S-953 | 1.945 | 5.442 | 3.496 | 11.29 |
| 22 | 25S | 25S-1447 | 1.805 | 5.433 | 3.628 | 12.36 |
| 23 | 25S | 25S-1539 | 2.310 | 5.278 | 2.968 | 7.82 |
| 24 | 25S | 25S-999 | 1.943 | 5.214 | 3.271 | 9.65 |
| 25 | 25S | 25S-948 | 1.466 | 5.130 | 3.664 | 12.68 |
| 26 | 25S | 25S-889 | 1.380 | 5.104 | 3.725 | 13.22 |
| 27 | 25S | 25S-608 | 2.552 | 5.084 | 2.532 | 5.78 |
| 28 | 25S | 25S-1587 | 1.686 | 5.062 | 3.376 | 10.38 |
| 29 | 25S | 25S-876 | -0.189 | 4.974 | 5.163 | 35.83 |
| 30 | 18S | 18S-454 | 1.904 | 4.965 | 3.062 | 8.35 |
| 31 | 25S | 25S-1602 | 1.919 | 4.902 | 2.983 | 7.91 |
| 32 | 25S | 25S-316 | 2.441 | 4.860 | 2.419 | 5.35 |
| 33 | 25S | 25S-1604 | 2.151 | 4.696 | 2.545 | 5.84 |
| 34 | 18S | 18S-969 | 1.718 | 4.688 | 2.970 | 7.84 |
| 35 | 25S | 25S-1364 | 0.033 | 4.684 | 4.652 | 25.13 |
| 36 | 25S | 25S-1148 | 1.316 | 4.647 | 3.332 | 10.07 |
| 37 | 18S | 18S-1080 | 1.649 | 4.641 | 2.991 | 7.95 |
| 38 | 25S | 25S-3076 | 0.989 | 4.595 | 3.606 | 12.17 |
| 39 | 18S | 18S-513 | 1.873 | 4.562 | 2.688 | 6.44 |
| 40 | 25S | 25S-2058 | 1.216 | 4.504 | 3.288 | 9.77 |
| 41 | 18S | 18S-358 | 1.938 | 4.455 | 2.517 | 5.73 |
| 42 | 18S | 18S-383 | 1.620 | 4.441 | 2.821 | 7.07 |
| 43 | 25S | 25S-1538 | 2.078 | 4.424 | 2.346 | 5.08 |
| 44 | 25S | 25S-893 | 1.240 | 4.421 | 3.181 | 9.07 |
| 45 | 18S | 18S-1406 | 1.911 | 4.415 | 2.504 | 5.67 |
| 46 | 18S | 18S-443 | 0.563 | 4.414 | 3.852 | 14.44 |
| 47 | 18S | 18S-1282 | 0.490 | 4.401 | 3.911 | 15.05 |
| 48 | 25S | 25S-405 | 1.932 | 4.388 | 2.456 | 5.49 |
| 49 | 18S | 18S-424 | 1.677 | 4.379 | 2.702 | 6.51 |
| 50 | 25S | 25S-1429 | 0.033 | 4.361 | 4.329 | 20.10 |
| 51 | 25S | 25S-2953 | 1.356 | 4.338 | 2.982 | 7.90 |
| 52 | 18S | 18S-1009 | 1.349 | 4.325 | 2.976 | 7.87 |
| 53 | 18S | 18S-320 | 1.764 | 4.312 | 2.548 | 5.85 |
| 54 | 25S | 25S-1449 | 1.245 | 4.269 | 3.024 | 8.13 |
| 55 | 25S | 25S-1486 | 1.180 | 4.184 | 3.004 | 8.02 |
| 56 | 25S | 25S-869 | -0.018 | 4.136 | 4.155 | 17.81 |
| 57 | 18S | 18S-1535 | 1.286 | 4.071 | 2.784 | 6.89 |
| 58 | 18S | 18S-544 | 1.328 | 3.994 | 2.666 | 6.35 |
| 59 | 18S | 18S-1569 | 1.542 | 3.980 | 2.437 | 5.42 |
| 60 | 25S | 25S-888 | 0.891 | 3.977 | 3.086 | 8.49 |
| 61 | 25S | 25S-1588 | 1.506 | 3.949 | 2.444 | 5.44 |
| 62 | 25S | 25S-933 | 1.327 | 3.922 | 2.595 | 6.04 |
| 63 | 25S | 25S-1195 | 0.388 | 3.915 | 3.527 | 11.53 |
| 64 | 18S | 18S-1472 | 1.470 | 3.901 | 2.430 | 5.39 |
| 65 | 18S | 18S-1767 | 0.062 | 3.890 | 3.828 | 14.20 |
| 66 | 25S | 25S-1430 | 0.186 | 3.878 | 3.693 | 12.93 |
| 67 | 18S | 18S-1768 | 0.280 | 3.858 | 3.578 | 11.94 |
| 68 | 18S | 18S-395 | 1.484 | 3.831 | 2.347 | 5.09 |
| 69 | 25S | 25S-495 | 0.740 | 3.772 | 3.032 | 8.18 |
| 70 | 25S | 25S-1044 | 1.295 | 3.694 | 2.399 | 5.27 |
| 71 | 18S | 18S-877 | 1.182 | 3.675 | 2.493 | 5.63 |
| 72 | 18S | 18S-968 | 1.203 | 3.586 | 2.383 | 5.22 |
| 73 | 25S | 25S-1149 | 1.191 | 3.535 | 2.344 | 5.08 |
| 74 | 25S | 25S-2134 | 0.695 | 3.515 | 2.821 | 7.07 |
| 75 | 25S | 25S-880 | 1.124 | 3.488 | 2.364 | 5.15 |
| 76 | 25S | 25S-2120 | 1.075 | 3.420 | 2.346 | 5.08 |
| 77 | 25S | 25S-1317 | -0.387 | 3.373 | 3.761 | 13.56 |
| 78 | 25S | 25S-1584 | 0.869 | 3.322 | 2.453 | 5.48 |
| 79 | 18S | 18S-1521 | 0.626 | 3.300 | 2.674 | 6.38 |
| 80 | 18S | 18S-165 | 0.528 | 3.242 | 2.715 | 6.56 |
| 81 | 25S | 25S-1117 | 0.317 | 3.188 | 2.871 | 7.31 |
| 82 | 25S | 25S-1246 | 0.156 | 3.186 | 3.029 | 8.17 |
| 83 | 18S | 18S-1536 | 0.793 | 3.168 | 2.375 | 5.19 |
| 84 | 25S | 25S-1496 | 0.640 | 3.139 | 2.499 | 5.65 |
| 85 | 18S | 18S-1559 | 0.324 | 3.116 | 2.791 | 6.92 |
| 86 | 18S | 18S-1488 | 0.327 | 3.055 | 2.729 | 6.63 |
| 87 | 25S | 25S-1835 | 0.207 | 3.050 | 2.843 | 7.18 |
| 88 | 25S | 25S-1905 | -0.554 | 2.891 | 3.445 | 10.89 |
| 89 | 18S | 18S-1621 | 0.431 | 2.872 | 2.441 | 5.43 |
| 90 | 25S | 25S-3086 | 0.044 | 2.755 | 2.711 | 6.55 |
| 91 | 18S | 18S-1622 | -0.278 | 2.727 | 3.005 | 8.03 |
| 92 | 18S | 18S-1760 | -0.152 | 2.719 | 2.871 | 7.32 |
| 93 | 25S | 25S-1933 | -0.654 | 2.692 | 3.347 | 10.17 |
| 94 | 25S | 25S-2132 | 0.129 | 2.685 | 2.556 | 5.88 |
| 95 | 18S | 18S-97 | 0.170 | 2.532 | 2.362 | 5.14 |
| 96 | 25S | 25S-2975 | 0.162 | 2.517 | 2.355 | 5.12 |
| 97 | 25S | 25S-2133 | -0.189 | 2.501 | 2.691 | 6.46 |
| 98 | 18S | 18S-1763 | -0.221 | 2.337 | 2.558 | 5.89 |
| 99 | 25S | 25S-1906 | -0.411 | 2.312 | 2.723 | 6.60 |
| 100 | 18S | 18S-1496 | -0.087 | 2.295 | 2.381 | 5.21 |
| 101 | 25S | 25S-1451 | -0.186 | 2.280 | 2.466 | 5.52 |
| 102 | 25S | 25S-1452 | -0.186 | 2.215 | 2.401 | 5.28 |
| 103 | 18S | 18S-1281 | -0.372 | 2.214 | 2.586 | 6.00 |
| 104 | 25S | 25S-1196 | -0.203 | 2.211 | 2.414 | 5.33 |
| 105 | 25S | 25S-1197 | -0.300 | 2.123 | 2.422 | 5.36 |
| 106 | 25S | 25S-1271 | -0.326 | 2.095 | 2.420 | 5.35 |
| 107 | 25S | 25S-1869 | -0.712 | 1.973 | 2.685 | 6.43 |
| 108 | 25S | 25S-2346 | -0.545 | 1.937 | 2.482 | 5.59 |
| 109 | 25S | 25S-871 | -0.650 | 1.816 | 2.466 | 5.53 |
| 110 | 25S | 25S-2129 | -0.707 | 1.729 | 2.436 | 5.41 |
| 111 | 18S | 18S-1699 | -1.006 | 1.694 | 2.700 | 6.50 |
| 112 | 25S | 25S-647 | -0.885 | 1.553 | 2.438 | 5.42 |
| 113 | 25S | 25S-898 | -0.901 | 1.537 | 2.439 | 5.42 |
| 114 | 25S | 25S-1337 | -1.080 | 1.454 | 2.534 | 5.79 |
| 115 | 25S | 25S-154 | -0.896 | 1.428 | 2.324 | 5.01 |
| 116 | 25S | 25S-1318 | -1.012 | 1.347 | 2.359 | 5.13 |
| 117 | 18S | 18S-1636 | -1.093 | 1.307 | 2.401 | 5.28 |

Notes. Fe-responsive positions were selected from 5,219 analyzed rRNA positions using the untreated and Fe²⁺/ascorbate-treated +PNK libraries from the Replicate 1 experiment. Selection required CLR values above the first quartile in both libraries (untreated Q1 = −1.152; treated Q1 = −1.413) and ΔCLR ≥ log₂(5) (approximately 2.322), where ΔCLR is treated minus untreated CLR. Positions are ranked by descending CLR abundance in the treated library, not by fold enrichment. CLR-scale fold enrichment is 2^ΔCLR^. Positions are given in mature-rRNA coordinates and identify nucleotide n immediately upstream of the cleavage bond n–(n+1). The highlighted row denotes the previously characterized ES7L terminus (25S-610).
