## Supplementary Tables S1-S7 for "Structure-informed profiling of strand breaks in rRNA reveals the ribosome’s vulnerabilities to iron-mediated oxidative damage": Table_S3.docx

**Supplementary Table S3. Fe-responsive sequence hotspots identified by five-nucleotide sequence-neighborhood analysis**

| n | Hotspot label  (max ΔCLR position) | Range | Span (nt) | Maximum window ΔCLR | Maximum window fold enrichment |
| --- | --- | --- | --- | --- | --- |
| 1 | 18S-1281 | 1280–1285 | 6 | 4.026 | 16.29 |
| 2 | 18S-1769 | 1766–1769 | 4 | 2.687 | 6.44 |
| 3 | 25S-398 | 395–404 | 10 | 3.401 | 10.56 |
| 4 | 25S-586 | 585–589 | 5 | 3.243 | 9.47 |
| 5 | 25S-610 | 608–613 | 6 | 3.048 | 8.27 |
| 6 | 25S-869 | 867–871 | 5 | 2.967 | 7.82 |
| 7 | 25S-877 | 874–881 | 8 | 3.762 | 13.57 |
| 8 | 25S-890 | 887–893 | 7 | 3.790 | 13.83 |
| 9 | 25S-930 | 930–934 | 5 | 3.681 | 12.82 |
| 10 | 25S-1045 | 1045–1049 | 5 | 2.656 | 6.30 |
| 11 | 25S-1125 | 1125–1129 | 5 | 3.053 | 8.30 |
| 12 | 25S-1172 | 1169–1173 | 5 | 2.659 | 6.32 |
| 13 | 25S-1197 | 1196–1197 | 2 | 2.570 | 5.94 |
| 14 | 25S-1319 | 1319 | 1 | 2.470 | 5.54 |
| 15 | 25S-1362 | 1362–1366 | 5 | 3.935 | 15.29 |
| 16 | 25S-1428 | 1427–1431 | 5 | 3.287 | 9.76 |
| 17 | 25S-1449 | 1445–1452 | 8 | 3.111 | 8.64 |
| 18 | 25S-1475 | 1475–1479 | 5 | 2.849 | 7.20 |
| 19 | 25S-2119 | 2119–2123 | 5 | 4.033 | 16.37 |
| 20 | 25S-2390 | 2390–2391 | 2 | 2.342 | 5.07 |

Notes. Sequence hotspots were identified independently of the 117 Fe-responsive positions (Table S2) using the untreated and Replicate 1 +PNK profiles. Zero counts were replaced by the relative end frequency (RFE) equivalent of one sequencing read in the corresponding library. RFE values were averaged in centered five-nucleotide windows advanced one nucleotide at a time within each analyzed rRNA interval, with windows truncated at interval boundaries. Window means were CLR-normalized across all 5,219 analyzed positions in each library. Consecutive window centers with treated-minus-untreated ΔCLR ≥ log₂(5) define a sequence hotspot. The span counts window centers, not individual cleavage sites. Maximum window ΔCLR and its corresponding fold enrichment (2^ΔCLR^) are reported for each hotspot. Hotspots follow rRNA sequence order, not enrichment rank. Positions are given in mature-rRNA coordinates.
